# P2G powers precise liquid biopsy in diverse RNA and DNA analytes at reduced sequencing depth

**DOI:** 10.64898/2026.11.30.770263

**Authors:** Yixuan Li, Louise Laurant, Julia Salzman, Michael Rabson

## Abstract

The computational approach underlying sequencing-based liquid biopsy analyses today includes many filtering steps and have high task-specific customization, with bespoke approaches tailored for specific disease detection. P2G is a single, direct statistical approach for analyzing very diverse liquid biopsy studies: across diseases and analytes. It matches data-set-specific algorithmic approaches while requiring a fraction of the read depth to attain comparable accuracy (6% to 23% of the reads). It operates without a reference genome, relying solely on statistical analysis of raw data, gathering strength across fragmentomics, long and short fragments, base modifications (if part of the library preparation), mappable and unmappable sequences. P2G is compatible with any analyte, including small or long RNA and native or converted DNA. P2G also generalizes across studies conducted in different laboratories and is highly efficient, requiring much less data and computation. P2G brings the “bitter lesson” of machine learning to precision diagnostics.

## Main text

Blood based diagnostics are increasingly used to detect multitudes of diseases, including detection of disease and response to treatment. A variety of library preparations- small and large RNA fragments, native circulating DNA, with and without conversion of modified bases are in use. Each has bespoke analytic approaches, including customized machine and deep learning steps that attempt to detect differences in fragment length, mutations or other sequence features. However, biological regulation is complex, and partially understood- for example, small RNA fragments are now known to be polyadenylated in some situations [1], meaning that approaches that use polyA selection of long RNA and exclude small RNA mapping, can miss informative signal.

P2G is a single analysis approach for all common sequencing based analytic readouts used in liquid biopsies. P2G produces sequence level classifiers for disease detection including colorectal adenoma, pre-eclampsia, and other clinical outcomes. As described below, P2G models trained on data from one lab predict disease in data collected from others. Features are interpretable, and we present the models used for a subset of predictions. P2G illustrates that the “bitter lesson” from Machine Learning applies to liquid biopsy.

P2G uses all information in an analyte, bypassing the use of a reference genome. This means that repetitive DNA or RNA (such as tRNA, rRNA, Alu elements, etc) can be detected and integrated into the classifier. Another advantage of P2G bypass of alignment means it can detect modifications such as methylation, as read out by enzymatic or bisulfite sequencing, more precisely. This is because traditional approaches mask the genome before alignment, which reduces its complexity and increases mapping ambiguity attenuating signals.

In the results below, we have run P2G using dramatically fewer reads (4%-23% in most cases) of the original study’s data. Even at this depth reduction, P2G achieves comparable and sometimes improved AUCs across dozens of studies of different biological analytes. No batch correction was performed. All P2G accuracy results are reported on data never seen during model training. All within-study results come from the same P2G model. Cross-study results (Table 2) use the model named in each row.

**Table 1.**
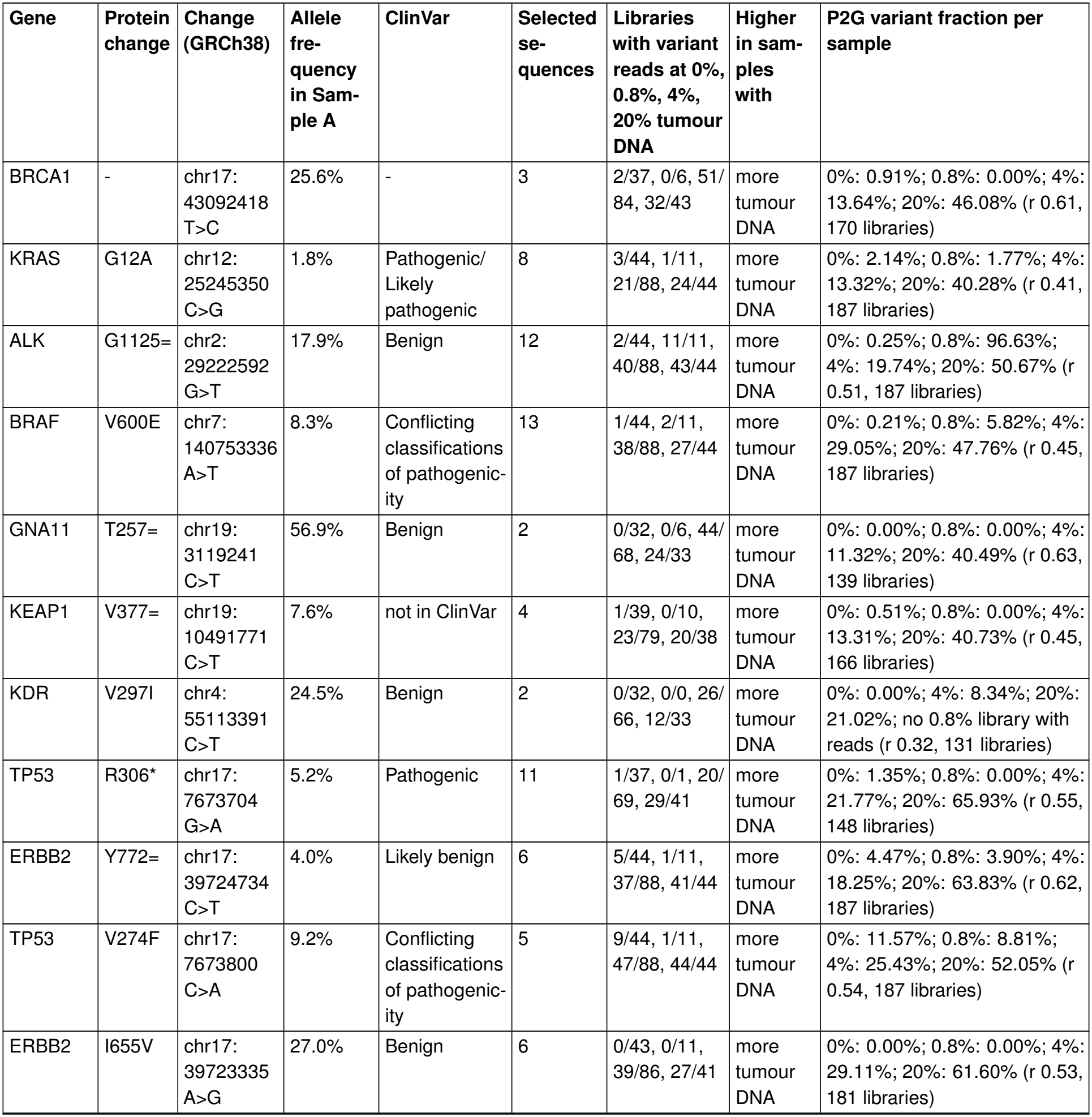
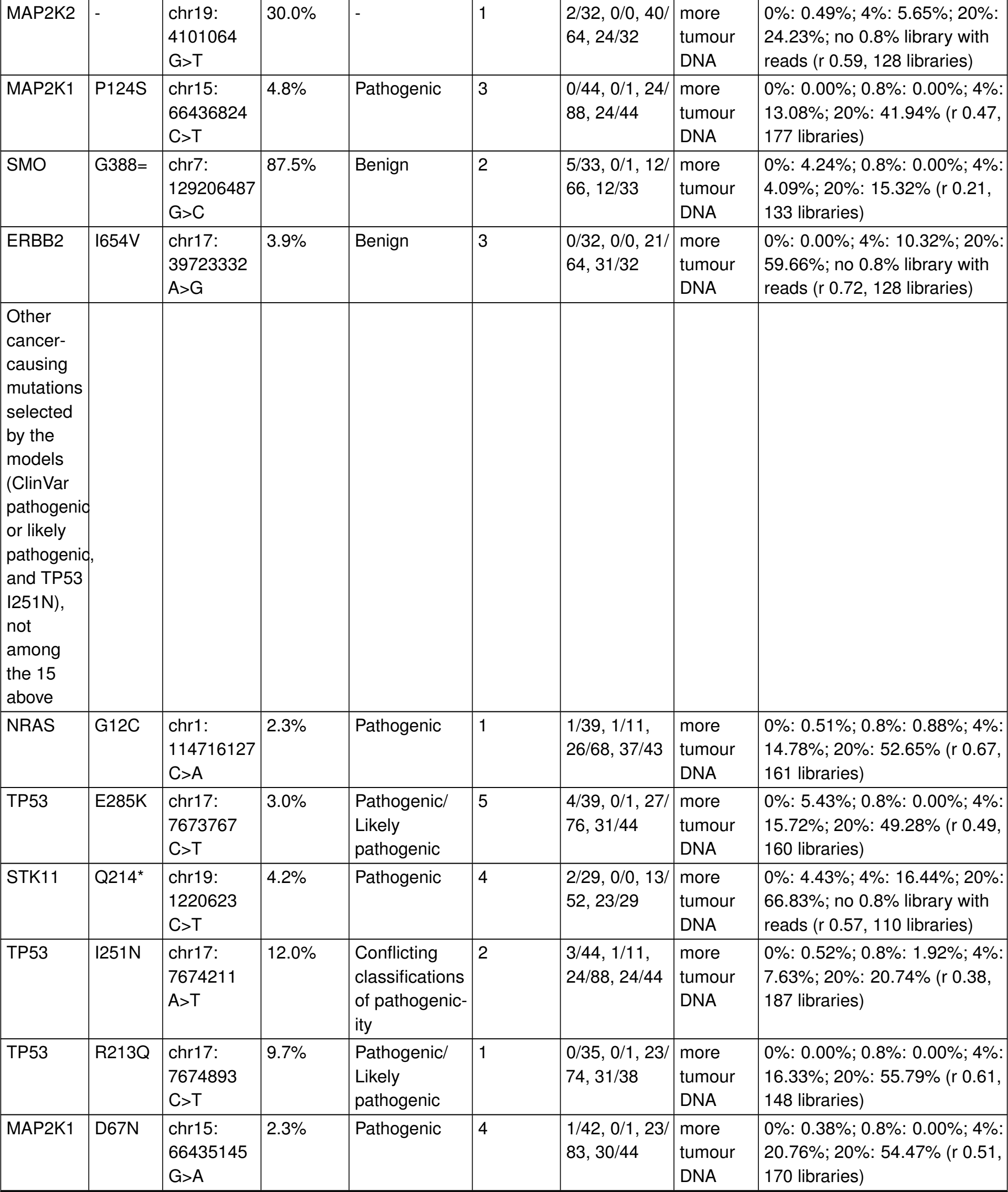
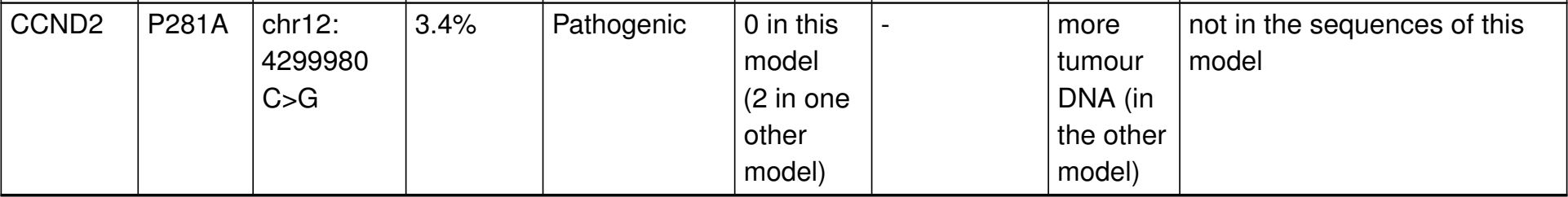
Spike-in variants selected by P2G in the SEQC2 tumour DNA spike-in study (SRP296025). Libraries with variant reads: libraries where at least one read in the variant’s selected sequences has the variant, out of the libraries with reads there. P2G variant fraction per sample: for each library, the share of reads in the variant’s selected sequences that have the variant, counted by P2G with no model; the column gives the mean share at each tumour DNA level (0%, 0.8%, 4%, 20%), the Spearman r with the tumour DNA percent and the number of libraries with reads. Across the 187 libraries the mean fraction of all 57 variants follows the tumour DNA percent (Spearman r 0.88). The last 7 rows are the other cancer-causing mutations (ClinVar pathogenic or likely pathogenic, and TP53 I251N) selected by any of the 6 P2G models of this series; all are known mutations of the SEQC2 reference tumour DNA [34]. CCND2 P281A is selected only by another of the 6 models, so its columns for this model are empty.

**Table 2.** Models trained in one study and applied unchanged to a study from another lab. Stage IV: the 11 stage IV patients against the same 32 controls. The two “same hospital” rows and the triage to Stanford row use reads with adapter pieces removed.

| **Sample** | **Trained on** | **Scored on (another lab)** | **Stage** | **AUC** | **Test samples** | **Same model on its own study** |
|---|---|---|---|---|---|---|
| cfDNA | SRP074577 (5hmC cfDNA, Song 2017 [13]): liver cancer vs hepatitis B or healthy | SRP690785 (serum cfDNA, Sun 2026 [14]): liver cancer vs healthy | per-patient stage not reported (11 early, 12 advanced in the study) | 1.000 (95% CI 0.93 to 1.00) | 56 (23 patients, 33 in the compari-son group) | 0.920 on 10 (5 patients, 5 in the comparison group) |
| cfDNA | SRP690785 (serum cfDNA, Sun 2026 [14]): liver cancer vs healthy | SRP074577 (5hmC cfDNA, Song 2017 [13]): liver cancer vs hepatitis B or healthy | per-patient stage group not re-ported (TNM only) | 0.830 | 46 (23 patients, 23 in the compari-son group) | 1.000 on 12 (5 patients, 7 in the comparison group) |
| Plasma RNA | Stanford (PR-JNA792450): preeclampsia vs con-trol | UCSD asymptomatic: severe preeclampsia vs control | not a cancer | 0.688 | 187 (51 patients, 136 in the com-parison group) | 0.806 on 77 (17 patients, 60 in the comparison group) |
| Plasma RNA | UCSD asymptomatic: preeclampsia vs con-trol | Stanford (PR-JNA792450): severe preeclampsia vs con-trol | not a cancer | 0.696 | 344 (57 patients, 287 in the com-parison group) | 0.412 on 42 (15 patients, 27 in the comparison group) |
| cfDNA | SRP080977: colorec-tal cancer vs healthy | SRP636578: stage I colorectal cancer vs control | stage I | 0.692 | 58 (26 patients, 32 in the compari-son group) | 0.711 on 29 (10 patients, 19 in the comparison group) |
| cfDNA | SRP080977: colorec-tal cancer vs healthy | SRP636578: stage IV colorectal cancer vs control | stage IV | 0.795 | 43 (11 patients, 32 in the compari-son group) | same model |
| cfDNA | SRP080977: colorec-tal cancer vs healthy | SRP636578: stage I or IV colorectal cancer vs control | stage I and IV | 0.723 | 69 (37 patients, 32 in the compari-son group) | same model |
| Plasma RNA, same hospital | UCSD asymptomatic: preeclampsia vs con-trol | UCSD triage: preeclampsia vs con-trol | not a cancer | 0.693 | 123 (71 patients, 52 in the compari-son group) | 0.551 on 42 (15 patients, 27 in the comparison group) |
| Plasma RNA, same hospital | UCSD triage: preeclampsia vs con-trol | UCSD asymptomatic: severe preeclampsia vs control | not a cancer | 0.597 | 187 (51 patients, 136 in the com-parison group) | 0.700 on 24 (14 patients, 10 in the comparison group) |
| Plasma RNA | UCSD triage: preeclampsia vs con-trol | Stanford (PR-JNA792450): severe preeclampsia vs con-trol | not a cancer | 0.735 | 344 (57 patients, 287 in the com-parison group) | 0.614 on 24 (14 patients, 10 in the comparison group) |

First, P2G recovers known fusions and SNVs in standard benchmark samples. We ran P2G on the Seraseq fusion RNA reference, SRP293279 [2]. With no model training, P2G detected all 16 spiked fusions, 9 of them at a 1% spike-in. No fusion reads were detected in any of a set of 277 further control samples tested (90 plasma RNA [3], 187 tumour DNA [4]). P2G is very sensitive: KIF5B-RET and SLC45A3-BRAF are found in all 3 replicate libraries at 5%, and in some libraries already at 1% (Figure S1A). The fusion search did not use a read cap. We then ran the SEQC2 tumour DNA dilution series (SRP296025) [4, 5]. P2G predicted the tumour DNA percent of 38 held-out libraries with R^2^ 0.93, from the first 5 million (subsampled) of a median 85 million reads per library (Figure S1B; 601 sequences, trained on 149 libraries). Libraries with 4% tumour DNA were predicted at a median of 4.2% (17 libraries), and libraries with 20% at a median of 16.6% (9 libraries). Every 4% and 20% library was predicted above every library with no tumour DNA. The 4 libraries with 0.8% were predicted at 0.5% or less, no higher than the libraries with no tumour DNA (0.0% to 1.6%). The model selected sequences including KRAS G12A, BRAF V600E and TP53 R306* (Table 1). All 57 spiked variants are highly correlated with tumour DNA percent (Spearman r 0.88 over 187 libraries; -0.33 to 0.78 for single variants, above 0 for 56 of 57).

Globally, P2G matches or exceeds published models using a small part of each sample’s reads (Figures 1 and 2). In 22 comparisons with the AUC published in conjunction with the raw data, P2G is higher than the paper’s AUC, or within 0.02, in 6 of 22 at 2 to 3 million reads per sample: breast cancer and gastric cancer from cfDNA methylation, glioblastoma from platelet RNA, gastric cancer vs benign disease from plasma cfDNA, breast cancer from cfDNA whole genome, and colorectal cancer from vesicle RNA (Table S1). For colon cancer from cfDNA methylation, P2G finds 89% of colon cancers at 95% specificity (17 of 19, Wilson 95% CI 69% to 97%); too few patients in each stage to compare (2-6 patients per stage). For colorectal cancer from vesicle small RNA (Yang 2022 [6]), P2G reported an AUC of 0.956 vs 0.658 for the paper’s miR-320c marker, on 58 test samples (40 patients, 18 in the comparison group; again, too few to stratify per stage).

**Figure 1.**
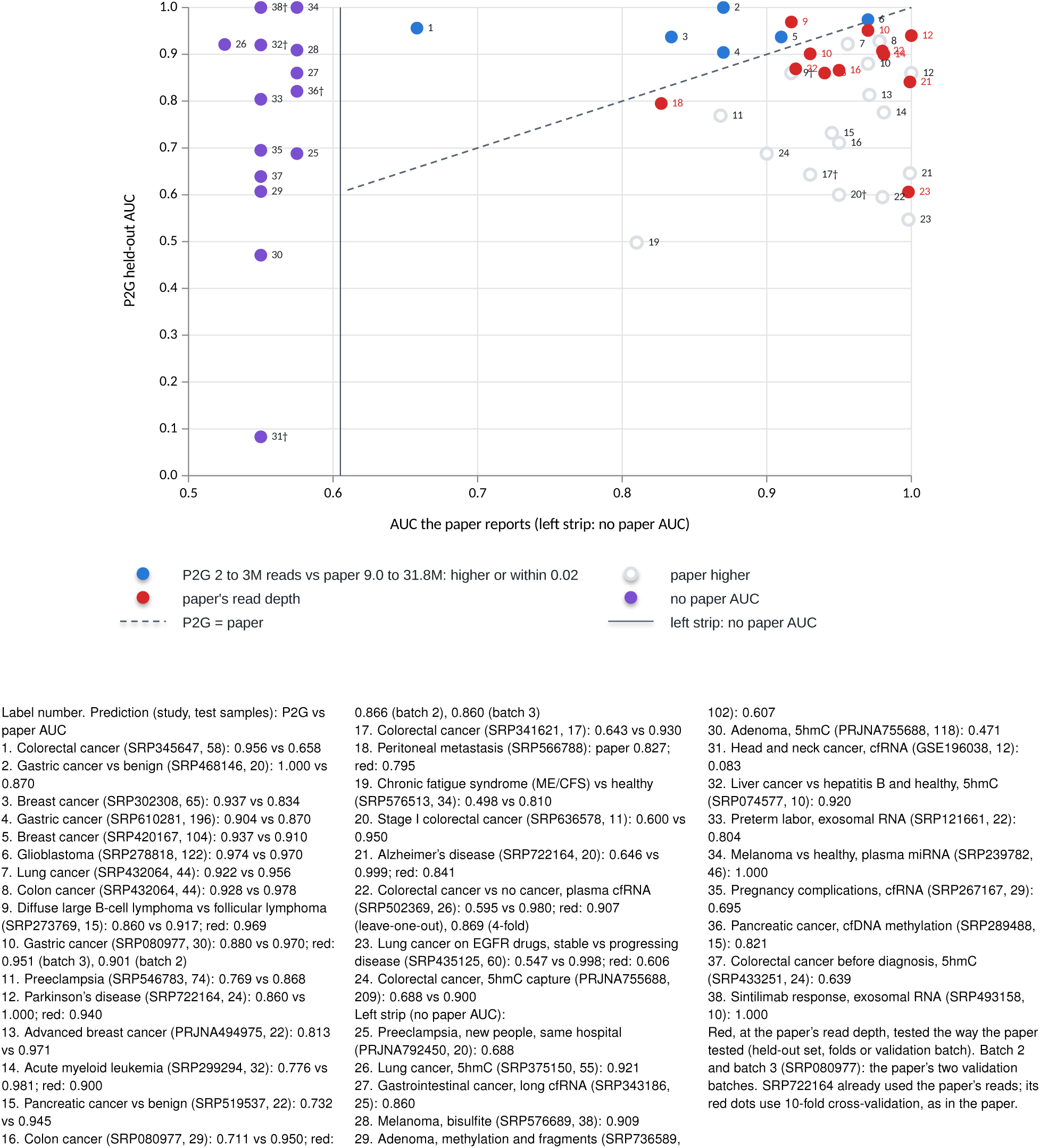
P2G held-out AUC against the paper’s AUC, one dot per phenotype prediction (24 with a paper AUC; label numbers 1 to 23 as in Figure 2A). Left strip: 14 phenotype predictions where the paper gives no AUC. Open circle: paper higher. Red: the same phenotype prediction run again at the paper’s read depth (97% to 116% of the paper’s reads), tested the way the paper tested (12 runs, 9 predictions). †: fewer than 20 test samples. Colorectal cancer from 5hmC cfDNA (PRJNA755688): paper AUC 0.90 from Walker 2022 [32].

**Figure 2A.**
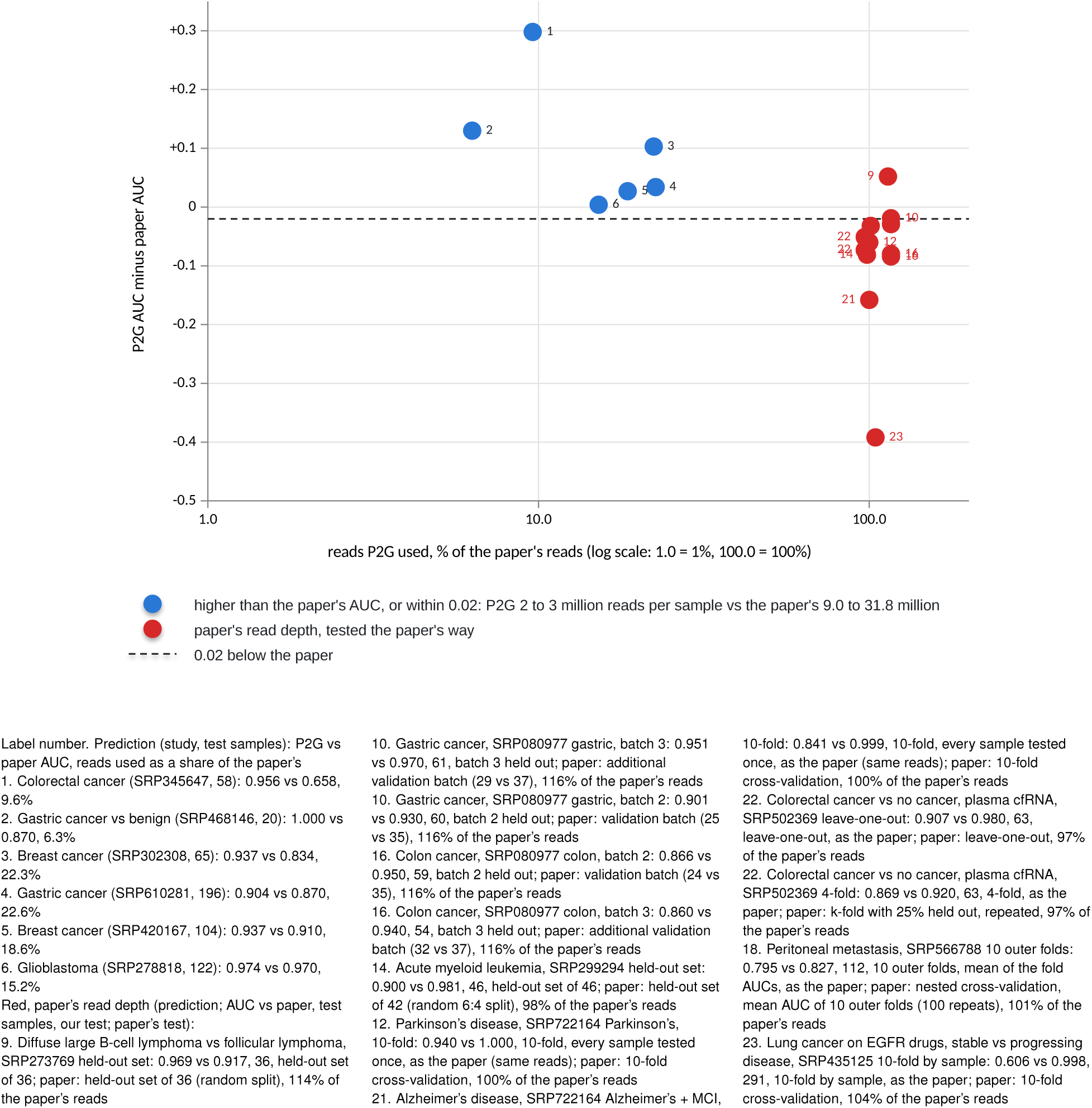
P2G is higher than the paper’s AUC, or within 0.02, in 6 phenotype predictions at 2 to 3 million reads per sample and in 2 of 9 at the paper’s read depth. x: reads P2G used, as a fraction of the paper’s reads. y: P2G AUC minus the paper’s AUC. †: fewer than 20 test samples. Red: the same phenotype prediction at the paper’s read depth, tested the way the paper tested, placed at its share of the paper’s reads. Predictions below the paper at 2 million reads are not shown. Every study in Figure 2 is listed with its paper in Table S1.

**Figure 2B.**
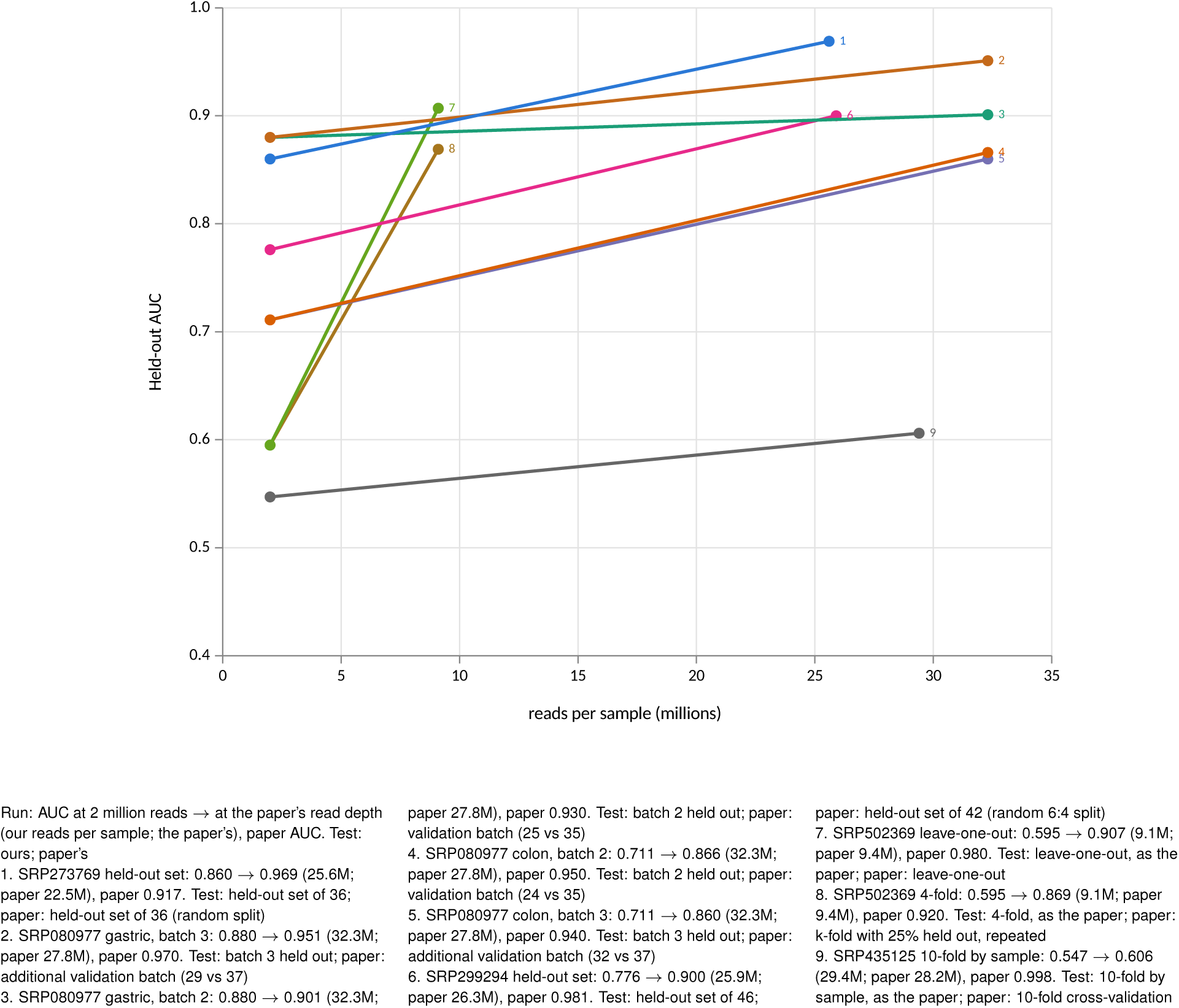
At the paper’s read depth, the AUC is higher than with capped reads in 9 of 9 runs (6 phenotype predictions). Held-out AUC against reads per sample: each line connects the AUC from 2 million reads per sample to the paper’s read depth, tested following the procedure used to measure the AUC in the comparator paper.

In the above 6 studies, P2G uses 2 to 3 million reads per sample, 6% to 23% of the reads the paper used (Table S1), and the share of reads used is not related to the AUC difference (Spearman +0.17 over the 22 comparisons). Prediction of colorectal and lung cancer (both cancers in one group) vs healthy, using RNA from plasma and from vesicles (SRP404515, Wang 2024 [7]): P2G AUC is 0.955 with plasma and vesicle samples in one model, on 23 test samples (16 from patients, 7 controls). The paper groups both cancers in one group, and reports one AUC for each analyte: 0.936 for plasma and 0.953 for vesicles. There are too few patients per disease stage to stratify the AUCs by this metric. Gastric cancer (cfDNA bisulfite, Long 2026 [8]): AUC 0.904 vs the published 0.870 on 196 test samples (82 patients, 114 in the comparison group). The AUC increases with disease stage. By cancer stage: stage I, AUC 0.873 (23 patients); stage II, AUC 0.886 (12 patients); stage III, AUC 0.939 (40 patients); unspecified stage, AUC 0.833 (7 patients). For the predictions where P2G scored below the paper on subsampled reads, we ran P2G again on all of each study’s reads. The AUC increased in all cases (Figure 2B); P2G’s AUC was higher than the paper’s AUC, or within 0.02, in 8 of 23 predictions (Figure 2A), including P2G AUC 0.969 for lymphoma type (SRP273769; paper 0.917) and 0.951 for gastric cancer detection (SRP080977; paper 0.970).

We next tested P2G prediction quality for data where the published study did not report an AUC. The AUC in 8 of 14 exceeds 0.80, for example melanoma from plasma microRNA (SRP239782, Schneegans 2020 [9]), AUC 1.000 (95% CI 0.90 to 1.00) on 46 test samples (32 samples from 10 patients, all stage IV; 14 samples from 4 healthy donors in the comparison group), and colorectal or stomach cancer from plasma long RNA (SRP343186, Tao 2023 [10]), AUC 0.860 on 25 test samples. P2G also reaches high AUCs for predictions its source papers did not test with an AUC: lung cancer from platelet RNA (SRP093349, Best 2017 [11]), AUC 0.986 on 134 test samples (87 samples from 86 patients, 47 healthy people in the comparison group; stage I to III, AUC 0.980 (14 samples); stage IV, AUC 0.987 (73 samples)); and brain metastasis from platelet RNA (SRP278818, Sol 2020 [12]), AUC 0.977 on 99 test samples (26 patients, 73 people without symptoms in the comparison group; unspecified stage).

To evaluate robustness, we tested if models trained in one study capture a real biological signal, we predicted the same disease phenotype from a cohort identified and sequenced from another lab, sometimes also with a different protocol (Table 2). In liver cancer, a model trained on SRP074577 (5hmC cfDNA, Song 2017 [13]) scored SRP690785 (cfDNA, Sun 2026 [14]) at AUC 1.000 (95% CI 0.93 to 1.00) on 56 test samples (23 patients, unspecified stage, 33 in the comparison group). The reverse direction also works: a model trained on SRP690785 scored SRP074577 at AUC 0.830 on 46 test samples (23 patients, 23 in the comparison group). The SRP074577 model uses 679 sequences, 637 of which are also found in SRP690785; its top 10 are listed in Table S2. In colorectal cancer, a model trained on SRP080977 (5hmC cfDNA, Li 2017 [15]) scored SRP636578 (5mC and 5hmC cfDNA, Puddu 2026 [16]) at AUC 0.723 for stage I or IV vs control (69 test samples: 37 patients, 32 in the comparison group), 0.692 for stage I (26 patients) and 0.795 for stage IV (11 patients). P2G trained and tested within SRP080977 scores 0.711 (colon cancer vs healthy, 29 test samples: 10 patients, 19 in the comparison group). P2G trained and tested within SRP636578 scores 0.738 (stage I or IV) and 0.600 (stage I). Across studies it finds 49% of patients at 90% specificity (18 of 37, 95% CI 33% to 64%), 11% at 95% (4 of 37, 4% to 25%) and 5% at 99% (2 of 37, 2% to 18%).

P2G further provides reproducible cross-study prediction of preeclampsia measured by RNA liquid biopsy. A model trained on samples from PRJNA792450 [17] scored the UCSD asymptomatic cohort [18] for severe preeclampsia at AUC 0.688 on 187 test samples (51 patients, 136 in the comparison group); the reverse direction of prediction, a model trained on severe pre-eclampsia on UCSD predicted on samples from PRJNA792450 with an AUC 0.696 on 344 test samples (57 patients, 287 in the comparison group). The two UCSD cohorts come from the same hospital.

The UCSD asymptomatic cohort [18] has a nested case/control design matched for gestational age, with samples from women without symptoms (“asymptomatic”) in the second or early third trimester; the UCSD “triage” cohort [19] sampled women at the same stage who were being checked for signs of preeclampsia. In both, cases are singleton pregnancies with preeclampsia diagnosed before delivery and controls are other singleton pregnancies. A model trained on the UCSD “asymptomatic” cohort scored “triage” samples at AUC 0.693 (123 test samples), and a model trained on “triage” scored “asymptomatic” severe preeclampsia at 0.597 (187 test samples).

P2G models are interpretable, use sequences that reference-based pipelines miss, and retain high accuracy when excluding sequences that perfectly align to the genome. Disease biology arises from P2G’s interpretable models. Examples of the same platelet activation markers were found in Preeclampsia include TSC22D1, PIP4K2A and HSPA8 (PRJNA792450 Stanford or SRP267167 Amsterdam, with SRP271730 UCLA; 2 labs, cfRNA) [20, 21]. Also in preeclampsia prediction (RNA), SLCO5A1 is chosen in 3 models; variants in other solute carrier genes have been linked to preeclampsia [22] though not in the context of liquid biopsy.

Other predictors match known biology: sequences in TERT were found in multiple studies in liver cancer (SRP123031 capture cfDNA [23], SRP319399 cfRNA [24]; 2 labs, DNA and RNA). Telomerase (TERT) is the most frequently altered gene in liver cancer (promoter mutations, HBV insertions). TERT promoter mutations occur in about 59% of hepatocellular carcinomas and in pre-cancerous cirrhotic nodules [25]; TERT is the most frequent site of HBV integration in liver cancer [26]. MIR663AHG was found in three colorectal cancer cfDNA studies from 3 labs. MIR663AHG is the host gene of miR-663a, and it slows colon cancer growth in cell and mouse models [27]. LRRK1 was chosen in three colorectal cancer studies and three studies of several cancers pooled; LRRK1 controls bone resorption [28] and B cell signalling [29], and inherited LRRK1 variants cause a bone disease, osteosclerotic metaphyseal dysplasia [30]. BEX3 binds the p75 neurotrophin receptor and is linked to cell death signalling [31]; it was chosen by 3 RNA models in 2 lung cancer studies. Uncharacterized LINCs and other genes with unknown functions are also detected. Table S4 lists all genes where sequences used for the model map in multiple studies.

P2G predictions extend much beyond detecting features associated with known biology. In models of RNA liquid biopsy, 71% of the model weight is on sequences that differ from the reference genome, and 92% of that is on sequences with no adapter piece (no piece of a common sequencing adapter). In DNA models this is 26% for native DNA, 57% for converted DNA (bisulfite or similar, where changed bases are expected) and 4% for 5hmC DNA (5hmC capture does not change bases), of that, 99%, 96% and 100% is on sequences with no adapter piece. 24,296 selected sequences have no BLAST hit: 21,009 (86%) from RNA libraries, whose bases are not converted; 3,100 (13%) from converted DNA (bisulfite or similar); 141 (under 1%) from unconverted DNA; and 46 from 5hmC DNA. We also tested the importance of using features with exact genome matches: removing every sequence that matches the human genome exactly leaves the mean AUC at 0.829 before and 0.817 after, over 86 phenotype predictions (50 studies; Figure 3). Further, repeats including simple repeats, Satellite repeats (GGAAT repeats, as in pericentromeric satellite II/III) and Alu repeats were all chosen by P2G as predictors (Table S3).

**Figure 3.**
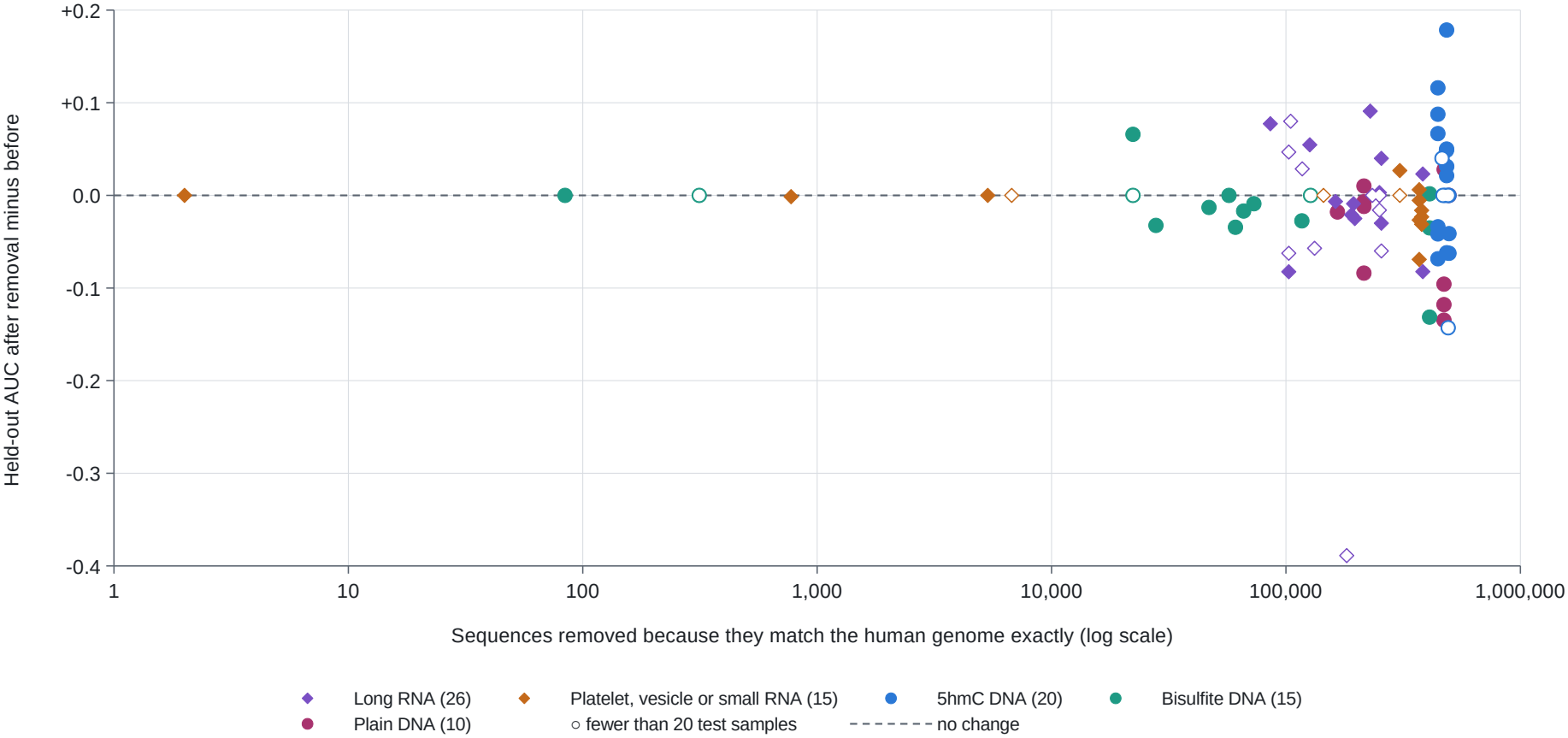
Removing sequences that match the human genome exactly changes the held-out AUC by 0.05 or less in 61 of 86 phenotype predictions (50 studies); mean AUC 0.829 before and 0.817 after, by sample type.

In summary, P2G is a single pre-optimized algorithm for liquid biopsy for highly diverse analytes. It uses a fraction of the read depth of existing assays and achieves comparable, interpretable, and in some cases improved predictions. Because there was no data-specific optimization, the comparison in this paper is conservative. At the paper’s read depth and identical testing procedure, P2G performance improves, as would be expected of a statistical estimator. This suggests that with optimization, P2G will enable more precise diagnostics from monitoring blood and other biofluids.

### Tables

Table 1. Spike-in variants selected by P2G in the SEQC2 tumour DNA spike-in study (SRP296025).

Table 2. Models trained in one study and applied unchanged to a study from another lab.

Supplementary Table S1. All 23 phenotype predictions (20 studies) where the source paper reports an AUC for the same phenotype prediction on the same sample type, with the P2G held-out AUC.

Supplementary Table S2. Top 10 sequences of two pregnancy models and four cancer models.

Supplementary Table S3. Repeat sequences chosen by P2G models in 2 or more studies of the same disease (36 sequences).

Supplementary Table S4. Genes where sequences used by P2G models map in 2 or more studies of the same disease (308 genes; mitochondrial genes left out).

### Figure legends

Figure 1. P2G held-out AUC against the paper’s AUC, one dot per phenotype prediction (24 with a paper AUC; label numbers 1 to 23 as in Figure 2A). Left strip: 14 phenotype predictions where the paper gives no AUC. Open circle: paper higher. Red: the same phenotype prediction run again at the paper’s read depth (97% to 116% of the paper’s reads), tested the way the paper tested (12 runs, 9 predictions). †: fewer than 20 test samples. Colorectal cancer from 5hmC cfDNA (PRJNA755688): paper AUC 0.90 from Walker 2022 [32].

Figure 2A. P2G is higher than the paper’s AUC, or within 0.02, in 6 phenotype predictions at 2 to 3 million reads per sample and in 2 of 9 at the paper’s read depth. x: reads P2G used, as a fraction of the paper’s reads. y: P2G AUC minus the paper’s AUC. †: fewer than 20 test samples. Red: the same phenotype prediction at the paper’s read depth, tested the way the paper tested, placed at its share of the paper’s reads. Predictions below the paper at 2 million reads are not shown. Every study in Figure 2 is listed with its paper in Table S1. Figure 2B. At the paper’s read depth, the AUC is higher than with capped reads in 9 of 9 runs (6 phenotype predictions). Held-out AUC against reads per sample: each line connects the AUC from 2 million reads per sample to the paper’s read depth, tested following the procedure used to measure the AUC in the comparator paper.

Figure 3. Removing sequences that match the human genome exactly changes the held-out AUC by 0.05 or less in 61 of 86 phenotype predictions (50 studies); mean AUC 0.829 before and 0.817 after, by sample type.

Figure S1A. P2G finds all 16 spiked fusions in the Seraseq Fusion RNA Mix v3 reference (SRP293279), 9 of them at a 1% spike-in, and none in 277 control samples.

Figure S1B. P2G predicts the tumour DNA fraction of 38 held-out SEQC2 libraries with R^2^ 0.93, using the first 5 million (subsampled) of a median 85 million reads per library.

Supplementary Table S2 gives the top 10 sequences of two pregnancy models and four cancer models (gastric, colorectal vesicle RNA, lung cfDNA methylation, and liver 5hmC cfDNA), with each sequence, its place on the genome and the patient group where it is more prevalent.

### Datasets

Public sequencing datasets were obtained from the Sequence Read Archive (SRA) and the Gene Expression Omnibus (GEO); accessions are given in the text and in Supplementary Table S1. Phenotype labels were taken from the sample metadata deposited with each study.

### Read processing

For each sample, the first n reads of the sequencing file were used, with n between 0.5 and 25 million depending on the study (Supplementary Table S1); all reads were used for the two UCSD cohorts. The fusion search (Seraseq reference and its control samples) also used every read. All studies were processed with the same pipeline and the same model settings. No parameters were tuned for individual studies, and the input type (RNA or DNA, native or chemically converted) was not specified. Before model building, sequences that contained the start of the Illumina adapter or matched a reference set of known artifact sequences were removed, and were excluded from the count tables used for training and testing.

### Model building

Sequences taken directly from the reads were used as features. For each dataset, several selection steps were applied to the training samples, each selecting the sequences most strongly associated with the phenotype, either a class (for example, disease or healthy) or a continuous value (for example, tumour DNA fraction). Sequences selected by any step were pooled, and a single final model was fitted on the training samples to retain the most predictive sequences and assign each a weight. All within-study results were obtained with this model.

### Model evaluation

Samples were randomly split into training (80%) and test (20%) sets, stratified by class. Where a study recorded which samples came from the same individual, the split was performed by individual, so that no individual contributed samples to both sets. For PRJNA792450, the batch design of the original study was used to define the test set. Each final model was applied once to its test set. For cross-study evaluation, a model trained in one study was applied, with the coefficients and intercept from that study, to every sample of a second study of a similar disease and sample type; selected sequences absent from a sample were assigned a count of zero. The number of model sequences found in the second study is reported. Training and test studies came from different laboratories, except the two UCSD preeclampsia cohorts, which came from the same hospital.

### Sequence annotation

Selected sequences were aligned to GRCh38 and assigned to genes using GENCODE v46. Sequences that did not align were searched with BLAST against GRCh38, GENCODE transcripts and NCBI core_nt, and sequences differing from the reference were compared with dbSNP, ClinVar and COSMIC. A sequence was considered to differ from the reference if at least one base did not match GRCh38 at its aligned position or if it did not align. The weight of each sequence was defined as the absolute value of its coefficient divided by the sum of the absolute values of all coefficients in the model, so that the weights of a model sum to 100%.

### Fusion detection

The P2G output of each library was searched for 41 known gene fusions using all sequences spanning each fusion junction; a fusion was considered detected in a library when at least one such sequence was present.

### Statistics and reproducibility

Performance was measured as the area under the receiver operating characteristic curve (AUC) on held-out test samples. For AUCs of 1.000, 95% confidence intervals were computed as described by Newcombe [33]. Sensitivity at fixed specificity was computed on the test set, with the score cutoff set on the test samples, and reported with Wilson 95% confidence intervals. Sample sizes were not predetermined; they were set by the public datasets. Analyses used P2G, minimap2 (v2.28), Bowtie 2 (v2.5.4), BLAST+ (v2.16.0 for local searches; NCBI BLAST v2.17.0+ for core_nt, searched in November 2026), GENCODE v46, dbSNP build 157, ClinVar (releases of October and November 2026) and COSMIC v104.

## Data availability

All sequencing data analysed in this study are publicly available from SRA and GEO under the accessions given in the text and in Supplementary Table S1.

## Code availability

The preeclampsia prediction model will be made available for use through an AWS-hosted interface. Additional trained models are available from the authors upon reasonable request. The underlying model-training software is not publicly released.

## References

[1] Toompuu, M. et al. (2018). Polyadenylation and degradation of structurally abnormal mitochondrial tRNAs in human cells. Nucleic Acids Research, 46(10), 5209–5226. [DOI]:10.1093/nar/gky159

[2] Seraseq Fusion RNA reference material, dilution series. NCBI Sequence Read Archive, accession SRP293279.

[3] Roskams-Hieter, B. et al. (2022). Plasma cell-free RNA profiling distinguishes cancers from pre-malignant conditions in solid and hematologic malignancies. npj Precision Oncology, 6, 28. [DOI]:10.1038/s41698-022-00270-y

[4] Deveson, I. W. et al. (2021). Evaluating the analytical validity of circulating tumor DNA sequencing assays for precision oncology. Nature Biotechnology, 39(9), 1115–1128. [DOI]:10.1038/s41587-021-00857-z

[5] Gong, B. et al. (2022). Ultra-deep sequencing data from a liquid biopsy proficiency study demonstrating analytic validity. Scientific Data, 9, 170. [DOI]:10.1038/s41597-022-01276-8

[6] Yang, C. K. et al. (2022). EV-miRome-wide profiling uncovers miR-320c for detecting metastatic colorectal cancer and monitoring the therapeutic response. Cellular Oncology. [DOI]:10.1007/s13402-022-00688-3

[7] Wang, H. et al. (2024). Depletion-assisted multiplexed cell-free RNA sequencing reveals distinct human and microbial signatures in plasma versus extracellular vesicles. Clinical and Translational Medicine, 14(7), e1760. [DOI]:10.1002/ctm2.1760. PMID 39031987.

[8] Long, V. D. et al. (2026). Multimodal analysis of cell-free DNA to improve early detection of gastric cancer. BMC Cancer. [DOI]:10.1186/s12885-026-15720-0

[9] Schneegans, S. et al. (2020). Pre-analytical factors affecting the establishment of a single tube assay for multiparameter liquid biopsy detection in melanoma patients. Molecular Oncology, 14(5), 1001–1015. [DOI]:10.1002/1878-0261.12669

[10] Tao, Y. et al. (2023). Cell-free multi-omics analysis reveals potential biomarkers in gastrointestinal cancer patients’ blood. Cell Reports Medicine, 4(11), 101281. [DOI]:10.1016/j.xcrm.2023.101281. PMID 37992683.

[11] Best, M. G. et al. (2017). Swarm Intelligence-Enhanced Detection of Non-Small-Cell Lung Cancer Using Tumor-Educated Platelets. Cancer Cell, 32(2), 238–252.e9. [DOI]:10.1016/j.ccell.2017.07.004. PMID 28810146.

[12] Sol, N. et al. (2020). Tumor-Educated Platelet RNA for the Detection and (Pseudo)progression Monitoring of Glioblastoma. Cell Reports Medicine, 1(7), 100101. [DOI]:10.1016/j.xcrm.2020.100101. PMID 33103128.

[13] Song, C. et al. (2017). 5-Hydroxymethylcytosine signatures in cell-free DNA provide information about tumor types and stages. Cell Research, 27(10), 1231–1242. [DOI]:10.1038/cr.2017.106

[14] Sun, J. et al. (2026). Identification of a G-quadruplex-forming cell-free DNA fragment as a biomarker for the precise diagnosis of hepatocellular carcinoma. Chemical Science, 17(41), 20065–20077. [DOI]:10.1039/d6sc04173f

[15] Li, W. et al. (2017). 5-Hydroxymethylcytosine signatures in circulating cell-free DNA as diagnostic biomarkers for human cancers. Cell Research, 27, 1243–1257. [DOI]:10.1038/cr.2017.121

[16] Puddu, F. et al. (2026). 5-methylcytosine and 5-hydroxymethylcytosine are synergistic biomarkers for early detection of colorectal cancer. Communications Medicine, 6, 15. [DOI]:10.1038/s43856-025-01278-8

[17] Moufarrej, M. N. et al. (2022). Early prediction of preeclampsia in pregnancy with cell-free RNA. Nature, 602, 689–694. [DOI]:10.1038/s41586-022-04410-z

[18] Srinivasan, S. et al. (2020). Discovery and Verification of Extracellular miRNA Biomarkers for Non-invasive Prediction of Pre-eclampsia in Asymptomatic Women. Cell Reports Medicine, 1, 100013. [DOI]:10.1016/j.xcrm.2020.100013

[19] Morey, R. et al. (2023). Discovery and verification of extracellular microRNA biomarkers for diagnostic and prognostic assessment of preeclampsia at triage. Science Advances, 9, eadg7545. PMID 38117879.

[20] Jakobsen, C. et al. (2019). Platelet function in preeclampsia: a systematic review and metaanalysis. Platelets, 30(5), 549–562. [DOI]:10.1080/09537104.2019.1595561.

[21] Rolnik, D. L. et al. (2017). Aspirin versus Placebo in Pregnancies at High Risk for Preterm Preeclampsia. New England Journal of Medicine, 377(7), 613–622. [DOI]:10.1056/NEJMoa1704559. PMID 28657417.

[22] Morrison, A. C. et al. (2010). Genetic variation in solute carrier genes is associated with preeclampsia. American Journal of Obstetrics and Gynecology, 203(5), 491.e1-491.e13. [DOI]:10.1016/j.ajog.2010.06.004. PMID 20691413.

[23] Shanghai Jiao Tong University (2017). Plasma DNA of liver cancer. NCBI Sequence Read Archive, accession SRP123031 (BioProject PRJNA416395).

[24] Chen, S. et al. (2022). Cancer type classification using plasma cell-free RNAs derived from human and microbes. eLife, 11, e75181. [DOI]:10.7554/eLife.75181. PMID 35816095.

[25] Nault, J. C. et al. (2013). High frequency of telomerase reverse-transcriptase promoter somatic mutations in hepatocellular carcinoma and preneoplastic lesions. Nature Communications, 4, 2218. [DOI]:10.1038/ncomms3218. PMID 23887712.

[26] Sung, W. K. et al. (2012). Genome-wide survey of recurrent HBV integration in hepatocellular carcinoma. Nature Genetics, 44(7), 765–769. [DOI]:10.1038/ng.2295. PMID 22634754.

[27] Yuan, H. et al. (2023). LncRNA miR663AHG represses the development of colon cancer in a miR663a-dependent manner. Cell Death Discovery, 9(1), 220. [DOI]:10.1038/s41420-023-01510-1. PMID 37400477.

[28] Xing, W. et al. (2013). Targeted disruption of leucine-rich repeat kinase 1 but not leucine-rich repeat kinase 2 in mice causes severe osteopetrosis. Journal of Bone and Mineral Research, 28(9), 1962–1974. [DOI]:10.1002/jbmr.1935. PMID 23526378.

[29] Morimoto, K. et al. (2016). LRRK1 is critical in the regulation of B-cell responses and CARMA1-dependent NF-κB activation. Scientific Reports, 6, 25738. [DOI]:10.1038/srep25738. PMID 27166870.

[30] Iida, A. et al. (2016). Identification of biallelic LRRK1 mutations in osteosclerotic metaphyseal dysplasia and evidence for locus heterogeneity. Journal of Medical Genetics, 53(8), 568–574. [DOI]:10.1136/jmedgenet-2016-103756. PMID 27055475.

[31] Mukai, J. et al. (2000). NADE, a p75NTR-associated cell death executor, is involved in signal transduction mediated by the common neurotrophin receptor p75NTR. Journal of Biological Chemistry, 275(23), 17566–17570. [DOI]:10.1074/jbc.C000140200. PMID 10764727.

[32] Walker, N. J. et al. (2022). Hydroxymethylation profile of cell-free DNA is a biomarker for early colorectal cancer. Scientific Reports, 12, 16566. [DOI]:10.1038/s41598-022-20975-1. PMID 36195648.

[33] Newcombe, R. G. (2006). Confidence intervals for an effect size measure based on the Mann-Whitney statistic. Part 2: asymptotic methods and evaluation. Statistics in Medicine, 25(4), 559–573. [DOI]:10.1002/sim.2324. PMID 16217835.

[34] Jones, W. et al. (2021). A verified genomic reference sample for assessing performance of cancer panels detecting small variants of low allele frequency. Genome Biology, 22, 111. [DOI]:10.1186/s13059-021-02316-z

[35] Fu, Y. et al. (2024). Genome-wide 5-hydroxymethylcytosines in circulating cell-free DNA as noninvasive diagnostic markers for gastric cancer. Gastric Cancer, 27(4), 735–746. [DOI]:10.1007/s10120-024-01493-7. PMID 38584223.

[36] Yang, X. et al. (2021). Association between the nucleosome footprint of plasma DNA and neoadjuvant chemotherapy response for breast cancer. npj Breast Cancer, 7(1), 35. [DOI]:10.1038/s41523-021-00237-5. PMID 33772032.

[37] Chiu, B. C. H. et al. (2021). Alterations of 5-hydroxymethylation in circulating cell-free DNA reflect molecular distinctions of subtypes of non-Hodgkin lymphoma. npj Genomic Medicine, 6(1), 11. [DOI]:10.1038/s41525-021-00179-8. PMID 33574286.

[38] Kwon, H. J. et al. (2023). Advances in methylation analysis of liquid biopsy in early cancer detection of colorectal and lung cancer. Scientific Reports, 13(1), 13502. [DOI]:10.1038/s41598-023-40611-w. PMID 37598236.

[39] Pham, T. M. Q. et al. (2023). Multimodal analysis of genome-wide methylation, copy number aberrations, and end motif signatures enhances detection of early-stage breast cancer. Frontiers in Oncology, 13, 1127086. [DOI]:10.3389/fonc.2023.1127086. PMID 37223690.

[40] Gao, Y. et al. (2022). Whole-genome bisulfite sequencing analysis of circulating tumour DNA for the detection and molecular classification of cancer. Clinical and Translational Medicine, 12(8), e1014. [DOI]:10.1002/ctm2.1014. PMID 35998020.

[41] Baetens, M. et al. (2024). Advancing diagnosis and early risk assessment of preeclampsia through noninvasive cell-free DNA methylation profiling. Clinical Epigenetics, 16(1), 182. [DOI]:10.1186/s13148-024-01798-5. PMID 39695764.

[42] Cui, X. L. et al. (2024). LABS: linear amplification-based bisulfite sequencing for ultrasensitive cancer detection from cell-free DNA. Genome Biology, 25(1), 157. [DOI]:10.1186/s13059-024-03262-2. PMID 38877540.

[43] Pollard, C. et al. (2026). Circulating neuron-derived cfDNA for blood-based detection of Alzheimer’s and other neurodegenerative conditions. Frontiers in Neurology, 17, 1822479. [DOI]:10.3389/fneur.2026.1822479. PMID 42626456.

[44] Moore, T. W. et al. (2025). Cell free RNA detection of pancreatic cancer in pre diagnostic high risk and symptomatic patients. Nature Communications, 16(1), 7345. [DOI]:10.1038/s41467-025-62685-y. PMID 40783559.

[45] Shao, J. et al. (2022). Cell-free DNA 5-hydroxymethylcytosine is an emerging marker of acute myeloid leukemia. Scientific Reports, 12(1), 12410. [DOI]:10.1038/s41598-022-16685-3. PMID 35859008.

[46] Gardella, A. E. et al. (2025). Circulating cell-free RNA signatures for the characterization and diagnosis of myalgic encephalomyelitis/chronic fatigue syndrome. Proceedings of the National Academy of Sciences, 122(33), e2507345122. [DOI]:10.1073/pnas.2507345122. PMID 40789036.

[47] Ju, C. W. et al. (2026). Modifications of microbiome-derived cell-free RNA in plasma discriminates colorectal cancer samples. Nature Biotechnology, 44(5), 752–758. [DOI]:10.1038/s41587-025-02731-8. PMID 40629040.

[48] Peng, Y. et al. (2025). Epigenomic exploration of disease status of EGFR-mutated non-small cell lung cancer using plasma cell-free DNA hydroxymethylomes. Cancer Communications, 45(1), 51–55. [DOI]:10.1002/cac2.12606. PMID 39527101.

[49] Malina, Y. F. M. et al. (2025). Discovery of circulating cell-free DNA 5hmC biomarkers for peritoneal metastasis in colorectal and appendiceal cancer. bioRxiv (preprint). [DOI]:10.1101/2025.09.18.676945.

