## supplemental figures and tables. for "P2G powers precise liquid biopsy in diverse RNA and DNA analytes at reduced sequencing depth"


#### Supplementary Figures

Seraseq Fusion RNA Mix v3 (SRP293279): replicates with a fusion read, of 3, at each spike-in level

| fusion | 0% | 1% | 5% | 10% | 50% | 100% | plasma RNA controls | tumour DNA controls |
|---|---|---|---|---|---|---|---|---|
| CD74-ROS1 | | | 2/3 | 1/3 | 3/3 | 3/3 | 0 of 90 | 0 of 187 |
| EGFR-SEPT14 | | | 1/3 | 2/3 | 3/3 | 3/3 | 0 of 90 | 0 of 187 |
| EGFRvIII | | | 1/3 | 1/3 | 3/3 | 3/3 | 0 of 90 | 0 of 187 |
| EML4-ALK | | 1/3 | 2/3 | 3/3 | 3/3 | 3/3 | 0 of 90 | 0 of 187 |
| ETV6-NTRK3 | | 1/3 | 1/3 | 3/3 | 3/3 | 3/3 | 0 of 90 | 0 of 187 |
| FGFR3-BAIAP2L1 | | 1/3 | 1/3 | 2/3 | 3/3 | 3/3 | 0 of 90 | 0 of 187 |
| FGFR3-TACC3 | | 1/3 | 2/3 | | 3/3 | 3/3 | 0 of 90 | 0 of 187 |
| KIF5B-RET | | 2/3 | 3/3 | 2/3 | 3/3 | 3/3 | 0 of 90 | 0 of 187 |
| LMNA-NTRK1 | | | 1/3 | 1/3 | 3/3 | 3/3 | 0 of 90 | 0 of 187 |
| METex14skip | | | 1/3 | 2/3 | 3/3 | 3/3 | 0 of 90 | 0 of 187 |
| NCOA4-RET | | 1/3 | 1/3 | 3/3 | 3/3 | 3/3 | 0 of 90 | 0 of 187 |
| PAX8-PPARG | | | 2/3 | 3/3 | 3/3 | 3/3 | 0 of 90 | 0 of 187 |
| SLC34A2-ROS1 | | | 1/3 | | 3/3 | 3/3 | 0 of 90 | 0 of 187 |
| SLC45A3-BRAF | | 1/3 | 3/3 | 3/3 | 3/3 | 3/3 | 0 of 90 | 0 of 187 |
| TMPRSS2-ERG | | 1/3 | | 1/3 | 3/3 | 3/3 | 0 of 90 | 0 of 187 |
| TPM3-NTRK1 | | 1/3 | 2/3 | 2/3 | 3/3 | 3/3 | 0 of 90 | 0 of 187 |

Cell shade: replicates with a fusion read, of 3 (lightest 0, darkest 3). Empty cell: no replicate with a fusion read.

**Figure S1A.** P2G finds all 16 spiked fusions in the Seraseq Fusion RNA Mix v3 reference (SRP293279), 9 of them at a 1% spike-in, and none in 277 control samples.

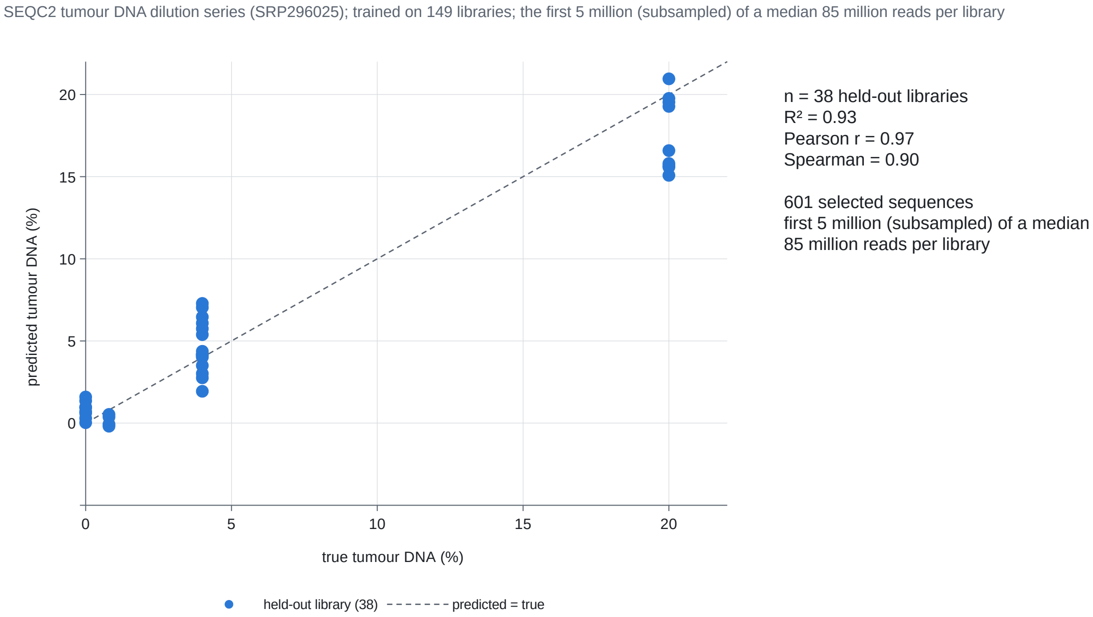


**Figure S1B.** P2G predicts the tumour DNA fraction of 38 held-out SEQC2 libraries with $R^2$ 0.93, using the first 5 million (subsampled) of a median 85 million reads per library.

### Supplementary Tables

**Supplementary Table S1.** Every phenotype prediction in which the source paper reports an AUC for the same phenotype prediction on the same sample type (23 phenotype predictions, 20 studies). P2G: held-out samples, reads capped at 2 million per sample (SRP722164 and SRP566788: the paper's reads); results at the paper's read depth are in Figures 1 and 2. Paper values and test type from the paper full text. Higher or within 0.02: P2G above the paper's AUC, or within 0.02 of it. Tumour stage: AUC by stage on the same test samples, each stage against the same comparison group; "Not a cancer" where no stage applies. P2G AUC: held-out AUC of the P2G model.

| Study | Phenotype prediction | Sample type | P2G AUC | Test samples | Reads P2G used, percent of the paper's | Paper AUC (test) | Paper | Higher or within 0.02 | Tumour stage |
|---|---|---|---|---|---|---|---|---|---|
| SRP345647 | Colorectal cancer | plasma cfRNA + EV | 0.956 | 58 (40 patients, 18 in the comparison group) | 9.6% | 0.658 (independent validation cohort) | Yang CK 2022 [6] | yes | Stage I: AUC 1.000, from 2 stage I patients in the test (too few to be sure; 95% CI 0.60 to 1.00); Stage II: AUC 0.976, from 7 stage II patients in the test; Stage III: AUC 0.936, from 13 stage III patients in the test; Stage IV: AUC 0.957, from 18 stage IV patients in the test |
| SRP468146 | Gastric cancer vs benign | plasma cfDNA | 1.000 (95% CI 0.82 to 1.00) | 20 (10 patients, 10 in the comparison group) | 6.3% | 0.870 (internal validation split) | Fu Y 2024 [35] | yes | Stage I: AUC 1.000, from 2 stage I patients in the test (too few to be sure; 95% CI 0.59 to 1.00); Stage II: AUC 1.000, from 2 stage II patients in the test (too few to be sure; 95% CI 0.59 to 1.00); Stage III: AUC 1.000, from 6 stage III patients in the test (95% CI 0.77 to 1.00) |

| Study | Phenotype prediction | Sample type | P2G AUC | Test samples | Reads P2G used, percent of the paper’s | Paper AUC (test) | Paper | Higher or within 0.02 | Tumour stage |
|---|---|---|---|---|---|---|---|---|---|
| SRP302308 | Breast cancer | plasma cfDNA | 0.937 | 65 (42 patients, 23 in the comparison group) | 22.3% | 0.834 (independent validation cohort) | Yang X 2021 [36] | yes | Stage I: AUC 0.848, from 10 stage I patients in the test; Stage II: AUC 0.958, from 25 stage II patients in the test; Stage III: AUC 1.000, from 6 stage III patients in the test (95% CI 0.81 to 1.00); Stage IV: AUC 0.913, from 1 stage IV patient in the test (too few to be sure) |
| SRP610281 | Gastric cancer | plasma cfDNA | 0.904 | 196 (82 patients, 114 in the comparison group) | 22.6% | 0.870 (independent validation cohort); 0.850 (nested cross-validation on discovery cohort) | Long VD 2026 [8] | yes | Stage I: AUC 0.873, from 23 stage I patients in the test; Stage II: AUC 0.886, from 12 stage II patients in the test; Stage III: AUC 0.939, from 40 stage III patients in the test; Unspecified stage: AUC 0.833, from 7 patients whose stage was not recorded |

| Study | Phenotype prediction | Sample type | P2G AUC | Test samples | Reads P2G used, percent of the paper’s | Paper AUC (test) | Paper | Higher or within 0.02 | Tumour stage |
| --- | --- | --- | --- | --- | --- | --- | --- | --- | --- |
| SRP273769 | Diffuse large B-cell lymphoma vs follicular lymphoma | plasma cfDNA | 0.860 | 15 (10 patients, 5 in the comparison group) | 8.9% | 0.917 (held-out testing set) | Chiu BC 2021 [37] | no | The study does not say which patient had which stage. Across its 48 large B-cell lymphoma patients: stage I or II 17, stage III or IV 20, not recorded 11. Across its 25 follicular lymphoma patients: stage I or II 5, stage III or IV 17, not recorded 3. |
| SRP432064 | Lung cancer | plasma cfDNA | 0.922 | 44 (19 patients, 25 in the comparison group) | 4.3% | 0.956 (nested 5-fold cross-validation, 20 repeats) | Kwon HJ 2023 [38] | no | Stage I: AUC 0.863, from 7 stage I patients in the test; Stage II: AUC 1.000, from 2 stage II patients in the test (too few to be sure; 95% CI 0.60 to 1.00); Stage III: AUC 0.980, from 4 stage III patients in the test (too few to be sure); Stage IV: AUC 0.927, from 6 stage IV patients in the test |

| Study | Phenotype prediction | Sample type | P2G AUC | Test samples | Reads P2G used, percent of the paper's | Paper AUC (test) | Paper | Higher or within 0.02 | Tumour stage |
|---|---|---|---|---|---|---|---|---|---|
| SRP420167 | Breast cancer | plasma cfDNA | 0.937 | 104 (48 patients, 56 in the comparison group) | 18.6% | 0.910 (independent validation cohort); 0.790 (10-fold cross-validation on discovery cohort) | Pham TMQ 2023 [39] | yes | Stage I: AUC 0.966, from 9 stage I patients in the test; Stage II: AUC 0.920, from 17 stage II patients in the test; Stage III: AUC 0.875, from 8 stage III patients in the test; Unspecified stage: AUC 0.973, from 14 patients whose stage was not recorded |
| SRP278818 | Glioblastoma | platelet RNA | 0.974 | 122 (49 patients, 73 in the comparison group) | 15.2% | 0.970 (independent validation series) | Sol N 2020 [12] | yes | Glioblastoma is not given a stage; all patients had grade 4 tumours. |
| SRP432064 | Colon cancer | plasma cfDNA | 0.928 | 44 (19 patients, 25 in the comparison group) | 4.3% | 0.978 (20 repeats of nested 5-fold cross-validation) | Kwon HJ 2023 [38] | no | Stage I: AUC 0.960, from 5 stage I patients in the test; Stage II: AUC 0.833, from 6 stage II patients in the test; Stage III: AUC 0.987, from 6 stage III patients in the test; Stage IV: AUC 0.960, from 2 stage IV patients in the test (too few to be sure) |

| Study | Phenotype prediction | Sample type | P2G AUC | Test samples | Reads P2G used, percent of the paper’s | Paper AUC (test) | Paper | Higher or within 0.02 | Tumour stage |
|---|---|---|---|---|---|---|---|---|---|
| PRJNA494975 | Advanced breast cancer | plasma cfDNA | 0.813 | 22 (14 patients, 8 in the comparison group) | 6.9% | 0.971 (independent test set) | Gao Y 2022 [40] | no | All 14 breast cancer patients in the test had stage IV (advanced) breast cancer, so its AUC (0.813) is the stage IV result. |
| SRP546783 | Preeclampsia | plasma cfDNA | 0.769 | 74 (20 patients, 54 in the comparison group) | 10.7% | 0.868 (held-out validation set of 20 samples); 0.699 (held-out test set of 43 samples) | Baetens M 2024 [41] | no | Not a cancer, so there is no stage. |
| SRP080977 | Gastric cancer | plasma cfDNA | 0.880 | 30 (12 patients, 18 in the comparison group) | 7.2% | 0.930 (validation batch); 0.970 (additional independently collected validation batch) | Li W 2017 [15] | no | Stage I: AUC 1.000, from 2 stage I patients in the test (too few to be sure; 95% CI 0.60 to 1.00); Stage II: AUC 0.833, from 2 stage II patients in the test (too few to be sure); Stage III: AUC 0.778, from 5 stage III patients in the test; Stage IV: AUC 1.000, from 2 stage IV patients in the test (too few to be sure; 95% CI 0.60 to 1.00); Unspecified stage: AUC 1.000, from 1 patient whose stage was not recorded (too few to be sure; 95% CI 0.44 to 1.00) |

| Study | Phenotype prediction | Sample type | P2G AUC | Test samples | Reads P2G used, percent of the paper’s | Paper AUC (test) | Paper | Higher or within 0.02 | Tumour stage |
|---|---|---|---|---|---|---|---|---|---|
| SRP341621 | Colorectal cancer | plasma cfDNA | 0.643 | 17 (10 patients, 7 in the comparison group) | 9.4% | 0.930 (held-out test split); 0.790 (same split) | Cui XL 2024 [42] | no | Stage I: AUC 0.929, from 2 stage I patients in the test (too few to be sure); Stage II: AUC 0.607, from 4 stage II patients in the test (too few to be sure); Stage III: AUC 0.500, from 2 stage III patients in the test (too few to be sure); Stage IV: AUC 0.571, from 2 stage IV patients in the test (too few to be sure) |
| SRP722164 | Parkinson’s disease | plasma cfDNA | 0.860 | 24 (13 patients, 11 in the comparison group) | 100% | 1.000 (out-of-fold 10-fold CV) | Pollard C 2026 [43] | no | Not a cancer, so there is no stage. |
| SRP519537 | Pancreatic cancer vs benign | plasma cfRNA | 0.732 | 22 (8 patients, 14 in the comparison group) | 1.7% | 0.904 (independent validation cohort); 0.945 (10-fold cross-validation) | Moore TW 2025 [44] | no | Stage I: AUC 1.000, from 1 stage I patient in the test (too few to be sure; 95% CI 0.44 to 1.00); Stage III: AUC 0.804, from 4 stage III patients in the test (too few to be sure); Stage IV: AUC 0.548, from 3 stage IV patients in the test (too few to be sure) |

| Study | Phenotype prediction | Sample type | P2G AUC | Test samples | Reads P2G used, percent of the paper's | Paper AUC (test) | Paper | Higher or within 0.02 | Tumour stage |
|---|---|---|---|---|---|---|---|---|---|
| SRP299294 | Acute myeloid leukemia | plasma cfDNA | 0.776 | 32 (24 patients, 8 in the comparison group) | 7.6% | 0.981 (held-out validation set); 0.946 (independent test set) | Shao J 2022 [45] | no | Leukaemia is not given a stage. The study gives risk groups for all 61 patients: favourable 7, intermediate 33, adverse 21. |
| SRP080977 | Colon cancer | plasma cfDNA | 0.711 | 29 (10 patients, 19 in the comparison group) | 7.2% | 0.950 (validation batch); 0.940 (additional independently collected validation batch) | Li W 2017 [15] | no | Stage II: AUC 0.895, from 1 stage II patient in the test (too few to be sure); Stage III: AUC 0.816, from 6 stage III patients in the test; Stage IV: AUC 0.439, from 3 stage IV patients in the test (too few to be sure) |
| SRP636578 | Stage I colorectal cancer | plasma cfDNA | 0.600 | 11 (5 patients, 6 in the comparison group) | 0.3% | 0.950 (leave-one-out cross-validation repeated with 25 random seeds) | Puddu F 2026 [16] | no | All 5 colorectal cancer patients in the test had stage I cancer, so its AUC (0.600) is the stage I result. |
| SRP576513 | Chronic fatigue syndrome (ME/CFS) vs healthy | plasma cfRNA | 0.498 | 34 (19 patients, 15 in the comparison group) | 5.1% | 0.810 (held-out test set) | Gardella AE 2025 [46] | no | Not a cancer, so there is no stage. |

| Study | Phenotype prediction | Sample type | P2G AUC | Test samples | Reads P2G used, percent of the paper’s | Paper AUC (test) | Paper | Higher or within 0.02 | Tumour stage |
|---|---|---|---|---|---|---|---|---|---|
| SRP502369 | Colorectal cancer vs no cancer | plasma cfRNA (microbiome-derived) | 0.595 | 26 (14 patients, 12 in the comparison group) | 21.3% | 0.920 (repeated bootstrap and k-fold CV with 25% held-out validation set); 0.980 (leave-one-out cross-validation); 0.680 (bootstrap / LOOCV) | Ju CW 2026 [47] | no | The study does not say which patient had which stage. Across the 27 colorectal cancer patients in its discovery group: stage 0 5, stage I 6, stage II 8, stage III 8. |
| SRP435125 | Lung cancer on EGFR drugs, stable vs progressing disease | plasma cfDNA | 0.547 | 60 (48 patients, 12 in the comparison group) | 7.1% | 0.998 (10-fold cross-validation; the 888 peaks were selected on the full sample set before CV) | Peng Y 2025 [48] | no | All patients had lung cancer that had spread to other organs. The study does not say which patient had which stage. |
| SRP722164 | Alzheimer’s disease | plasma cfDNA | 0.646 | 20 (9 patients, 11 in the comparison group) | 100% | 0.999 (out-of-fold predictions from 10-fold cross-validation) | Pollard C 2026 [43] | no | Not a cancer, so there is no stage. |
| SRP566788 | Peritoneal metastasis vs no peritoneal metastasis | plasma cfDNA | 0.795 | 112 (71 patients, 41 in the comparison group) | 101% | 0.827 (nested cross-validation, mean AUC of 10 outer folds, 100 repeats) | Malina YFM 2025 [49] | no | The study does not give stages; all patients had colorectal or appendiceal cancer. |

**Supplementary Table S2.** Top 10 sequences of two pregnancy models and four cancer models (rank in the model). Sequences with 6 or more of one base in a row are left out; ranks are kept, so some rank numbers are missing. Match: how the sequence lines up with GRCh38, checked after the model was built. Places count on chromosomes 1 to 22, X, Y and M only (alt, patch and unplaced contigs are ignored), and a BLAST match counts only at an e-value of 0.05 or lower. The highest-scoring place is used: one best place names the gene there; several places with the same best score are a multi-copy gene when they all lie in one gene family (a pseudogene counts in the family of its parent gene; paralogs with different names, such as ZXDA and ZXDB, are different families), the mitochondrial gene when chrM is one of them, and otherwise a repeat with no single gene, whose places may lie in different genes or outside genes; a sequence with no significant match is not identified (3 of them were also checked against GENCODE transcripts, HLA, rRNA, vectors and proteins with blastx, with no match). The gastric panel is bisulfite converted, so it shows the converted aligner place only, with no BLAST check. The sequences are each model's top 10.

| Model (held-out AUC) | Rank | Sequence | Gene | Position (GRCh38) | Region | Match to the genome | Higher in |
| --- | --- | --- | --- | --- | --- | --- | --- |
| Preeclampsia, later sequencing batch (PRJNA792450), AUC 0.688 (20 test samples) | 1 | GGTTTGGTTG<br>GTTCGGGGTA<br>TGGGGTTAGC<br>AGCGGTGTG | not in a gene | chrM:520 | between genes | placed by local blastn at its one best place (100% identity) | control |
| Preeclampsia, later sequencing batch (PRJNA792450), AUC 0.688 (20 test samples) | 2 | AGTCTGATGT<br>ACAAATACAT<br>CTTCTTTGGT<br>GTCATTTCG | YBX3 | chr12:10,718,088 | exon | partly placed; the placed part matches exactly | control |
| Preeclampsia, later sequencing batch (PRJNA792450), AUC 0.688 (20 test samples) | 3 | GCCGAACCTT<br>GCCTTCCGCC<br>TTGTGGGCTC<br>GGCCCCACT | PRDX5 | chr11:64,320,761 | exon | placed by local blastn at its one best place (100% identity over part of the sequence) | control |
| Preeclampsia, later sequencing batch (PRJNA792450), AUC 0.688 (20 test samples) | 4 | TTCTGTTTCT<br>CTCTGTCTCT<br>GTCCATCTCT<br>GTCTTTCTC | repeat (8 places), no single gene | several places | several places | repeat (8 places), no single gene: matches equally well at 8 places in GRCh38 that are not all in one gene family | control |
| Preeclampsia, later sequencing batch (PRJNA792450), AUC 0.688 (20 test samples) | 5 | TGCATTACTC<br>ACCCGTTCGC<br>CACTCGCCGC<br>CAGGCCGAA | not identified (no significant match) | none | not placed | no match anywhere: GRCh38, GENCODE transcripts, HLA, rRNA and vectors (local blastn), and proteins (blastx, Swiss-Prot); not identified | preeclampsia |

| Model (held-out AUC) | Rank | Sequence | Gene | Position (GRCh38) | Region | Match to the genome | Higher in |
| --- | --- | --- | --- | --- | --- | --- | --- |
| Preeclampsia, later sequencing batch (PRJNA792450), AUC 0.688 (20 test samples) | 6 | TATGCCTACA<br>GCACCCGGTA<br>TTCCCAGGCG<br>GTCTCCCAT | RNA5SP202 | chr6:4,428,045 | exon | placed by local blastn at its one best place (97% identity); the aligner reported chr1:228,623,668, which scores lower | preeclampsia |
| Preeclampsia, later sequencing batch (PRJNA792450), AUC 0.688 (20 test samples) | 7 | CCCAGCCCCA<br>CCCTGGCCCT<br>TCTTGGCATT<br>CTTCCTCTT | RPS9 family (multi-copy, 2 places) | several places | several places | multi-copy gene: RPS9 family (matches equally well at 2 places, all in RPS9 family genes: RPS9 on chr19 and an unnamed RPS9 processed pseudogene (ENSG00000237214) on chr22) | control |
| Preeclampsia, later sequencing batch (PRJNA792450), AUC 0.688 (20 test samples) | 8 | AATTAAACAG<br>TCGGATTCCC<br>CTTGTCCGTA<br>CCAGTTCTG | repeat (3 places), no single gene | several places | several places | repeat (3 places), no single gene: matches equally well at 3 places in GRCh38 that are not all in one gene family; the places are in two long non-coding RNA genes on chr21 (ENSG00000278996, ENSG00000280441) | preeclampsia |
| Preeclampsia, later sequencing batch (PRJNA792450), AUC 0.688 (20 test samples) | 9 | TGTGTATCAC<br>ACCATCTCTA<br>GGCTTCACAC<br>TTCATGACT | MAST4 | chr5:66,736,727 | intron | placed by local blastn at its one best place (100% identity) | preeclampsia |
| Preeclampsia, later sequencing batch (PRJNA792450), AUC 0.688 (20 test samples) | 10 | CTGTGAATTG<br>CACAACTCAC<br>ACAGTAATGT<br>AGCTTCACA | repeat (15 places), no single gene | several places | several places | repeat (15 places), no single gene: matches equally well at 15 places in GRCh38 that are not all in one gene family | control |
| Preeclampsia vs normal blood pressure (UCSD triage), AUC 0.848 | 1 | GCGGTGACAA<br>TGGAGATCGG<br>AAGAGCACAC<br>GTCTGAACT | not identified | none | not placed | RNA piece too short to identify | preeclampsia |
| Preeclampsia vs normal blood pressure (UCSD triage), AUC 0.848 | 2 | TTTGGTCTTT<br>CAGCAGATCG<br>GAAGAGCACA<br>CGTCTGAAC | not identified | none | not placed | RNA piece too short to identify | preeclampsia |

| Model (held-out AUC) | Rank | Sequence | Gene | Position (GRCh38) | Region | Match to the genome | Higher in |
|---|---|---|---|---|---|---|---|
| Preeclampsia vs normal blood pressure (UCSD triage), AUC 0.848 | 3 | CTGGTAAGGC<br>TAGATCGGAA<br>GAGCACACGT<br>CTGAACTCC | not identified | none | not placed | RNA piece too short to identify | preeclampsia |
| Preeclampsia vs normal blood pressure (UCSD triage), AUC 0.848 | 4 | GGAGTGGTAG<br>TTCAGTAGAT<br>CGGAAGAGCA<br>CACGTCTGA | not identified (no significant match) | none | not placed | short RNA piece: no significant match in GRCh38 (local blastn, e-value 0.05); not identified; NCBI BLAST and blastx not sent | preeclampsia |
| Preeclampsia vs normal blood pressure (UCSD triage), AUC 0.848 | 5 | GTGTGTGGAA<br>CTAGGGTAAC<br>GACAAGATCG<br>GAAGAGCAC | not identified (no significant match) | none | not placed | short RNA piece: no significant match in GRCh38 (local blastn, e-value 0.05); not identified; NCBI BLAST and blastx not sent | normal blood pressure |
| Preeclampsia vs normal blood pressure (UCSD triage), AUC 0.848 | 6 | GACGTGGGGG<br>TAGATCGGAA<br>GAGCACACGT<br>CTGAACTCC | not identified | none | not placed | RNA piece too short to identify | preeclampsia |
| Preeclampsia vs normal blood pressure (UCSD triage), AUC 0.848 | 7 | TGTCACAGCA<br>GATCGGAAGA<br>GCACACGTCT<br>GAACTCCAG | not identified | none | not placed | RNA piece too short to identify | preeclampsia |
| Preeclampsia vs normal blood pressure (UCSD triage), AUC 0.848 | 8 | GCTGGAGTGC<br>AGTGGAGATC<br>GGAAGAGCAC<br>ACGTCTGAA | not identified (no significant match) | none | not placed | short RNA piece: no significant match in GRCh38 (local blastn, e-value 0.05); not identified; NCBI BLAST and blastx not sent | preeclampsia |
| Preeclampsia vs normal blood pressure (UCSD triage), AUC 0.848 | 9 | CTCCGAAAGG<br>AGATCGGAAG<br>AGCACACGTC<br>TGAACTCCA | not identified | none | not placed | RNA piece too short to identify | normal blood pressure |
| Preeclampsia vs normal blood pressure (UCSD triage), AUC 0.848 | 10 | GACGACCATA<br>GAGCAAGATC<br>GGAAGAGCAC<br>ACGTCTGAA | not identified (no significant match) | none | not placed | short RNA piece: no significant match in GRCh38 (local blastn, e-value 0.05); not identified; NCBI BLAST and blastx not sent | preeclampsia |

| Model (held-out AUC) | Rank | Sequence | Gene | Position (GRCh38) | Region | Match to the genome | Higher in |
| --- | --- | --- | --- | --- | --- | --- | --- |
| Gastric cancer (SRP610281), AUC 0.904 | 3 | TTTGAGGGTG<br>TTACGGGGTT<br>GTTAGGTTGT<br>TTTTCGTTT | not identified | none | not placed | not placed by the aligner; the read is bisulfite converted (C read as T), so plain blastn on the unconverted genome cannot place it; NCBI BLAST and blastx not sent | gastric cancer |
| Gastric cancer (SRP610281), AUC 0.904 | 4 | TGTAGGTAGG<br>TATGTGTGTG<br>TGTGTGTGTG<br>TGTGTGTGT | ANKS1B | chr12:99,121,310 | intron | 1 difference from GRCh38 | gastric cancer |
| Gastric cancer (SRP610281), AUC 0.904 | 5 | CGTTCGGGTT<br>GGAGTGTAGT<br>GGCGTTATTT<br>TGGTTTATT | not identified | none | not placed | not placed by the aligner; the read is bisulfite converted (C read as T), so plain blastn on the unconverted genome cannot place it; NCBI BLAST and blastx not sent | no disease |
| Gastric cancer (SRP610281), AUC 0.904 | 7 | ATGTCGTTTT<br>ATTTTATTTT<br>ATTCGTTTTC<br>GTTTTATTC | not identified | none | not placed | not placed by the aligner; the read is bisulfite converted (C read as T), so plain blastn on the unconverted genome cannot place it; NCBI BLAST and blastx not sent | no disease |
| Gastric cancer (SRP610281), AUC 0.904 | 11 | ATTAGATCGA<br>AGTAATTTTA<br>GAAATTATTT<br>TGTGATGTT | not identified | none | not placed | not placed by the aligner; the read is bisulfite converted (C read as T), so plain blastn on the unconverted genome cannot place it; NCBI BLAST and blastx not sent | no disease |
| Gastric cancer (SRP610281), AUC 0.904 | 12 | TTGGTTGATA<br>TGTTTGGTTT<br>TGTTTGTTGG<br>TTGGTTTGG | not identified | none | not placed | not placed by the aligner; the read is bisulfite converted (C read as T), so plain blastn on the unconverted genome cannot place it; NCBI BLAST and blastx not sent | gastric cancer |

| Model (held-out AUC) | Rank | Sequence | Gene | Position (GRCh38) | Region | Match to the genome | Higher in |
|---|---|---|---|---|---|---|---|
| Gastric cancer (SRP610281), AUC 0.904 | 15 | CGAGGTTGGA<br>GTGTAGTGGT<br>GTTATTTTGG<br>TTTATTGTA | not identified | none | not placed | not placed by the aligner; the read is bisulfite converted (C read as T), so plain blastn on the unconverted genome cannot place it; NCBI BLAST and blastx not sent | no disease |
| Gastric cancer (SRP610281), AUC 0.904 | 16 | AGGTCGCGGG<br>TTAGCGGTTC<br>GGGGGTTTTC<br>GATTCGAGT | not identified | none | not placed | not placed by the aligner; the read is bisulfite converted (C read as T), so plain blastn on the unconverted genome cannot place it; NCBI BLAST and blastx not sent | gastric cancer |
| Gastric cancer (SRP610281), AUC 0.904 | 17 | GTAATATTTA<br>TCGCGAAGGT<br>TTGTAGTTTT<br>ATTTTTGAG | not identified | none | not placed | not placed by the aligner; the read is bisulfite converted (C read as T), so plain blastn on the unconverted genome cannot place it; NCBI BLAST and blastx not sent | gastric cancer |
| Gastric cancer (SRP610281), AUC 0.904 | 20 | TATAAATGTA<br>TTAATTATGG<br>AAATATTATT<br>TATATAGTT | not identified | none | not placed | not placed by the aligner; the read is bisulfite converted (C read as T), so plain blastn on the unconverted genome cannot place it; NCBI BLAST and blastx not sent | gastric cancer |
| Colorectal cancer, vesicle RNA (SRP345647), AUC 0.956 | 1 | GCTGCTGCAC<br>CAAGATCGGA<br>AGAGCACACG<br>TCTGAACTC | not identified | none | not placed | RNA piece too short to identify | healthy |
| Colorectal cancer, vesicle RNA (SRP345647), AUC 0.956 | 2 | CGGAGAACTG<br>ATAAGGGAGA<br>TCGGAAGAGC<br>ACACGTCTG | not identified (no significant match) | none | not placed | short RNA piece: no significant match in GRCh38 (local blastn, e-value 0.05); not identified; NCBI BLAST and blastx not sent | colorectal cancer |
| Colorectal cancer, vesicle RNA (SRP345647), AUC 0.956 | 3 | GATAAGCGTC<br>GGTAGATCGG<br>AAGAGCACAC<br>GTCTGAACT | not identified | none | not placed | RNA piece too short to identify | colorectal cancer |

| Model (held-out AUC) | Rank | Sequence | Gene | Position (GRCh38) | Region | Match to the genome | Higher in |
|---|---|---|---|---|---|---|---|
| Colorectal cancer, vesicle RNA (SRP345647), AUC 0.956 | 4 | GCCGGAAACT<br>TGGTCAAACT<br>TGGTCAAGAT<br>CGGAAGAGC | not identified (no significant match) | none | not placed | short RNA piece: no significant match in GRCh38 (local blastn, e-value 0.05); not identified; NCBI BLAST and blastx not sent | colorectal cancer |
| Colorectal cancer, vesicle RNA (SRP345647), AUC 0.956 | 5 | GACCACGTGG<br>GAATCCTAGG<br>TGAGATCGGA<br>AGAGCACAC | not identified (no significant match) | none | not placed | short RNA piece: no significant match in GRCh38 (local blastn, e-value 0.05); not identified; NCBI BLAST and blastx not sent | colorectal cancer |
| Colorectal cancer, vesicle RNA (SRP345647), AUC 0.956 | 6 | GATTTTTACT<br>TTGAAGATCG<br>GAAGAGCACA<br>CGTCTGAAC | not identified | none | not placed | RNA piece too short to identify | colorectal cancer |
| Colorectal cancer, vesicle RNA (SRP345647), AUC 0.956 | 8 | TGACTGCCTG<br>GAAAGATAAG<br>ATCGGAAGAG<br>CACACGTCT | not identified (no significant match) | none | not placed | short RNA piece: no significant match in GRCh38 (local blastn, e-value 0.05); not identified; NCBI BLAST and blastx not sent | colorectal cancer |
| Colorectal cancer, vesicle RNA (SRP345647), AUC 0.956 | 9 | AATGCACATA<br>TCTAAGTCTG<br>AAAAACGAAA<br>TAGCACACA | not identified (no significant match) | none | not placed | no match anywhere: GRCh38, GENCODE transcripts, HLA, rRNA and vectors (local blastn), and proteins (blastx, Swiss-Prot); not identified | colorectal cancer |
| Colorectal cancer, vesicle RNA (SRP345647), AUC 0.956 | 10 | CAACTGTTAA<br>CAATGGATAT<br>CTTGGTTCTC<br>GCAACGATG | not identified (no significant match) | none | not placed | no match anywhere: GRCh38, GENCODE transcripts, HLA, rRNA and vectors (local blastn), and proteins (blastx, Swiss-Prot); not identified | healthy |
| Colorectal cancer, vesicle RNA (SRP345647), AUC 0.956 | 11 | GATGATCCGC<br>CACACTGGGA<br>AGATCGGAAG<br>AGCACACGT | not identified (no significant match) | none | not placed | short RNA piece: no significant match in GRCh38 (local blastn, e-value 0.05); not identified; NCBI BLAST and blastx not sent | colorectal cancer |
| Lung cancer, cfDNA methylation (SRP432064), AUC 0.922 | 1 | CCTCCTGAGC<br>GGCAGTTCGC<br>CCCCGAGGGC<br>GGTCGTCAG | SPCS3-AS1 | chr4:176,320,337 | exon | exact | healthy |

| Model (held-out AUC) | Rank | Sequence | Gene | Position (GRCh38) | Region | Match to the genome | Higher in |
|---|---|---|---|---|---|---|---|
| Lung cancer, cfDNA methylation (SRP432064), AUC 0.922 | 2 | GGAAGAGAGC<br>GGGAGTGGGA<br>GTGGGAAAGG<br>CCAGGGATT | SH3D19 | chr4:151,325,599 | exon | exact | lung cancer |
| Lung cancer, cfDNA methylation (SRP432064), AUC 0.922 | 3 | CAGGTCTCGG<br>ACTCCGGAAC<br>CTACTTCGCG<br>CCTCCAGAC | NMD3 | chr3:161,221,395 | exon | exact | lung cancer |
| Lung cancer, cfDNA methylation (SRP432064), AUC 0.922 | 4 | AGGAGTGGAG<br>GGGTGGAGGG<br>TTCCTGGAGA<br>GGTCGGGAG | CASTOR1 | chr22:30,288,963 | intron | exact | healthy |
| Lung cancer, cfDNA methylation (SRP432064), AUC 0.922 | 5 | TCTGCGGCCG<br>TAGACCCTCG<br>GGGTCGTGCA<br>CCCGCGACC | KCNS3 | chr2:17,878,919 | intron | exact | lung cancer |
| Lung cancer, cfDNA methylation (SRP432064), AUC 0.922 | 6 | TCATTGAATA<br>TTAATCATGC<br>GCCGGGAGCG<br>GGAAGGCGG | not in a gene | chr18:62,715,334 | between genes | exact | healthy |
| Lung cancer, cfDNA methylation (SRP432064), AUC 0.922 | 7 | GGCCAGGTGG<br>GCAGGCCATT<br>TGGGGAAGGG<br>ACACCTGAG | TFAP4 | chr16:4,271,774 | intron | exact | healthy |
| Lung cancer, cfDNA methylation (SRP432064), AUC 0.922 | 8 | GATTTCCATC<br>TCTGCGTCCG<br>AGAGGCTCGG<br>CTGGAACCA | repeat (2 places), no single gene | several places | several places | repeat (2 places), no single gene: matches equally well at 2 places in GRCh38 that are not all in one gene family; the places are in ZXDB (chrX:57,592,019) and ZXDA (chrX:57,910,412), two paralogs with different names | healthy |

| Model (held-out AUC) | Rank | Sequence | Gene | Position (GRCh38) | Region | Match to the genome | Higher in |
|---|---|---|---|---|---|---|---|
| Lung cancer, cfDNA methylation (SRP432064), AUC 0.922 | 9 | GGTGATTGGG<br>TAGAAGCCAC<br>AGGCGGGGCG<br>CGGCCATTG | not in a gene | chr16:58,629,930 | between genes | exact | healthy |
| Lung cancer, cfDNA methylation (SRP432064), AUC 0.922 | 10 | TGCCCAGCAC<br>CTCCAGACCC<br>GGTCCCCGGT<br>CCTGGGGCC | NSG1 | chr4:4,387,304 | intron | exact | healthy |
| Liver cancer, 5hmC cfDNA (SRP074577), AUC 0.920 | 1 | CAGGCCTACG<br>TTGGAAAAGG<br>AAATATCTTC<br>CCATAACAA | repeat (2,114 places), no single gene | several places | several places | repeat (2,114 places), no single gene: matches equally well at 2,114 places in GRCh38 that are not all in one gene family | hepatitis B or healthy |
| Liver cancer, 5hmC cfDNA (SRP074577), AUC 0.920 | 2 | AATGTCTTCT<br>TTTGAGAAGT<br>GTCTGTTCAT<br>ATCCTTCAC | repeat (1,421 places), no single gene | several places | several places | repeat (1,421 places), no single gene: matches equally well at 1,421 places in GRCh38 that are not all in one gene family | hepatitis B or healthy |
| Liver cancer, 5hmC cfDNA (SRP074577), AUC 0.920 | 4 | TCCTTTCAAT<br>TCCATTTCAT<br>TCGACTCCAT<br>TATATTCGA | not in a gene | chrY:56,728,141 | between genes | placed by local blastn at its one best place (100% identity) | liver cancer |
| Liver cancer, 5hmC cfDNA (SRP074577), AUC 0.920 | 5 | TCCTTTCGAC<br>ACCCAGCCTT<br>TCCAGTCAAT<br>GATTTTGGA | repeat (25 places), no single gene | several places | several places | repeat (25 places), no single gene: matches equally well at 25 places in GRCh38 that are not all in one gene family | liver cancer |
| Liver cancer, 5hmC cfDNA (SRP074577), AUC 0.920 | 6 | AAATGAAATC<br>GAACGGTAGG<br>AATCGTACAG<br>AACGGAAAG | repeat (3 places), no single gene | several places | several places | repeat (3 places), no single gene: matches equally well at 3 places in GRCh38 that are not all in one gene family | liver cancer |

| Model (held-out AUC) | Rank | Sequence | Gene | Position (GRCh38) | Region | Match to the genome | Higher in |
|---|---|---|---|---|---|---|---|
| Liver cancer, 5hmC cfDNA (SRP074577), AUC 0.920 | 7 | CGTGGGGACA<br>CAAAGGAACC<br>AGGGCAAAGC<br>TCCCTCAGC | WASH family (multi-copy, 7 places) | several places | several places | multi-copy gene: WASH family (matches equally well at 7 places, all in WASH family genes: WASHC1 and its pseudogenes WASH2P, WASH3P, WASH5P, WASH7P, WASH8P, WASH9P) | liver cancer |
| Liver cancer, 5hmC cfDNA (SRP074577), AUC 0.920 | 8 | TGGCTAGGCT<br>GGTCTCAAAC<br>TCCTGACCTC<br>AGGTGATCC | repeat (184 places), no single gene | several places | several places | repeat (184 places), no single gene: matches equally well at 184 places in GRCh38 that are not all in one gene family | liver cancer |
| Liver cancer, 5hmC cfDNA (SRP074577), AUC 0.920 | 9 | GGGGACACAA<br>AGGAACCAGG<br>GCAAAGCTCC<br>CTCAGCCCC | WASH family (multi-copy, 7 places) | several places | several places | multi-copy gene: WASH family (matches equally well at 7 places, all in WASH family genes: WASHC1 and its pseudogenes WASH2P, WASH3P, WASH5P, WASH7P, WASH8P, WASH9P) | liver cancer |
| Liver cancer, 5hmC cfDNA (SRP074577), AUC 0.920 | 10 | GTAATTTTAG<br>TAGAGACGGG<br>GTTTCACCAT<br>GTTGGCCAG | repeat (125 places), no single gene | several places | several places | repeat (125 places), no single gene: matches equally well at 125 places in GRCh38 that are not all in one gene family | liver cancer |
| Liver cancer, 5hmC cfDNA (SRP074577), AUC 0.920 | 11 | TTTCCAATCT<br>ATTCGAGTCC<br>ATTGCATTCC<br>AGTCCAATC | repeat (15 places), no single gene | several places | several places | repeat (15 places), no single gene: matches equally well at 15 places in GRCh38 that are not all in one gene family | liver cancer |

**Supplementary Table S3.** Repeat sequences chosen by P2G models in 2 or more studies of the same disease (36 rows: 15 simple repeats, 8 Alu repeats, 13 satellite repeats of the GGAAT type found near centromeres). Each row is one identical sequence. Counts of studies, different labs and models are over all P2G models with saved sequences (the top 10 sequences of each model plus the cross-study sequence sets). BLAST identity: share of aligned bases that match GRCh38 at the best BLAST hit. BLAST coverage: share of the sequence length in that alignment. Cross-study sequences (31 bases) pass with 29 or more bases aligned and at most 1 mismatch, so only the lower bounds ($\geq$96.5% identity, $\geq$93.5% coverage) are known. Direction: the number of models with the sequence higher in cases or in controls; where only the model weight is recorded, the number of positive and negative weights. Models per study: how many models in each study use this sequence.

| Repeat type | Disease | Sequence | Gene of the sequence | Studies | Different labs | Models | Interest | DNA or RNA | Reading | BLAST identity | BLAST coverage | Studies (site) | Direction | Models per study |
|---|---|---|---|---|---|---|---|---|---|---|---|---|---|---|
| Simple repeat | Colorectal cancer | ACACACACAC ACACACACAC ACACACACACA | CACHD1 | 5 | 2 | 9 | likely technical | DNA and RNA (4 DNA, 1 RNA studies) | repeat | $\geq$96.5% (8 cross-study sequences, at most 1 mismatch) | $\geq$93.5% (8 cross-study sequences, at most 1 mismatch) | SRP080977 (UChicago/Northwestern), SRP433251 (UChicago/Northwestern), SRP502369 (UChicago/Northwestern), SRP566788 (UChicago/Northwestern), SRP736589 (Ho Chi Minh City) | higher in cases 0, higher in controls 1; weights: positive 5, negative 3 | SRP080977: 1 model; SRP433251: 2 models; SRP502369: 1 model; SRP566788: 4 models; SRP736589: 1 model |
| Simple repeat | Colorectal cancer | GTGTGTGTGT GTGTGTGTGT GTGTGTGTGT G | none | 4 | 4 | 5 | likely technical | DNA and RNA (3 DNA, 1 RNA studies) | repeat | $\geq$96.5% (5 cross-study sequences, at most 1 mismatch) | $\geq$93.5% (5 cross-study sequences, at most 1 mismatch) | SRP319399 (Tsinghua), SRP432064, SRP433251 (UChicago/Northwestern), SRP736589 (Ho Chi Minh City) | weights: positive 4, negative 1 | SRP319399: 1 model; SRP432064: 1 model; SRP433251: 1 model; SRP736589: 2 models |
| Simple repeat | Colorectal cancer | TGTGTGTGTG TGTGTGTGTG TGTGTGTGTGT | none | 3 | 3 | 7 | likely technical | DNA and RNA (2 DNA, 1 RNA studies) | repeat | $\geq$96.5% (7 cross-study sequences, at most 1 mismatch) | $\geq$93.5% (7 cross-study sequences, at most 1 mismatch) | SRP319399 (Tsinghua), SRP566788 (UChicago/Northwestern), SRP736589 (Ho Chi Minh City) | weights: positive 2, negative 5 | SRP319399: 1 model; SRP566788: 5 models; SRP736589: 1 model |
| Simple repeat | Several cancers pooled vs controls | ACACACACAC ACACACACAC ACACACACACA | none | 3 | 2 | 3 | likely technical | DNA and RNA (2 DNA, 1 RNA studies) | repeat | $\geq$96.5% (3 cross-study sequences, at most 1 mismatch) | $\geq$93.5% (3 cross-study sequences, at most 1 mismatch) | SRP080977 (UChicago/Northwestern), SRP341621 (UChicago/Northwestern), SRP343186 (Tsinghua) | weights: positive 2, negative 1 | SRP080977: 1 model; SRP341621: 1 model; SRP343186: 1 model |

| Repeat type | Disease | Sequence | Gene of the sequence | Studies | Different labs | Models | Interest | DNA or RNA | Reading | BLAST identity | BLAST coverage | Studies (site) | Direction | Models per study |
|---|---|---|---|---|---|---|---|---|---|---|---|---|---|---|
| Simple repeat | Lung cancer | CTCTCTCTCT<br>CTCTCTCTCT<br>CTCTCTCTCTC | none | 2 | 2 | 4 | likely technical | DNA and RNA (1 DNA, 1 RNA studies) | repeat | $\geq$96.5% (4 cross-study sequences, at most 1 mismatch) | $\geq$93.5% (4 cross-study sequences, at most 1 mismatch) | SRP375150 (UChicago/Northwestern), SRP404515 (Tsinghua) | weights: positive 2, negative 2 | SRP375150: 3 models; SRP404515: 1 model |
| Simple repeat | Lung cancer | CACACACACA<br>CACACACACA<br>CACACACACAC | none | 2 | 2 | 4 | likely technical | DNA and RNA (1 DNA, 1 RNA studies) | repeat | $\geq$96.5% (4 cross-study sequences, at most 1 mismatch) | $\geq$93.5% (4 cross-study sequences, at most 1 mismatch) | SRP375150 (UChicago/Northwestern), SRP404515 (Tsinghua) | weights: positive 1, negative 3 | SRP375150: 3 models; SRP404515: 1 model |
| Simple repeat | Several cancers pooled vs controls | TGTGTGTGTG<br>TGTGTGTGTG<br>TGTGTGTGTGT | none | 2 | 2 | 3 | likely technical | DNA and RNA (1 DNA, 1 RNA studies) | repeat | $\geq$96.5% (3 cross-study sequences, at most 1 mismatch) | $\geq$93.5% (3 cross-study sequences, at most 1 mismatch) | SRP341621 (UChicago/Northwestern), SRP343186 (Tsinghua) | weights: positive 0, negative 3 | SRP341621: 1 model; SRP343186: 2 models |
| Simple repeat | Several cancers pooled vs controls | CACACACACA<br>CACACACACA<br>CACACACACAC | none | 2 | 2 | 3 | likely technical | DNA and RNA (1 DNA, 1 RNA studies) | repeat | $\geq$96.5% (3 cross-study sequences, at most 1 mismatch) | $\geq$93.5% (3 cross-study sequences, at most 1 mismatch) | SRP343186 (Tsinghua), SRP375150 (UChicago/Northwestern) | weights: positive 3, negative 0 | SRP343186: 1 model; SRP375150: 2 models |
| Simple repeat | Colorectal cancer | CACACACACA<br>CACACACACA<br>CACACACACAC | none | 2 | 2 | 3 | likely technical | DNA | repeat | $\geq$96.5% (3 cross-study sequences, at most 1 mismatch) | $\geq$93.5% (3 cross-study sequences, at most 1 mismatch) | PRJNA529690, SRP433251 (UChicago/Northwestern) | weights: positive 0, negative 3 | PRJNA529690: 2 models; SRP433251: 1 model |
| Simple repeat | Colorectal cancer | GAGAGAGAGA<br>GAGAGAGAGA<br>GAGAGAGAGA<br>G | none | 2 | 2 | 2 | likely technical | DNA | repeat | $\geq$96.5% (2 cross-study sequences, at most 1 mismatch) | $\geq$93.5% (2 cross-study sequences, at most 1 mismatch) | SRP341621 (UChicago/Northwestern), SRP736589 (Ho Chi Minh City) | weights: positive 1, negative 1 | SRP341621: 1 model; SRP736589: 1 model |
| Simple repeat | Preeclampsia and pregnancy complications | GTGTGTGTGT<br>GTGTGTGTGT<br>GTGTGTGTGT<br>G | none | 2 | 2 | 2 | likely technical | DNA and RNA (1 DNA, 1 RNA studies) | repeat | $\geq$96.5% (2 cross-study sequences, at most 1 mismatch) | $\geq$93.5% (2 cross-study sequences, at most 1 mismatch) | SRP267167 (Amsterdam UMC), SRP271639 (UCLA) | weights: positive 1, negative 1 | SRP267167: 1 model; SRP271639: 1 model |
| Simple repeat | Liver cancer | CACACACACA<br>CACACACACA<br>CACACACACAC | none | 2 | 2 | 2 | likely technical | DNA and RNA (1 DNA, 1 RNA studies) | repeat | $\geq$96.5% (2 cross-study sequences, at most 1 mismatch) | $\geq$93.5% (2 cross-study sequences, at most 1 mismatch) | SRP080977 (UChicago/Northwestern), SRP319399 (Tsinghua) | weights: positive 1, negative 1 | SRP080977: 1 model; SRP319399: 1 model |
| Simple repeat | Liver cancer | ACACACACAC<br>ACACACACAC<br>ACACACACACA | none | 2 | 2 | 2 | likely technical | DNA and RNA (1 DNA, 1 RNA studies) | repeat | $\geq$96.5% (2 cross-study sequences, at most 1 mismatch) | $\geq$93.5% (2 cross-study sequences, at most 1 mismatch) | SRP319399 (Tsinghua), SRP690785 | weights: positive 0, negative 2 | SRP319399: 1 model; SRP690785: 1 model |
| Simple repeat | Gastric cancer | TGTGTGTGTG<br>TGTGTGTGTG<br>TGTGTGTGTGT | none | 2 | 2 | 2 | likely technical | DNA | repeat | $\geq$96.5% (2 cross-study sequences, at most 1 mismatch) | $\geq$93.5% (2 cross-study sequences, at most 1 mismatch) | SRP610281 (Ho Chi Minh City), SRP728981 | weights: positive 2, negative 0 | SRP610281: 1 model; SRP728981: 1 model |

| Repeat type | Disease | Sequence | Gene of the sequence | Studies | Different labs | Models | Interest | DNA or RNA | Reading | BLAST identity | BLAST coverage | Studies (site) | Direction | Models per study |
|---|---|---|---|---|---|---|---|---|---|---|---|---|---|---|
| Simple repeat | Pancreatic cancer | GAAGGAAGGAAGGAAGGAAGGAAGGAAGGAA | none | 2 | 2 | 2 | likely technical | DNA and RNA (1 DNA, 1 RNA studies) | repeat | ≥96.5% (2 cross-study sequences, at most 1 mismatch) | ≥93.5% (2 cross-study sequences, at most 1 mismatch) | SRP080977 (UChicago/Northwestern), SRP519537 | weights: positive 0, negative 2 | SRP080977: 1 model; SRP519537: 1 model |
| Alu repeat | Colorectal cancer | CTCACTGCAACCTCCACCTCCCAGGTTCAAG | LUZP2, SLC35E2B | 2 | 2 | 4 | likely technical | DNA | repeat | 100% (2 of 4 seq. BLASTed; 2 cross-study sequences, at most 1 mismatch) | 100% (2 of 4 seq. BLASTed; 2 cross-study sequences, at most 1 mismatch) | SRP375150 (UChicago/Northwestern), SRP433251 (UChicago/Northwestern) | higher in cases 1, higher in controls 1; weights: positive 2, negative 0 | SRP375150: 1 model; SRP433251: 3 models |
| Alu repeat | Breast cancer | CCTCGGCCTCCCAAAGTGCTGGGATTACAGG | none | 2 | 2 | 3 | likely technical | DNA | repeat | ≥96.5% (3 cross-study sequences, at most 1 mismatch) | ≥93.5% (3 cross-study sequences, at most 1 mismatch) | PRJNA494975, SRP375150 (UChicago/Northwestern) | weights: positive 2, negative 1 | PRJNA494975: 2 models; SRP375150: 1 model |
| Alu repeat | Colorectal cancer | ACCTTGGCCTCCCAAAGTGCTGGGATTACAG | PNPT1 | 2 | 2 | 3 | likely technical | DNA | repeat | 100% (2 of 4 seq. BLASTed; 2 cross-study sequences, at most 1 mismatch) | 100% (2 of 4 seq. BLASTed; 2 cross-study sequences, at most 1 mismatch) | SRP375150 (UChicago/Northwestern), SRP566788 (UChicago/Northwestern) | higher in cases 0, higher in controls 1; weights: positive 3, negative 0 | SRP375150: 1 model; SRP566788: 2 models |
| Alu repeat | Colorectal cancer | GCCTCGGCCTCCCAAAGTGCTGGGATTACAG | none | 2 | 2 | 3 | likely technical | DNA | repeat | ≥96.5% (3 cross-study sequences, at most 1 mismatch) | ≥93.5% (3 cross-study sequences, at most 1 mismatch) | SRP566788 (UChicago/Northwestern), SRP736589 (Ho Chi Minh City) | weights: positive 2, negative 1 | SRP566788: 2 models; SRP736589: 1 model |
| Alu repeat | Liver cancer | CTCCCAAAGTGCTGGGATTACAGGTGTGAGC | none | 2 | 2 | 3 | likely technical | DNA | repeat | ≥96.5% (3 cross-study sequences, at most 1 mismatch) | ≥93.5% (3 cross-study sequences, at most 1 mismatch) | SRP074577 (Stanford), SRP080977 (UChicago/Northwestern) | weights: positive 1, negative 2 | SRP074577: 1 model; SRP080977: 2 models |
| Alu repeat | Colorectal cancer | GGCCTCCCAAAGTGCTGGGATTACAGGCGTG | CSF2RA | 2 | 2 | 2 | likely technical | DNA | repeat | ≥96.5% (2 cross-study sequences, at most 1 mismatch) | ≥93.5% (2 cross-study sequences, at most 1 mismatch) | SRP375150 (UChicago/Northwestern), SRP433251 (UChicago/Northwestern) | weights: positive 1, negative 1 | SRP375150: 1 model; SRP433251: 1 model |
| Alu repeat | Colorectal cancer | TGGCTCACGCCTGTAATCCCAGCACTTTGGG | none | 2 | 2 | 2 | likely technical | DNA | repeat | ≥96.5% (2 cross-study sequences, at most 1 mismatch) | ≥93.5% (2 cross-study sequences, at most 1 mismatch) | SRP433251 (UChicago/Northwestern), SRP736589 (Ho Chi Minh City) | weights: positive 2, negative 0 | SRP433251: 1 model; SRP736589: 1 model |
| Alu repeat | Colorectal cancer | CTCCCAAAGTGCTGGGATTACAGGCATGAGC | none | 2 | 1 | 3 | likely technical | DNA | repeat | ≥96.5% (3 cross-study sequences, at most 1 mismatch) | ≥93.5% (3 cross-study sequences, at most 1 mismatch) | SRP080977 (UChicago/Northwestern), SRP566788 (UChicago/Northwestern) | weights: positive 2, negative 1 | SRP080977: 1 model; SRP566788: 2 models |

| Repeat type | Disease | Sequence | Gene of the sequence | Studies | Different labs | Models | Interest | DNA or RNA | Reading | BLAST identity | BLAST coverage | Studies (site) | Direction | Models per study |
|---|---|---|---|---|---|---|---|---|---|---|---|---|---|---|
| Satellite (centromeric) repeat | Liver cancer | TTCCATTCAA TTCCATTCCA TTCAATTCCAT | none | 2 | 2 | 5 | likely technical | DNA | repeat | ≥96.5% (5 cross-study sequences, at most 1 mismatch) | ≥93.5% (5 cross-study sequences, at most 1 mismatch) | SRP074577 (Stanford), SRP690785 | weights: positive 4, negative 1 | SRP074577: 2 models; SRP690785: 3 models |
| Satellite (centromeric) repeat | Liver cancer | TCCATTCAAT TCCATTCCAT TCAATTCCATT | none | 2 | 2 | 4 | likely technical | DNA | repeat | ≥96.5% (4 cross-study sequences, at most 1 mismatch) | ≥93.5% (4 cross-study sequences, at most 1 mismatch) | SRP074577 (Stanford), SRP690785 | weights: positive 3, negative 1 | SRP074577: 2 models; SRP690785: 2 models |
| Satellite (centromeric) repeat | Liver cancer | CCATTCCATT CAATTCCATT CCATTCAATTC | none | 2 | 2 | 4 | likely technical | DNA | repeat | ≥96.5% (4 cross-study sequences, at most 1 mismatch) | ≥93.5% (4 cross-study sequences, at most 1 mismatch) | SRP074577 (Stanford), SRP690785 | weights: positive 4, negative 0 | SRP074577: 2 models; SRP690785: 2 models |
| Satellite (centromeric) repeat | Colorectal cancer | TGGAATGGAA TGGAATGGAA TGGAATGGAAT | PCSK5 | 2 | 2 | 3 | likely technical | DNA | repeat | ≥96.5% (3 cross-study sequences, at most 1 mismatch) | ≥93.5% (3 cross-study sequences, at most 1 mismatch) | SRP566788 (UChicago/Northwestern), SRP736589 (Ho Chi Minh City) | weights: positive 2, negative 1 | SRP566788: 1 model; SRP736589: 2 models |
| Satellite (centromeric) repeat | Liver cancer | TTCCAGTGCA TTCCATTCCA GTCTCTTCAGT | none | 2 | 2 | 3 | likely technical | DNA | repeat | 100% (1 of 4 seq. BLASTed; 3 cross-study sequences, at most 1 mismatch) | 100% (1 of 4 seq. BLASTed; 3 cross-study sequences, at most 1 mismatch) | SRP080977 (UChicago/Northwestern), SRP690785 | weights: positive 4, negative 0 | SRP080977: 1 model; SRP690785: 2 models |
| Satellite (centromeric) repeat | Liver cancer | CATTGCATTC GAGTGCATTC CATTCCGTGGC | none | 2 | 2 | 3 | likely technical | DNA | repeat | ≥96.5% (3 cross-study sequences, at most 1 mismatch) | ≥93.5% (3 cross-study sequences, at most 1 mismatch) | SRP074577 (Stanford), SRP690785 | weights: positive 2, negative 1 | SRP074577: 2 models; SRP690785: 1 model |
| Satellite (centromeric) repeat | Liver cancer | ATTCCATTTG AGTCAATTCC ATTCCATTCCA | none | 2 | 2 | 3 | likely technical | DNA | repeat | ≥96.5% (3 cross-study sequences, at most 1 mismatch) | ≥93.5% (3 cross-study sequences, at most 1 mismatch) | SRP074577 (Stanford), SRP690785 | weights: positive 1, negative 2 | SRP074577: 1 model; SRP690785: 2 models |
| Satellite (centromeric) repeat | Breast cancer | ATTCCATTCC ATTCCATTCC ATTCCATTCCA | PCSK5 | 2 | 2 | 2 | likely technical | DNA | repeat | ≥96.5% (2 cross-study sequences, at most 1 mismatch) | ≥93.5% (2 cross-study sequences, at most 1 mismatch) | PRJNA494975, SRP302308 | weights: positive 0, negative 2 | PRJNA494975: 1 model; SRP302308: 1 model |
| Satellite (centromeric) repeat | Breast cancer | TCCATTCCAT TCCATTCCAT TCCATTCCATT | PCSK5 | 2 | 2 | 2 | likely technical | DNA | repeat | ≥96.5% (2 cross-study sequences, at most 1 mismatch) | ≥93.5% (2 cross-study sequences, at most 1 mismatch) | SRP302308, SRP420167 (Ho Chi Minh City) | weights: positive 1, negative 1 | SRP302308: 1 model; SRP420167: 1 model |
| Satellite (centromeric) repeat | Liver cancer | GGAATGGAAT CGAATGGAAT GGAAGTGAATA | none | 2 | 2 | 2 | likely technical | DNA | repeat | 100% (2 of 3 seq. BLASTed; 1 cross-study sequences, at most 1 mismatch) | 100% (2 of 3 seq. BLASTed; 1 cross-study sequences, at most 1 mismatch) | SRP074577 (Stanford), SRP690785 | weights: positive 3, negative 0 | SRP074577: 1 model; SRP690785: 1 model |

| Repeat type | Disease | Sequence | Gene of the sequence | Studies | Different labs | Models | Interest | DNA or RNA | Reading | BLAST identity | BLAST coverage | Studies (site) | Direction | Models per study |
|---|---|---|---|---|---|---|---|---|---|---|---|---|---|---|
| Satellite (centromeric) repeat | Liver cancer | GGACTGGAAT<br>GGAATGGACT<br>CGAACAGAGT<br>G | none | 2 | 2 | 2 | likely technical | DNA | repeat | $\geq$96.5% (2 cross-study sequences, at most 1 mismatch) | $\geq$93.5% (2 cross-study sequences, at most 1 mismatch) | SRP074577 (Stanford), SRP690785 | weights: positive 1, negative 1 | SRP074577: 1 model; SRP690785: 1 model |
| Satellite (centromeric) repeat | Liver cancer | CCCATTCCAT<br>TCAATTCCAT<br>TCCATTCAATT | none | 2 | 2 | 2 | likely technical | DNA | repeat | $\geq$96.5% (2 cross-study sequences, at most 1 mismatch) | $\geq$93.5% (2 cross-study sequences, at most 1 mismatch) | SRP074577 (Stanford), SRP690785 | weights: positive 2, negative 0 | SRP074577: 1 model; SRP690785: 1 model |
| Satellite (centromeric) repeat | Liver cancer | ATTCCATTCA<br>ATTCCATTCC<br>ATTCAATTCCA | none | 2 | 2 | 2 | likely technical | DNA | repeat | $\geq$96.5% (2 cross-study sequences, at most 1 mismatch) | $\geq$93.5% (2 cross-study sequences, at most 1 mismatch) | SRP074577 (Stanford), SRP690785 | weights: positive 1, negative 1 | SRP074577: 1 model; SRP690785: 1 model |

**Supplementary Table S4.** Genes where sequences used by P2G models map in 2 or more studies of the same disease. 308 gene rows. The 106 mitochondrial rows are left out: MT- genes and the nuclear MT pseudogenes MTATP6P1, MTND4P12 and MTCO1P12. PCBD2, a nuclear gene, is kept. A gene can appear once for each disease. Counts of studies, different labs and models are over all P2G models with saved sequences (the top 10 sequences of each model plus the cross-study sequence sets). Interest: most interesting = a named gene or non-coding RNA chosen by models of 2 or more different labs whose weights all have the same sign, and not a housekeeping, platelet or blood-cell transcript or a multi-copy gene family; interesting = the same with mixed or unknown direction, a hand-written note, or a housekeeping, platelet or blood-cell gene; candidate, same lab only = a candidate gene, but every study comes from one lab; likely technical = mitochondrial, blood-cell, sex-chromosome or X-inactivation RNA, repeat, large-gene, small-RNA or person-to-person features; not annotated = gene with an Ensembl ID only, no gene name (23 rows). BLAST identity and coverage as in Table S3. Direction: the number of models with the gene higher in cases or in controls; where only the model weight is recorded, the number of positive and negative weights. Models per study: how many models in each study use this gene.

| Disease | Gene | How the gene was named | Studies | Different labs | Models | Interest | DNA or RNA | Reading | BLAST identity | BLAST coverage | Studies (site) | Direction | Models per study |
|---|---|---|---|---|---|---|---|---|---|---|---|---|---|
| Colorectal cancer | CSF2RA | named by local BLAST | 7 | 5 | 15 | likely technical | DNA and RNA (6 DNA, 1 RNA studies) | sex chromosome | ≥96.5% (27 cross-study sequences, at most 1 mismatch) | ≥93.5% (27 cross-study sequences, at most 1 mismatch) | SRP080977 (UChicago/Northwestern), SRP319399 (Tsinghua), SRP375150 (UChicago/Northwestern), SRP432064, SRP433251 (UChicago/Northwestern), SRP566788 (UChicago/Northwestern), SRP736589 (Ho Chi Minh City) | weights: positive 12, negative 15 | SRP080977: 1 model; SRP319399: 1 model; SRP375150: 3 models; SRP432064: 1 model; SRP433251: 3 models; SRP566788: 3 models |
| Several cancers pooled vs controls | PCSK5 | named by local BLAST | 5 | 4 | 10 | likely technical | DNA and RNA (3 DNA, 2 RNA studies) | large gene | ≥96.5% (14 cross-study sequences, at most 1 mismatch) | ≥93.5% (14 cross-study sequences, at most 1 mismatch) | GSE196038 (UCLA), SRP080977 (UChicago/Northwestern), SRP341621 (UChicago/Northwestern), SRP343186 (Tsinghua), SRP432064 | weights: positive 9, negative 5 | GSE196038: 3 models; SRP080977: 1 model; SRP341621: 4 models; SRP343186: 1 model; SRP432064: 1 model |

| Disease | Gene | How the gene was named | Studies | Different labs | Models | Interest | DNA or RNA | Reading | BLAST identity | BLAST coverage | Studies (site) | Direction | Models per study |
|---|---|---|---|---|---|---|---|---|---|---|---|---|---|
| Several cancers pooled vs controls | CSF2RA | named by local BLAST | 5 | 4 | 9 | likely technical | DNA and RNA (3 DNA, 2 RNA studies) | sex chromosome | ≥96.5% (18 cross-study sequences, at most 1 mismatch) | ≥93.5% (18 cross-study sequences, at most 1 mismatch) | SRP080977 (UChicago/Northwestern), SRP319399 (Tsinghua), SRP343186 (Tsinghua), SRP375150 (UChicago/Northwestern), SRP432064 | weights: positive 9, negative 9 | SRP080977: 1 model; SRP319399: 1 model; SRP343186: 3 models; SRP375150: 1 model; SRP432064: 3 models |
| Colorectal cancer | TTTY10 | named by local BLAST | 5 | 3 | 15 | likely technical | DNA | sex chromosome | ≥96.5% (28 cross-study sequences, at most 1 mismatch) | ≥93.5% (28 cross-study sequences, at most 1 mismatch) | SRP080977 (UChicago/Northwestern), SRP375150 (UChicago/Northwestern), SRP433251 (UChicago/Northwestern), SRP566788 (UChicago/Northwestern), SRP736589 (Ho Chi Minh City) | weights: positive 11, negative 17 | SRP080977: 2 models; SRP375150: 2 models; SRP433251: 3 models; SRP566788: 5 models |
| Colorectal cancer | PABIR3 | named by local BLAST | 5 | 3 | 14 | likely technical | DNA | sex chromosome | ≥96.5% (21 cross-study sequences, at most 1 mismatch) | ≥93.5% (21 cross-study sequences, at most 1 mismatch) | SRP080977 (UChicago/Northwestern), SRP432064, SRP433251 (UChicago/Northwestern), SRP566788 (UChicago/Northwestern), SRP736589 (Ho Chi Minh City) | weights: positive 11, negative 10 | SRP080977: 1 model; SRP432064: 1 model; SRP433251: 2 models; SRP566788: 8 models |
| Colorectal cancer | PCSK5 | named by local BLAST | 5 | 3 | 11 | likely technical | DNA | large gene | ≥96.5% (18 cross-study sequences, at most 1 mismatch; 1 placed by aligner, no BLAST) | ≥93.5% (18 cross-study sequences, at most 1 mismatch; 1 placed by aligner, no BLAST) | SRP341621 (UChicago/Northwestern), SRP432064, SRP433251 (UChicago/Northwestern), SRP566788 (UChicago/Northwestern), SRP736589 (Ho Chi Minh City) | higher in cases 1, higher in controls 0; weights: positive 15, negative 3 | SRP341621: 1 model; SRP432064: 3 models; SRP433251: 1 model; SRP566788: 1 model; SRP736589: 5 models |

| Disease | Gene | How the gene was named | Studies | Different labs | Models | Interest | DNA or RNA | Reading | BLAST identity | BLAST coverage | Studies (site) | Direction | Models per study |
|---|---|---|---|---|---|---|---|---|---|---|---|---|---|
| Colorectal cancer | ENSG00000278996 | named by local BLAST | 5 | 2 | 6 | not annotated | DNA and RNA (4 DNA, 1 RNA studies) | unnamed | ≥96.5% (5 cross-study sequences, at most 1 mismatch; 2 placed by aligner, no BLAST) | ≥93.5% (5 cross-study sequences, at most 1 mismatch; 2 placed by aligner, no BLAST) | SRP080977 (UChicago/Northwestern), SRP433251 (UChicago/Northwestern), SRP502369 (UChicago/Northwestern), SRP566788 (UChicago/Northwestern), SRP736589 (Ho Chi Minh City) | higher in cases 0, higher in controls 2; weights: positive 1, negative 4 | SRP080977: 1 model; SRP433251: 1 model; SRP502369: 2 models; SRP566788: 1 model; SRP736589: 1 model |
| Liver cancer | PABIR3 | named by local BLAST | 4 | 4 | 9 | likely technical | DNA and RNA (3 DNA, 1 RNA studies) | sex chromosome | ≥96.5% (14 cross-study sequences, at most 1 mismatch) | ≥93.5% (14 cross-study sequences, at most 1 mismatch) | SRP074577 (Stanford), SRP080977 (UChicago/Northwestern), SRP319399 (Tsinghua), SRP690785 | weights: positive 8, negative 6 | SRP074577: 3 models; SRP080977: 2 models; SRP319399: 3 models; SRP690785: 1 model |
| Breast cancer | CSF2RA | named by local BLAST | 4 | 4 | 8 | likely technical | DNA | sex chromosome | ≥96.5% (15 cross-study sequences, at most 1 mismatch) | ≥93.5% (15 cross-study sequences, at most 1 mismatch) | PRJNA494975, SRP302308, SRP375150 (UChicago/Northwestern), SRP420167 (Ho Chi Minh City) | weights: positive 8, negative 7 | PRJNA494975: 1 model; SRP302308: 1 model; SRP375150: 3 models; SRP420167: 3 models |
| Colorectal cancer | HELLPAR | named by local BLAST | 4 | 4 | 6 | interesting | DNA and RNA (3 DNA, 1 RNA studies) | named gene | ≥96.5% (7 cross-study sequences, at most 1 mismatch) | ≥93.5% (7 cross-study sequences, at most 1 mismatch) | SRP319399 (Tsinghua), SRP432064, SRP433251 (UChicago/Northwestern), SRP736589 (Ho Chi Minh City) | weights: positive 5, negative 2 | SRP319399: 1 model; SRP432064: 3 models; SRP433251: 1 model; SRP736589: 1 model |
| Colorectal cancer | LINC00632 | named by local BLAST | 4 | 3 | 11 | likely technical | DNA | sex chromosome | ≥96.5% (12 cross-study sequences, at most 1 mismatch) | ≥93.5% (12 cross-study sequences, at most 1 mismatch) | SRP432064, SRP433251 (UChicago/Northwestern), SRP566788 (UChicago/Northwestern), SRP736589 (Ho Chi Minh City) | weights: positive 3, negative 9 | SRP432064: 2 models; SRP433251: 1 model; SRP566788: 4 models; SRP736589: 4 models |

| Disease | Gene | How the gene was named | Studies | Different labs | Models | Interest | DNA or RNA | Reading | BLAST identity | BLAST coverage | Studies (site) | Direction | Models per study |
|---|---|---|---|---|---|---|---|---|---|---|---|---|---|
| Colorectal cancer | ENSG00000287238 | named by local BLAST | 4 | 3 | 10 | not annotated | DNA | unnamed | ≥96.5% (17 cross-study sequences, at most 1 mismatch) | ≥93.5% (17 cross-study sequences, at most 1 mismatch) | SRP080977 (UChicago/Northwestern), SRP375150 (UChicago/Northwestern), SRP566788 (UChicago/Northwestern), SRP736589 (Ho Chi Minh City) | weights: positive 7, negative 10 | SRP080977: 1 model; SRP375150: 2 models; SRP566788: 6 models; SRP736589: 1 model |
| Preeclampsia and pregnancy complications | PCSK5 | named by local BLAST | 4 | 3 | 10 | likely technical | DNA and RNA (2 DNA, 2 RNA studies) | large gene | ≥96.5% (16 cross-study sequences, at most 1 mismatch) | ≥93.5% (16 cross-study sequences, at most 1 mismatch) | SRP267167 (Amsterdam UMC), SRP271639 (UCLA), SRP271730 (UCLA), SRP546783 (Ghent) | weights: positive 3, negative 13 | SRP267167: 3 models; SRP271639: 1 model; SRP271730: 2 models; SRP546783: 4 models |
| Colorectal cancer | HBB | named by local BLAST | 4 | 3 | 7 | likely technical | DNA and RNA (1 DNA, 3 RNA studies) | blood cells | ≥96.5% (8 cross-study sequences, at most 1 mismatch) | ≥93.5% (8 cross-study sequences, at most 1 mismatch) | PRJNA529690, SRP319399 (Tsinghua), SRP404515 (Tsinghua), SRP618157 | weights: positive 8, negative 0 | PRJNA529690: 1 model; SRP319399: 1 model; SRP404515: 3 models; SRP618157: 2 models |
| Several cancers pooled vs controls | TTTY10 | named by local BLAST | 4 | 3 | 6 | likely technical | DNA and RNA (2 DNA, 2 RNA studies) | sex chromosome | ≥96.5% (7 cross-study sequences, at most 1 mismatch) | ≥93.5% (7 cross-study sequences, at most 1 mismatch) | SRP319399 (Tsinghua), SRP343186 (Tsinghua), SRP375150 (UChicago/Northwestern), SRP432064 | weights: positive 3, negative 4 | SRP319399: 1 model; SRP343186: 2 models; SRP375150: 1 model; SRP432064: 2 models |
| Colorectal cancer | LINC00458 | named by local BLAST | 4 | 3 | 6 | most interesting | DNA | non-coding | ≥96.5% (7 cross-study sequences, at most 1 mismatch) | ≥93.5% (7 cross-study sequences, at most 1 mismatch) | SRP080977 (UChicago/Northwestern), SRP375150 (UChicago/Northwestern), SRP566788 (UChicago/Northwestern), SRP736589 (Ho Chi Minh City) | weights: positive 0, negative 7 | SRP080977: 1 model; SRP375150: 1 model; SRP566788: 2 models; SRP736589: 2 models |
| Several cancers pooled vs controls | HBA1 | named by local BLAST | 4 | 2 | 7 | likely technical | RNA | blood cells | ≥96.5% (8 cross-study sequences, at most 1 mismatch) | ≥93.5% (8 cross-study sequences, at most 1 mismatch) | GSE196038 (UCLA), SRP319399 (Tsinghua), SRP343186 (Tsinghua), SRP404515 (Tsinghua) | weights: positive 6, negative 2 | GSE196038: 1 model; SRP319399: 2 models; SRP343186: 3 models; SRP404515: 1 model |

| Disease | Gene | How the gene was named | Studies | Different labs | Models | Interest | DNA or RNA | Reading | BLAST identity | BLAST coverage | Studies (site) | Direction | Models per study |
|---|---|---|---|---|---|---|---|---|---|---|---|---|---|
| Several cancers pooled vs controls | PPBP | named by local BLAST | 4 | 2 | 6 | likely technical | RNA | blood cells | 100% (1 of 8 seq. BLASTed; 7 cross-study sequences, at most 1 mismatch) | 100% (1 of 8 seq. BLASTed; 7 cross-study sequences, at most 1 mismatch) | GSE196038 (UCLA), SRP319399 (Tsinghua), SRP343186 (Tsinghua), SRP404515 (Tsinghua) | weights: positive 3, negative 5 | GSE196038: 1 model; SRP319399: 1 model; SRP343186: 2 models; SRP404515: 2 models |
| Gastric cancer | PABIR3 | named by local BLAST | 3 | 3 | 9 | likely technical | DNA | sex chromosome | ≥96.5% (19 cross-study sequences, at most 1 mismatch) | ≥93.5% (19 cross-study sequences, at most 1 mismatch) | SRP080977 (UChicago/Northwestern), SRP468146, SRP728981 | weights: positive 8, negative 11 | SRP080977: 2 models; SRP468146: 4 models; SRP728981: 3 models |
| Breast cancer | PCSK5 | named by local BLAST | 3 | 3 | 8 | likely technical | DNA | large gene | ≥96.5% (28 cross-study sequences, at most 1 mismatch) | ≥93.5% (28 cross-study sequences, at most 1 mismatch) | PRJNA494975, SRP302308, SRP420167 (Ho Chi Minh City) | weights: positive 19, negative 9 | PRJNA494975: 4 models; SRP302308: 1 model; SRP420167: 3 models |
| Several cancers pooled vs controls | LRRK1 | named by local BLAST | 3 | 3 | 7 | interesting | DNA and RNA (2 DNA, 1 RNA studies) | named gene | ≥96.5% (9 cross-study sequences, at most 1 mismatch) | ≥93.5% (9 cross-study sequences, at most 1 mismatch) | SRP080977 (UChicago/Northwestern), SRP343186 (Tsinghua), SRP375150 (UChicago/Northwestern) | weights: positive 4, negative 5 | SRP080977: 1 model; SRP343186: 3 models; SRP375150: 3 models |
| Colorectal cancer | MIR663AHG | named by local BLAST | 3 | 3 | 7 | most interesting | DNA | named gene | ≥96.5% (8 cross-study sequences, at most 1 mismatch) | ≥93.5% (8 cross-study sequences, at most 1 mismatch) | SRP432064, SRP566788 (UChicago/Northwestern), SRP736589 (Ho Chi Minh City) | weights: positive 0, negative 8 | SRP432064: 1 model; SRP566788: 3 models; SRP736589: 3 models |
| Lung cancer | ENSG00000225840 | named by local BLAST | 3 | 3 | 7 | not annotated | DNA and RNA (1 DNA, 2 RNA studies) | unnamed | ≥96.5% (12 cross-study sequences, at most 1 mismatch) | ≥93.5% (12 cross-study sequences, at most 1 mismatch) | SRP093349 (Amsterdam UMC), SRP319399 (Tsinghua), SRP432064 | weights: positive 4, negative 8 | SRP093349: 1 model; SRP319399: 2 models; SRP432064: 4 models |
| Colorectal cancer | ENSG00000283907 | named by local BLAST | 3 | 3 | 6 | not annotated | DNA and RNA (2 DNA, 1 RNA studies) | unnamed | ≥96.5% (11 cross-study sequences, at most 1 mismatch) | ≥93.5% (11 cross-study sequences, at most 1 mismatch) | SRP319399 (Tsinghua), SRP566788 (UChicago/Northwestern), SRP736589 (Ho Chi Minh City) | weights: positive 0, negative 11 | SRP319399: 3 models; SRP566788: 1 model; SRP736589: 2 models |
| Several cancers pooled vs controls | PABIR3 | named by local BLAST | 3 | 3 | 5 | likely technical | DNA and RNA (2 DNA, 1 RNA studies) | sex chromosome | ≥96.5% (6 cross-study sequences, at most 1 mismatch) | ≥93.5% (6 cross-study sequences, at most 1 mismatch) | SRP080977 (UChicago/Northwestern), SRP319399 (Tsinghua), SRP375150 (UChicago/Northwestern) | weights: positive 3, negative 3 | SRP080977: 2 models; SRP319399: 1 model; SRP375150: 2 models |

| Disease | Gene | How the gene was named | Studies | Different labs | Models | Interest | DNA or RNA | Reading | BLAST identity | BLAST coverage | Studies (site) | Direction | Models per study |
|---|---|---|---|---|---|---|---|---|---|---|---|---|---|
| Colorectal cancer | LRRK1 | named by local BLAST | 3 | 3 | 5 | interesting | DNA | named gene | ≥96.5% (6 cross-study sequences, at most 1 mismatch) | ≥93.5% (6 cross-study sequences, at most 1 mismatch) | SRP080977 (UChicago/Northwestern), SRP375150 (UChicago/Northwestern), SRP736589 (Ho Chi Minh City) | weights: positive 2, negative 4 | SRP080977: 1 model; SRP375150: 3 models; SRP736589: 1 model |
| Preeclampsia and pregnancy complications | HBB | named by local BLAST | 3 | 3 | 5 | likely technical | RNA | blood cells | 100% (1 of 7 seq. BLASTed; 6 cross-study sequences, at most 1 mismatch) | 94.9% (1 of 7 seq. BLASTed; 6 cross-study sequences, at most 1 mismatch) | PRJNA792450 (Stanford), SRP267167 (Amsterdam UMC), SRP271730 (UCLA) | weights: positive 1, negative 6 | PRJNA792450: 1 model; SRP267167: 1 model; SRP271730: 3 models |
| Liver cancer | ENSG00000225840 | named by local BLAST | 3 | 3 | 4 | not annotated | DNA and RNA (2 DNA, 1 RNA studies) | unnamed | ≥96.5% (4 cross-study sequences, at most 1 mismatch) | ≥93.5% (4 cross-study sequences, at most 1 mismatch) | SRP074577 (Stanford), SRP080977 (UChicago/Northwestern), SRP319399 (Tsinghua) | weights: positive 0, negative 4 | SRP074577: 1 model; SRP080977: 2 models; SRP319399: 1 model |
| Lung cancer | CSF2RA | named by local BLAST | 3 | 3 | 4 | likely technical | DNA and RNA (2 DNA, 1 RNA studies) | sex chromosome | ≥96.5% (5 cross-study sequences, at most 1 mismatch) | ≥93.5% (5 cross-study sequences, at most 1 mismatch) | SRP093349 (Amsterdam UMC), SRP375150 (UChicago/Northwestern), SRP432064 | weights: positive 2, negative 3 | SRP093349: 1 model; SRP375150: 1 model; SRP432064: 2 models |
| Breast cancer | PLS3 | named by local BLAST | 3 | 3 | 3 | likely technical | DNA | sex chromosome | ≥96.5% (3 cross-study sequences, at most 1 mismatch) | ≥93.5% (3 cross-study sequences, at most 1 mismatch) | SRP302308, SRP375150 (UChicago/Northwestern), SRP420167 (Ho Chi Minh City) | weights: positive 2, negative 1 | SRP302308: 1 model; SRP375150: 1 model; SRP420167: 1 model |
| Colorectal cancer | RPS20 | named by local BLAST | 3 | 3 | 3 | likely technical | DNA and RNA (1 DNA, 2 RNA studies) | blood cells | 100% (1 of 4 seq. BLASTed; 3 cross-study sequences, at most 1 mismatch) | 100% (1 of 4 seq. BLASTed; 3 cross-study sequences, at most 1 mismatch) | PRJNA529690, SRP404515 (Tsinghua), SRP618157 | weights: positive 1, negative 3 | PRJNA529690: 1 model; SRP404515: 1 model; SRP618157: 1 model |
| Preeclampsia and pregnancy complications | SLCO5A1 | intron | 3 | 3 | 3 | interesting | RNA | see text | 100% (3 of 3 seq. BLASTed) | 92.3% to 100% (3 of 3 seq. BLASTed) | PRJNA792450 (Stanford), SRP267167 (Amsterdam UMC), SRP271730 (UCLA) | weights: positive 1, negative 2 | PRJNA792450: 1 model; SRP267167: 1 model; SRP271730: 1 model |
| Gastric cancer | HELLPAR | named by local BLAST | 3 | 3 | 3 | interesting | DNA | named gene | ≥96.5% (4 cross-study sequences, at most 1 mismatch) | ≥93.5% (4 cross-study sequences, at most 1 mismatch) | SRP080977 (UChicago/Northwestern), SRP468146, SRP728981 | weights: positive 2, negative 2 | SRP080977: 1 model; SRP468146: 1 model; SRP728981: 1 model |
| Lung cancer | B2M | named by local BLAST | 3 | 2 | 9 | likely technical | RNA | blood cells | 100% (4 of 23 seq. BLASTed; 19 cross-study sequences, at most 1 mismatch) | 94.9% to 97.4% (4 of 23 seq. BLASTed; 19 cross-study sequences, at most 1 mismatch) | SRP093349 (Amsterdam UMC), SRP319399 (Tsinghua), SRP404515 (Tsinghua) | weights: positive 18, negative 5 | SRP093349: 3 models; SRP319399: 4 models; SRP404515: 2 models |

| Disease | Gene | How the gene was named | Studies | Different labs | Models | Interest | DNA or RNA | Reading | BLAST identity | BLAST coverage | Studies (site) | Direction | Models per study |
|---|---|---|---|---|---|---|---|---|---|---|---|---|---|
| Lung cancer | CAVIN2 | named by local BLAST | 3 | 2 | 8 | interesting | RNA | see text | 100% (1 of 14 seq. BLASTed; 13 cross-study sequences, at most 1 mismatch) | 100% (1 of 14 seq. BLASTed; 13 cross-study sequences, at most 1 mismatch) | SRP093349 (Amsterdam UMC), SRP319399 (Tsinghua), SRP404515 (Tsinghua) | weights: positive 10, negative 4 | SRP093349: 1 model; SRP319399: 2 models; SRP404515: 5 models |
| Colorectal cancer | NRGN | named by local BLAST | 3 | 2 | 7 | likely technical | RNA | blood cells | $\geq$96.5% (8 cross-study sequences, at most 1 mismatch) | $\geq$93.5% (8 cross-study sequences, at most 1 mismatch) | SRP319399 (Tsinghua), SRP404515 (Tsinghua), SRP618157 | weights: positive 6, negative 2 | SRP319399: 1 model; SRP404515: 4 models; SRP618157: 2 models |
| Lung cancer | TMSB4X | named by local BLAST | 3 | 2 | 7 | likely technical | RNA | blood cells | $\geq$96.5% (12 cross-study sequences, at most 1 mismatch) | $\geq$93.5% (12 cross-study sequences, at most 1 mismatch) | SRP093349 (Amsterdam UMC), SRP319399 (Tsinghua), SRP404515 (Tsinghua) | weights: positive 2, negative 10 | SRP093349: 3 models; SRP319399: 3 models; SRP404515: 1 model |
| Several cancers pooled vs controls | TMSB4X | named by local BLAST | 3 | 2 | 6 | likely technical | RNA | blood cells | 100% (1 of 8 seq. BLASTed; 7 cross-study sequences, at most 1 mismatch) | 100% (1 of 8 seq. BLASTed; 7 cross-study sequences, at most 1 mismatch) | GSE196038 (UCLA), SRP343186 (Tsinghua), SRP404515 (Tsinghua) | weights: positive 3, negative 5 | GSE196038: 1 model; SRP343186: 4 models; SRP404515: 1 model |
| Several cancers pooled vs controls | ENSG00000283907 | named by local BLAST | 3 | 2 | 6 | not annotated | RNA | unnamed | $\geq$96.5% (7 cross-study sequences, at most 1 mismatch) | $\geq$93.5% (7 cross-study sequences, at most 1 mismatch) | GSE196038 (UCLA), SRP319399 (Tsinghua), SRP343186 (Tsinghua) | weights: positive 4, negative 3 | GSE196038: 3 models; SRP319399: 1 model; SRP343186: 2 models |
| Colorectal cancer | MYH9 | named by local BLAST | 3 | 2 | 6 | interesting | RNA | see text | 100% (3 of 14 seq. BLASTed; 11 cross-study sequences, at most 1 mismatch) | 56.4% to 100% (3 of 14 seq. BLASTed; 11 cross-study sequences, at most 1 mismatch) | SRP319399 (Tsinghua), SRP404515 (Tsinghua), SRP618157 | weights: positive 6, negative 8 | SRP319399: 3 models; SRP404515: 2 models; SRP618157: 1 model |
| Lung cancer | MAP3K7CL | named by local BLAST | 3 | 2 | 6 | interesting | RNA | see text | 97.4% to 100% (2 of 9 seq. BLASTed; 7 cross-study sequences, at most 1 mismatch) | 100% (2 of 9 seq. BLASTed; 7 cross-study sequences, at most 1 mismatch) | SRP093349 (Amsterdam UMC), SRP319399 (Tsinghua), SRP404515 (Tsinghua) | weights: positive 8, negative 1 | SRP093349: 1 model; SRP319399: 3 models; SRP404515: 2 models |
| Lung cancer | F13A1 | named by local BLAST | 3 | 2 | 6 | interesting | RNA | see text | 98.4% (13 of 33 seq. BLASTed; 20 cross-study sequences, at most 1 mismatch) | 100% (13 of 33 seq. BLASTed; 20 cross-study sequences, at most 1 mismatch) | SRP093349 (Amsterdam UMC), SRP319399 (Tsinghua), SRP404515 (Tsinghua) | weights: positive 32, negative 1 | SRP093349: 1 model; SRP319399: 1 model; SRP404515: 4 models |
| Several cancers pooled vs controls | ENSG00000225840 | named by local BLAST | 3 | 2 | 5 | not annotated | RNA | unnamed | $\geq$96.5% (6 cross-study sequences, at most 1 mismatch) | $\geq$93.5% (6 cross-study sequences, at most 1 mismatch) | GSE196038 (UCLA), SRP319399 (Tsinghua), SRP343186 (Tsinghua) | weights: positive 4, negative 2 | GSE196038: 2 models; SRP319399: 1 model; SRP343186: 2 models |
| Colorectal cancer | RPL13 | named by local BLAST | 3 | 2 | 5 | likely technical | RNA | blood cells | $\geq$96.5% (10 cross-study sequences, at most 1 mismatch) | $\geq$93.5% (10 cross-study sequences, at most 1 mismatch) | SRP319399 (Tsinghua), SRP404515 (Tsinghua), SRP618157 | weights: positive 3, negative 7 | SRP319399: 1 model; SRP404515: 3 models; SRP618157: 1 model |

| Disease | Gene | How the gene was named | Studies | Different labs | Models | Interest | DNA or RNA | Reading | BLAST identity | BLAST coverage | Studies (site) | Direction | Models per study |
|---|---|---|---|---|---|---|---|---|---|---|---|---|---|
| Colorectal cancer | HBA1 | named by local BLAST | 3 | 2 | 5 | likely technical | DNA and RNA (1 DNA, 2 RNA studies) | blood cells | $\geq$96.5% (10 cross-study sequences, at most 1 mismatch) | $\geq$93.5% (10 cross-study sequences, at most 1 mismatch) | PRJNA529690, SRP319399 (Tsinghua), SRP404515 (Tsinghua) | weights: positive 10, negative 0 | PRJNA529690: 1 model; SRP319399: 1 model; SRP404515: 3 models |
| Several cancers pooled vs controls | FTX | named by local BLAST | 3 | 2 | 4 | likely technical | DNA and RNA (1 DNA, 2 RNA studies) | named gene | $\geq$96.5% (5 cross-study sequences, at most 1 mismatch) | $\geq$93.5% (5 cross-study sequences, at most 1 mismatch) | SRP319399 (Tsinghua), SRP343186 (Tsinghua), SRP375150 (UChicago/Northwestern) | weights: positive 3, negative 2 | SRP319399: 1 model; SRP343186: 1 model; SRP375150: 2 models |
| Colorectal cancer | B2M | named by local BLAST | 3 | 2 | 4 | likely technical | DNA and RNA (1 DNA, 2 RNA studies) | blood cells | $\geq$96.5% (11 cross-study sequences, at most 1 mismatch) | $\geq$93.5% (11 cross-study sequences, at most 1 mismatch) | PRJNA529690, SRP319399 (Tsinghua), SRP404515 (Tsinghua) | weights: positive 7, negative 4 | PRJNA529690: 2 models; SRP319399: 1 model; SRP404515: 1 model |
| Liver cancer | MALAT1 | named by local BLAST | 3 | 2 | 4 | interesting | DNA and RNA (1 DNA, 2 RNA studies) | named gene | 100% (1 of 9 seq. BLASTed; 8 cross-study sequences, at most 1 mismatch) | 100% (1 of 9 seq. BLASTed; 8 cross-study sequences, at most 1 mismatch) | SRP123031, SRP239389 (Tsinghua), SRP319399 (Tsinghua) | weights: positive 5, negative 4 | SRP123031: 2 models; SRP239389: 1 model; SRP319399: 1 model |
| Lung cancer | H2AC6 | named by local BLAST | 3 | 2 | 4 | interesting | RNA | see text | 98.4% to 100% (2 of 7 seq. BLASTed; 5 cross-study sequences, at most 1 mismatch) | 100% (2 of 7 seq. BLASTed; 5 cross-study sequences, at most 1 mismatch) | SRP093349 (Amsterdam UMC), SRP319399 (Tsinghua), SRP404515 (Tsinghua) | weights: positive 6, negative 1 | SRP093349: 1 model; SRP319399: 2 models; SRP404515: 1 model |
| Lung cancer | MYH9 | named by local BLAST | 3 | 2 | 4 | interesting | RNA | see text | 100% (1 of 5 seq. BLASTed; 4 cross-study sequences, at most 1 mismatch) | 100% (1 of 5 seq. BLASTed; 4 cross-study sequences, at most 1 mismatch) | SRP093349 (Amsterdam UMC), SRP319399 (Tsinghua), SRP404515 (Tsinghua) | weights: positive 4, negative 1 | SRP093349: 1 model; SRP319399: 1 model; SRP404515: 2 models |
| Lung cancer | PRKAR1A | named by local BLAST | 3 | 2 | 4 | interesting | RNA | named gene | $\geq$96.5% (5 cross-study sequences, at most 1 mismatch) | $\geq$93.5% (5 cross-study sequences, at most 1 mismatch) | SRP093349 (Amsterdam UMC), SRP319399 (Tsinghua), SRP404515 (Tsinghua) | weights: positive 3, negative 2 | SRP093349: 2 models; SRP319399: 1 model; SRP404515: 1 model |
| Colorectal cancer | ANO6 | named by local BLAST | 3 | 2 | 3 | interesting | RNA | named gene | 100% (1 of 4 seq. BLASTed; 3 cross-study sequences, at most 1 mismatch) | 100% (1 of 4 seq. BLASTed; 3 cross-study sequences, at most 1 mismatch) | SRP319399 (Tsinghua), SRP404515 (Tsinghua), SRP618157 | weights: positive 3, negative 1 | SRP319399: 1 model; SRP404515: 1 model; SRP618157: 1 model |
| Colorectal cancer | EEF1A1 | named by local BLAST | 3 | 2 | 3 | likely technical | RNA | blood cells | $\geq$96.5% (4 cross-study sequences, at most 1 mismatch) | $\geq$93.5% (4 cross-study sequences, at most 1 mismatch) | SRP319399 (Tsinghua), SRP404515 (Tsinghua), SRP618157 | weights: positive 4, negative 0 | SRP319399: 1 model; SRP404515: 1 model; SRP618157: 1 model |

| Disease | Gene | How the gene was named | Studies | Different labs | Models | Interest | DNA or RNA | Reading | BLAST identity | BLAST coverage | Studies (site) | Direction | Models per study |
|---|---|---|---|---|---|---|---|---|---|---|---|---|---|
| Colorectal cancer | ZBED1 | named by local BLAST | 3 | 2 | 3 | likely technical | DNA | sex chromosome | ≥96.5% (4 cross-study sequences, at most 1 mismatch) | ≥93.5% (4 cross-study sequences, at most 1 mismatch) | SRP375150 (UChicago/Northwestern), SRP433251 (UChicago/Northwestern), SRP566788 (UChicago/Northwestern) | weights: positive 3, negative 1 | SRP375150: 1 model; SRP433251: 1 model; SRP566788: 1 model |
| Lung cancer | NAP1L1 | named by local BLAST | 3 | 2 | 3 | likely technical | RNA | blood cells | 100% (1 of 5 seq. BLASTed; 4 cross-study sequences, at most 1 mismatch) | 100% (1 of 5 seq. BLASTed; 4 cross-study sequences, at most 1 mismatch) | SRP093349 (Amsterdam UMC), SRP319399 (Tsinghua), SRP404515 (Tsinghua) | weights: positive 3, negative 2 | SRP093349: 1 model; SRP319399: 1 model; SRP404515: 1 model |
| Lung cancer | MBNL1 | named by local BLAST | 3 | 2 | 3 | most interesting | DNA and RNA (1 DNA, 2 RNA studies) | named gene | ≥96.5% (3 cross-study sequences, at most 1 mismatch) | ≥93.5% (3 cross-study sequences, at most 1 mismatch) | SRP319399 (Tsinghua), SRP375150 (UChicago/Northwestern), SRP404515 (Tsinghua) | weights: positive 0, negative 3 | SRP319399: 1 model; SRP375150: 1 model; SRP404515: 1 model |
| Several cancers pooled vs controls | B2M | named by local BLAST | 3 | 1 | 9 | likely technical | RNA | blood cells | ≥96.5% (11 cross-study sequences, at most 1 mismatch) | ≥93.5% (11 cross-study sequences, at most 1 mismatch) | SRP319399 (Tsinghua), SRP343186 (Tsinghua), SRP404515 (Tsinghua) | weights: positive 2, negative 9 | SRP319399: 2 models; SRP343186: 4 models; SRP404515: 3 models |
| Several cancers pooled vs controls | RPLP1 | named by local BLAST | 3 | 1 | 8 | likely technical | RNA | blood cells | 100% (1 of 11 seq. BLASTed; 10 cross-study sequences, at most 1 mismatch) | 100% (1 of 11 seq. BLASTed; 10 cross-study sequences, at most 1 mismatch) | SRP319399 (Tsinghua), SRP343186 (Tsinghua), SRP404515 (Tsinghua) | weights: positive 6, negative 5 | SRP319399: 1 model; SRP343186: 5 models; SRP404515: 2 models |
| Several cancers pooled vs controls | MYL9 | named by local BLAST | 3 | 1 | 6 | candidate, same lab only | RNA | see text | 100% (3 of 11 seq. BLASTed; 8 cross-study sequences, at most 1 mismatch) | 100% (3 of 11 seq. BLASTed; 8 cross-study sequences, at most 1 mismatch) | SRP319399 (Tsinghua), SRP343186 (Tsinghua), SRP404515 (Tsinghua) | weights: positive 6, negative 5 | SRP319399: 2 models; SRP343186: 3 models; SRP404515: 1 model |
| Several cancers pooled vs controls | TPT1 | named by local BLAST | 3 | 1 | 6 | likely technical | RNA | blood cells | ≥96.5% (6 cross-study sequences, at most 1 mismatch) | ≥93.5% (6 cross-study sequences, at most 1 mismatch) | SRP319399 (Tsinghua), SRP343186 (Tsinghua), SRP404515 (Tsinghua) | weights: positive 4, negative 2 | SRP319399: 2 models; SRP343186: 3 models; SRP404515: 1 model |
| Several cancers pooled vs controls | CCL5 | named by local BLAST | 3 | 1 | 6 | likely technical | RNA | blood cells | ≥96.5% (9 cross-study sequences, at most 1 mismatch) | ≥93.5% (9 cross-study sequences, at most 1 mismatch) | SRP319399 (Tsinghua), SRP343186 (Tsinghua), SRP404515 (Tsinghua) | weights: positive 7, negative 2 | SRP319399: 1 model; SRP343186: 1 model; SRP404515: 4 models |

| Disease | Gene | How the gene was named | Studies | Different labs | Models | Interest | DNA or RNA | Reading | BLAST identity | BLAST coverage | Studies (site) | Direction | Models per study |
|---|---|---|---|---|---|---|---|---|---|---|---|---|---|
| Several cancers pooled vs controls | PF4 | named by local BLAST | 3 | 1 | 4 | likely technical | RNA | blood cells | ≥96.5% (6 cross-study sequences, at most 1 mismatch) | ≥93.5% (6 cross-study sequences, at most 1 mismatch) | SRP319399 (Tsinghua), SRP343186 (Tsinghua), SRP404515 (Tsinghua) | weights: positive 4, negative 2 | SRP319399: 1 model; SRP343186: 1 model; SRP404515: 2 models |
| Liver cancer | PCSK5 | named by local BLAST | 2 | 2 | 9 | likely technical | DNA | large gene | ≥96.5% (29 cross-study sequences, at most 1 mismatch) | ≥93.5% (29 cross-study sequences, at most 1 mismatch) | SRP074577 (Stanford), SRP690785 | weights: positive 17, negative 12 | SRP074577: 4 models; SRP690785: 5 models |
| Colorectal cancer | CAMTA1 | intron | 2 | 2 | 8 | interesting | DNA and RNA (1 DNA, 1 RNA studies) | see text | 100% (8 of 13 seq. BLASTed; 2 cross-study sequences, at most 1 mismatch; 2 placed by aligner, no BLAST) | 74.4% to 100% (8 of 13 seq. BLASTed; 2 cross-study sequences, at most 1 mismatch; 2 placed by aligner, no BLAST) | SRP618157, SRP636578 | higher in cases 9, higher in controls 1; weights: positive 0, negative 3 | SRP618157: 2 models; SRP636578: 6 models |
| Preeclampsia and pregnancy complications | ACTB | named by local BLAST | 2 | 2 | 7 | interesting | RNA | see text | ≥96.5% (14 cross-study sequences, at most 1 mismatch) | ≥93.5% (14 cross-study sequences, at most 1 mismatch) | SRP267167 (Amsterdam UMC), SRP271730 (UCLA) | weights: positive 6, negative 8 | SRP267167: 3 models; SRP271730: 4 models |
| Liver cancer | CSF2RA | named by local BLAST | 2 | 2 | 7 | likely technical | DNA | sex chromosome | ≥96.5% (14 cross-study sequences, at most 1 mismatch) | ≥93.5% (14 cross-study sequences, at most 1 mismatch) | SRP074577 (Stanford), SRP080977 (UChicago/Northwestern) | weights: positive 4, negative 10 | SRP074577: 5 models; SRP080977: 2 models |
| Colorectal cancer | MIR99AHG | named by local BLAST | 2 | 2 | 6 | interesting | DNA | named gene | ≥96.5% (7 cross-study sequences, at most 1 mismatch) | ≥93.5% (7 cross-study sequences, at most 1 mismatch) | SRP375150 (UChicago/Northwestern), SRP566788 (UChicago/Northwestern) | weights: positive 2, negative 5 | SRP375150: 1 model; SRP566788: 5 models |
| Several cancers pooled vs controls | Y_RNA | named by local BLAST | 2 | 2 | 5 | interesting | RNA | named gene | ≥96.5% (7 cross-study sequences, at most 1 mismatch) | ≥93.5% (7 cross-study sequences, at most 1 mismatch) | GSE196038 (UCLA), SRP343186 (Tsinghua) | weights: positive 2, negative 5 | GSE196038: 2 models; SRP343186: 3 models |
| Several cancers pooled vs controls | MIR3648-1 | named by local BLAST | 2 | 2 | 5 | interesting | DNA and RNA (1 DNA, 1 RNA studies) | named gene | ≥96.5% (7 cross-study sequences, at most 1 mismatch) | ≥93.5% (7 cross-study sequences, at most 1 mismatch) | SRP343186 (Tsinghua), SRP432064 | weights: positive 3, negative 4 | SRP343186: 2 models; SRP432064: 3 models |
| Colorectal cancer | ENSG00000225840 | named by local BLAST | 2 | 2 | 5 | not annotated | DNA and RNA (1 DNA, 1 RNA studies) | unnamed | ≥96.5% (5 cross-study sequences, at most 1 mismatch) | ≥93.5% (5 cross-study sequences, at most 1 mismatch) | SRP319399 (Tsinghua), SRP736589 (Ho Chi Minh City) | weights: positive 0, negative 5 | SRP319399: 2 models; SRP736589: 3 models |
| Gastric cancer | PCSK5 | named by local BLAST | 2 | 2 | 5 | likely technical | DNA | large gene | ≥96.5% (8 cross-study sequences, at most 1 mismatch) | ≥93.5% (8 cross-study sequences, at most 1 mismatch) | SRP610281 (Ho Chi Minh City), SRP728981 | weights: positive 1, negative 7 | SRP610281: 3 models; SRP728981: 2 models |
| Gastric cancer | TTTY10 | named by local BLAST | 2 | 2 | 5 | likely technical | DNA | sex chromosome | ≥96.5% (6 cross-study sequences, at most 1 mismatch) | ≥93.5% (6 cross-study sequences, at most 1 mismatch) | SRP468146, SRP728981 | weights: positive 5, negative 1 | SRP468146: 3 models; SRP728981: 2 models |

| Disease | Gene | How the gene was named | Studies | Different labs | Models | Interest | DNA or RNA | Reading | BLAST identity | BLAST coverage | Studies (site) | Direction | Models per study |
|---|---|---|---|---|---|---|---|---|---|---|---|---|---|
| Thyroid cancer | ENSG00000225840 | named by local BLAST | 2 | 2 | 5 | not annotated | DNA and RNA (1 DNA, 1 RNA studies) | unnamed | $\geq$96.5% (5 cross-study sequences, at most 1 mismatch) | $\geq$93.5% (5 cross-study sequences, at most 1 mismatch) | SRP080977 (UChicago/Northwestern), SRP413311 (Tsinghua) | weights: positive 2, negative 3 | SRP080977: 1 model; SRP413311: 4 models |
| Lung cancer | TUBB1 | named by local BLAST | 2 | 2 | 5 | interesting | RNA | see text | $\geq$96.5% (8 cross-study sequences, at most 1 mismatch) | $\geq$93.5% (8 cross-study sequences, at most 1 mismatch) | SRP093349 (Amsterdam UMC), SRP404515 (Tsinghua) | weights: positive 5, negative 3 | SRP093349: 1 model; SRP404515: 4 models |
| Breast cancer | LRRK1 | named by local BLAST | 2 | 2 | 4 | interesting | DNA | named gene | $\geq$96.5% (6 cross-study sequences, at most 1 mismatch) | $\geq$93.5% (6 cross-study sequences, at most 1 mismatch) | SRP302308, SRP375150 (UChicago/Northwestern) | weights: positive 4, negative 2 | SRP302308: 3 models; SRP375150: 1 model |
| Colorectal cancer | ABCC4 | named by local BLAST | 2 | 2 | 4 | interesting | DNA | see text | 94.7% to 96.4% (2 of 5 seq. BLASTed; 3 cross-study sequences, at most 1 mismatch) | 71.8% to 97.4% (2 of 5 seq. BLASTed; 3 cross-study sequences, at most 1 mismatch) | PRJNA529690, SRP341621 (UChicago/Northwestern) | weights: positive 4, negative 1 | PRJNA529690: 3 models; SRP341621: 1 model |
| Colorectal cancer | NRIP1 | named by local BLAST | 2 | 2 | 4 | interesting | RNA | named gene | 100% (1 of 4 seq. BLASTed; 3 cross-study sequences, at most 1 mismatch) | 88.7% (1 of 4 seq. BLASTed; 3 cross-study sequences, at most 1 mismatch) | SRP319399 (Tsinghua), SRP618157 | weights: positive 1, negative 3 | SRP319399: 2 models; SRP618157: 2 models |
| Colorectal cancer | RPL18A | named by local BLAST | 2 | 2 | 4 | likely technical | DNA and RNA (1 DNA, 1 RNA studies) | blood cells | $\geq$96.5% (4 cross-study sequences, at most 1 mismatch) | $\geq$93.5% (4 cross-study sequences, at most 1 mismatch) | PRJNA529690, SRP404515 (Tsinghua) | weights: positive 2, negative 2 | PRJNA529690: 2 models; SRP404515: 2 models |
| Colorectal cancer | VIM | named by local BLAST | 2 | 2 | 4 | interesting | RNA | named gene | $\geq$96.5% (4 cross-study sequences, at most 1 mismatch) | $\geq$93.5% (4 cross-study sequences, at most 1 mismatch) | SRP319399 (Tsinghua), SRP618157 | weights: positive 1, negative 3 | SRP319399: 3 models; SRP618157: 1 model |
| Colorectal cancer | RPL41 | named by local BLAST | 2 | 2 | 4 | likely technical | RNA | blood cells | $\geq$96.5% (7 cross-study sequences, at most 1 mismatch) | $\geq$93.5% (7 cross-study sequences, at most 1 mismatch) | SRP404515 (Tsinghua), SRP618157 | weights: positive 3, negative 4 | SRP404515: 2 models; SRP618157: 2 models |
| Colorectal cancer | TAGLN2 | named by local BLAST | 2 | 2 | 4 | likely technical | RNA | blood cells | $\geq$96.5% (4 cross-study sequences, at most 1 mismatch) | $\geq$93.5% (4 cross-study sequences, at most 1 mismatch) | SRP319399 (Tsinghua), SRP618157 | weights: positive 1, negative 3 | SRP319399: 1 model; SRP618157: 3 models |
| Colorectal cancer | RAP1B | named by local BLAST | 2 | 2 | 4 | interesting | RNA | named gene | $\geq$96.5% (6 cross-study sequences, at most 1 mismatch) | $\geq$93.5% (6 cross-study sequences, at most 1 mismatch) | SRP319399 (Tsinghua), SRP618157 | weights: positive 4, negative 2 | SRP319399: 1 model; SRP618157: 3 models |
| Preeclampsia and pregnancy complications | PABPC1 | exon | 2 | 2 | 4 | interesting | RNA | see text | 100% (1 of 5 seq. BLASTed; 2 cross-study sequences, at most 1 mismatch; 2 placed by aligner, no BLAST) | 100% (1 of 5 seq. BLASTed; 2 cross-study sequences, at most 1 mismatch; 2 placed by aligner, no BLAST) | SRP267167 (Amsterdam UMC), SRP271730 (UCLA) | higher in cases 0, higher in controls 2; weights: positive 0, negative 3 | SRP267167: 3 models; SRP271730: 1 model |

| Disease | Gene | How the gene was named | Studies | Different labs | Models | Interest | DNA or RNA | Reading | BLAST identity | BLAST coverage | Studies (site) | Direction | Models per study |
|---|---|---|---|---|---|---|---|---|---|---|---|---|---|
| Preeclampsia and pregnancy complications | ENSG00000283907 | named by local BLAST | 2 | 2 | 4 | not annotated | RNA | unnamed | ≥96.5% (8 cross-study sequences, at most 1 mismatch) | ≥93.5% (8 cross-study sequences, at most 1 mismatch) | PRJNA792450 (Stanford), SRP271730 (UCLA) | weights: positive 5, negative 3 | PRJNA792450: 1 model; SRP271730: 3 models |
| Liver cancer | LINC01297 | named by local BLAST | 2 | 2 | 4 | interesting | DNA | non-coding | ≥96.5% (4 cross-study sequences, at most 1 mismatch) | ≥93.5% (4 cross-study sequences, at most 1 mismatch) | SRP074577 (Stanford), SRP690785 | weights: positive 2, negative 2 | SRP074577: 2 models; SRP690785: 2 models |
| Liver cancer | TTTY10 | named by local BLAST | 2 | 2 | 4 | likely technical | DNA | sex chromosome | ≥96.5% (4 cross-study sequences, at most 1 mismatch) | ≥93.5% (4 cross-study sequences, at most 1 mismatch) | SRP074577 (Stanford), SRP080977 (UChicago/Northwestern) | weights: positive 2, negative 2 | SRP074577: 3 models; SRP080977: 1 model |
| Pancreatic cancer | PCSK5 | named by local BLAST | 2 | 2 | 4 | likely technical | DNA and RNA (1 DNA, 1 RNA studies) | large gene | ≥96.5% (6 cross-study sequences, at most 1 mismatch) | ≥93.5% (6 cross-study sequences, at most 1 mismatch) | SRP289488, SRP519537 | weights: positive 4, negative 2 | SRP289488: 2 models; SRP519537: 2 models |
| Lung cancer | RPL15 | named by local BLAST | 2 | 2 | 4 | likely technical | RNA | blood cells | 100% (1 of 4 seq. BLASTed; 3 cross-study sequences, at most 1 mismatch) | 100% (1 of 4 seq. BLASTed; 3 cross-study sequences, at most 1 mismatch) | SRP093349 (Amsterdam UMC), SRP319399 (Tsinghua) | weights: positive 2, negative 2 | SRP093349: 1 model; SRP319399: 3 models |
| Lung cancer | DDX11L16 | named by local BLAST | 2 | 2 | 4 | interesting | RNA | named gene | ≥96.5% (11 cross-study sequences, at most 1 mismatch) | ≥93.5% (11 cross-study sequences, at most 1 mismatch) | SRP093349 (Amsterdam UMC), SRP404515 (Tsinghua) | weights: positive 1, negative 10 | SRP093349: 3 models; SRP404515: 1 model |
| Lung cancer | HBA1 | named by local BLAST | 2 | 2 | 4 | likely technical | RNA | blood cells | ≥96.5% (4 cross-study sequences, at most 1 mismatch) | ≥93.5% (4 cross-study sequences, at most 1 mismatch) | SRP093349 (Amsterdam UMC), SRP319399 (Tsinghua) | weights: positive 3, negative 1 | SRP093349: 3 models; SRP319399: 1 model |
| Lung cancer | RPLP1 | named by local BLAST | 2 | 2 | 4 | likely technical | RNA | blood cells | ≥96.5% (4 cross-study sequences, at most 1 mismatch) | ≥93.5% (4 cross-study sequences, at most 1 mismatch) | SRP093349 (Amsterdam UMC), SRP404515 (Tsinghua) | weights: positive 1, negative 3 | SRP093349: 1 model; SRP404515: 3 models |
| Several cancers pooled vs controls | KCNQ1 | intron | 2 | 2 | 3 | interesting | DNA | see text | 100% (3 of 3 seq. BLASTed) | 100% (3 of 3 seq. BLASTed) | SRP080977 (UChicago/Northwestern), SRP432064 | weights: positive 1, negative 2 | SRP080977: 2 models; SRP432064: 1 model |
| Several cancers pooled vs controls | RNF11 | named by local BLAST | 2 | 2 | 3 | interesting | DNA and RNA (1 DNA, 1 RNA studies) | see text | 100% (2 of 4 seq. BLASTed; 2 cross-study sequences, at most 1 mismatch) | 100% (2 of 4 seq. BLASTed; 2 cross-study sequences, at most 1 mismatch) | SRP343186 (Tsinghua), SRP375150 (UChicago/Northwestern) | weights: positive 4, negative 0 | SRP343186: 2 models; SRP375150: 1 model |
| Several cancers pooled vs controls | NPC1 | named by local BLAST | 2 | 2 | 3 | interesting | DNA and RNA (1 DNA, 1 RNA studies) | named gene | ≥96.5% (3 cross-study sequences, at most 1 mismatch) | ≥93.5% (3 cross-study sequences, at most 1 mismatch) | SRP080977 (UChicago/Northwestern), SRP343186 (Tsinghua) | weights: positive 2, negative 1 | SRP080977: 1 model; SRP343186: 2 models |
| Several cancers pooled vs controls | intron of KCNQ1 | named by local BLAST | 2 | 2 | 3 | interesting | DNA | named gene | ≥96.5% (3 cross-study sequences, at most 1 mismatch) | ≥93.5% (3 cross-study sequences, at most 1 mismatch) | SRP080977 (UChicago/Northwestern), SRP432064 | weights: positive 1, negative 2 | SRP080977: 2 models; SRP432064: 1 model |

| Disease | Gene | How the gene was named | Studies | Different labs | Models | Interest | DNA or RNA | Reading | BLAST identity | BLAST coverage | Studies (site) | Direction | Models per study |
|---|---|---|---|---|---|---|---|---|---|---|---|---|---|
| Breast cancer | LTBP1 | named by local BLAST | 2 | 2 | 3 | interesting | DNA | named gene | 100% (1 of 3 seq. BLASTed; 2 cross-study sequences, at most 1 mismatch) | 56.4% (1 of 3 seq. BLASTed; 2 cross-study sequences, at most 1 mismatch) | PRJNA494975, SRP375150 (UChicago/Northwestern) | weights: positive 1, negative 2 | PRJNA494975: 1 model; SRP375150: 2 models |
| Breast cancer | ENSG00000278996 | named by local BLAST | 2 | 2 | 3 | not annotated | DNA | unnamed | $\geq$96.5% (3 cross-study sequences, at most 1 mismatch) | $\geq$93.5% (3 cross-study sequences, at most 1 mismatch) | SRP302308, SRP420167 (Ho Chi Minh City) | weights: positive 2, negative 1 | SRP302308: 2 models; SRP420167: 1 model |
| Breast cancer | ENSG00000288597 | named by local BLAST | 2 | 2 | 3 | not annotated | DNA | unnamed | $\geq$96.5% (3 cross-study sequences, at most 1 mismatch) | $\geq$93.5% (3 cross-study sequences, at most 1 mismatch) | PRJNA494975, SRP375150 (UChicago/Northwestern) | weights: positive 2, negative 1 | PRJNA494975: 1 model; SRP375150: 2 models |
| Breast cancer | GRIPAP1 | named by local BLAST | 2 | 2 | 3 | interesting | DNA | named gene | $\geq$96.5% (3 cross-study sequences, at most 1 mismatch) | $\geq$93.5% (3 cross-study sequences, at most 1 mismatch) | SRP375150 (UChicago/Northwestern), SRP420167 (Ho Chi Minh City) | weights: positive 2, negative 1 | SRP375150: 2 models; SRP420167: 1 model |
| Breast cancer | ENSG00000287238 | named by local BLAST | 2 | 2 | 3 | not annotated | DNA | unnamed | $\geq$96.5% (3 cross-study sequences, at most 1 mismatch) | $\geq$93.5% (3 cross-study sequences, at most 1 mismatch) | SRP302308, SRP375150 (UChicago/Northwestern) | weights: positive 3, negative 0 | SRP302308: 2 models; SRP375150: 1 model |
| Breast cancer | MAP3K7CL | named by local BLAST | 2 | 2 | 3 | interesting | DNA | see text | $\geq$96.5% (3 cross-study sequences, at most 1 mismatch) | $\geq$93.5% (3 cross-study sequences, at most 1 mismatch) | SRP302308, SRP375150 (UChicago/Northwestern) | weights: positive 1, negative 2 | SRP302308: 1 model; SRP375150: 2 models |
| Breast cancer | ENSG00000286288 | named by local BLAST | 2 | 2 | 3 | not annotated | DNA | unnamed | $\geq$96.5% (3 cross-study sequences, at most 1 mismatch) | $\geq$93.5% (3 cross-study sequences, at most 1 mismatch) | SRP302308, SRP375150 (UChicago/Northwestern) | weights: positive 2, negative 1 | SRP302308: 1 model; SRP375150: 2 models |
| Colorectal cancer | UBE4B | exon | 2 | 2 | 3 | interesting | DNA | see text | 100% (1 of 4 seq. BLASTed; 3 placed by aligner, no BLAST) | 100% (1 of 4 seq. BLASTed; 3 placed by aligner, no BLAST) | SRP433251 (UChicago/Northwestern), SRP636578 | higher in cases 3, higher in controls 0; weights: positive 0, negative 1 | SRP433251: 1 model; SRP636578: 2 models |
| Colorectal cancer | NACA | named by local BLAST | 2 | 2 | 3 | interesting | RNA | named gene | 100% (1 of 4 seq. BLASTed; 3 cross-study sequences, at most 1 mismatch) | 100% (1 of 4 seq. BLASTed; 3 cross-study sequences, at most 1 mismatch) | SRP404515 (Tsinghua), SRP618157 | weights: positive 3, negative 1 | SRP404515: 2 models; SRP618157: 1 model |
| Colorectal cancer | RPS6 | named by local BLAST | 2 | 2 | 3 | likely technical | RNA | blood cells | 100% (1 of 4 seq. BLASTed; 3 cross-study sequences, at most 1 mismatch) | 100% (1 of 4 seq. BLASTed; 3 cross-study sequences, at most 1 mismatch) | SRP319399 (Tsinghua), SRP618157 | weights: positive 1, negative 3 | SRP319399: 1 model; SRP618157: 2 models |

| Disease | Gene | How the gene was named | Studies | Different labs | Models | Interest | DNA or RNA | Reading | BLAST identity | BLAST coverage | Studies (site) | Direction | Models per study |
|---|---|---|---|---|---|---|---|---|---|---|---|---|---|
| Colorectal cancer | GNB1 | named by local BLAST | 2 | 2 | 3 | interesting | DNA and RNA (1 DNA, 1 RNA studies) | see text | 100% (2 of 4 seq. BLASTed; 2 cross-study sequences, at most 1 mismatch) | 58.1% to 100% (2 of 4 seq. BLASTed; 2 cross-study sequences, at most 1 mismatch) | SRP618157, SRP636578 | higher in cases 0, higher in controls 1; weights: positive 1, negative 2 | SRP618157: 2 models; SRP636578: 1 model |
| Colorectal cancer | MIR3648-1 | named by local BLAST | 2 | 2 | 3 | interesting | DNA | named gene | ≥96.5% (3 cross-study sequences, at most 1 mismatch) | ≥93.5% (3 cross-study sequences, at most 1 mismatch) | PRJNA529690, SRP736589 (Ho Chi Minh City) | weights: positive 1, negative 2 | PRJNA529690: 2 models; SRP736589: 1 model |
| Colorectal cancer | FTL | named by local BLAST | 2 | 2 | 3 | likely technical | DNA and RNA (1 DNA, 1 RNA studies) | blood cells | ≥96.5% (3 cross-study sequences, at most 1 mismatch) | ≥93.5% (3 cross-study sequences, at most 1 mismatch) | PRJNA529690, SRP618157 | weights: positive 3, negative 0 | PRJNA529690: 2 models; SRP618157: 1 model |
| Colorectal cancer | STEEP1 | named by local BLAST | 2 | 2 | 3 | interesting | DNA | named gene | ≥96.5% (3 cross-study sequences, at most 1 mismatch) | ≥93.5% (3 cross-study sequences, at most 1 mismatch) | SRP080977 (UChicago/Northwestern), SRP375150 (UChicago/Northwestern) | weights: positive 1, negative 2 | SRP080977: 2 models; SRP375150: 1 model |
| Colorectal cancer | DANT2 | named by local BLAST | 2 | 2 | 3 | likely technical | DNA | named gene | ≥96.5% (3 cross-study sequences, at most 1 mismatch) | ≥93.5% (3 cross-study sequences, at most 1 mismatch) | SRP080977 (UChicago/Northwestern), SRP736589 (Ho Chi Minh City) | weights: positive 2, negative 1 | SRP080977: 2 models; SRP736589: 1 model |
| Colorectal cancer | RPLP2 | named by local BLAST | 2 | 2 | 3 | interesting | RNA | named gene | ≥96.5% (6 cross-study sequences, at most 1 mismatch) | ≥93.5% (6 cross-study sequences, at most 1 mismatch) | SRP404515 (Tsinghua), SRP618157 | weights: positive 2, negative 4 | SRP404515: 2 models; SRP618157: 1 model |
| Colorectal cancer | XACT | named by local BLAST | 2 | 2 | 3 | likely technical | DNA | named gene | ≥96.5% (3 cross-study sequences, at most 1 mismatch) | ≥93.5% (3 cross-study sequences, at most 1 mismatch) | SRP432064, SRP566788 (UChicago/Northwestern) | weights: positive 0, negative 3 | SRP432064: 1 model; SRP566788: 2 models |
| Colorectal cancer | NBPF19 | named by local BLAST | 2 | 2 | 3 | interesting | DNA and RNA (1 DNA, 1 RNA studies) | named gene | ≥96.5% (3 cross-study sequences, at most 1 mismatch) | ≥93.5% (3 cross-study sequences, at most 1 mismatch) | SRP566788 (UChicago/Northwestern), SRP618157 | weights: positive 1, negative 2 | SRP566788: 2 models; SRP618157: 1 model |
| Colorectal cancer | ENSG00000286834 | named by local BLAST | 2 | 2 | 3 | not annotated | DNA | unnamed | ≥96.5% (3 cross-study sequences, at most 1 mismatch) | ≥93.5% (3 cross-study sequences, at most 1 mismatch) | SRP432064, SRP566788 (UChicago/Northwestern) | weights: positive 2, negative 1 | SRP432064: 1 model; SRP566788: 2 models |
| Colorectal cancer | RSU1 | named by local BLAST | 2 | 2 | 3 | interesting | RNA | see text | ≥96.5% (3 cross-study sequences, at most 1 mismatch) | ≥93.5% (3 cross-study sequences, at most 1 mismatch) | SRP404515 (Tsinghua), SRP618157 | weights: positive 2, negative 1 | SRP404515: 1 model; SRP618157: 2 models |
| Colorectal cancer | TRIM58 | named by local BLAST | 2 | 2 | 3 | interesting | RNA | named gene | ≥96.5% (3 cross-study sequences, at most 1 mismatch) | ≥93.5% (3 cross-study sequences, at most 1 mismatch) | SRP404515 (Tsinghua), SRP618157 | weights: positive 2, negative 1 | SRP404515: 1 model; SRP618157: 2 models |

| Disease | Gene | How the gene was named | Studies | Different labs | Models | Interest | DNA or RNA | Reading | BLAST identity | BLAST coverage | Studies (site) | Direction | Models per study |
|---|---|---|---|---|---|---|---|---|---|---|---|---|---|
| Colorectal cancer | RGS18 | named by local BLAST | 2 | 2 | 3 | likely technical | RNA | blood cells | ≥96.5% (4 cross-study sequences, at most 1 mismatch) | ≥93.5% (4 cross-study sequences, at most 1 mismatch) | SRP404515 (Tsinghua), SRP618157 | weights: positive 3, negative 1 | SRP404515: 1 model; SRP618157: 2 models |
| Colorectal cancer | TMSB4X | named by local BLAST | 2 | 2 | 3 | likely technical | RNA | blood cells | ≥96.5% (5 cross-study sequences, at most 1 mismatch) | ≥93.5% (5 cross-study sequences, at most 1 mismatch) | SRP319399 (Tsinghua), SRP618157 | weights: positive 2, negative 3 | SRP319399: 2 models; SRP618157: 1 model |
| Colorectal cancer | PF4 | named by local BLAST | 2 | 2 | 3 | likely technical | RNA | blood cells | ≥96.5% (3 cross-study sequences, at most 1 mismatch) | ≥93.5% (3 cross-study sequences, at most 1 mismatch) | SRP404515 (Tsinghua), SRP618157 | weights: positive 1, negative 2 | SRP404515: 1 model; SRP618157: 2 models |
| Colorectal cancer | OST4 | named by local BLAST | 2 | 2 | 3 | likely technical | RNA | blood cells | ≥96.5% (4 cross-study sequences, at most 1 mismatch) | ≥93.5% (4 cross-study sequences, at most 1 mismatch) | SRP404515 (Tsinghua), SRP618157 | weights: positive 3, negative 1 | SRP404515: 1 model; SRP618157: 2 models |
| Colorectal cancer | RPL27A | named by local BLAST | 2 | 2 | 3 | likely technical | RNA | blood cells | ≥96.5% (5 cross-study sequences, at most 1 mismatch) | ≥93.5% (5 cross-study sequences, at most 1 mismatch) | SRP404515 (Tsinghua), SRP618157 | weights: positive 0, negative 5 | SRP404515: 1 model; SRP618157: 2 models |
| Preeclampsia and pregnancy complications | GNAS | named by local BLAST | 2 | 2 | 3 | interesting | RNA | see text | 100% (2 of 6 seq. BLASTed; 4 cross-study sequences, at most 1 mismatch) | 100% (2 of 6 seq. BLASTed; 4 cross-study sequences, at most 1 mismatch) | PRJNA792450 (Stanford), SRP267167 (Amsterdam UMC) | weights: positive 2, negative 4 | PRJNA792450: 1 model; SRP267167: 2 models |
| Preeclampsia and pregnancy complications | HBA2 | named by local BLAST | 2 | 2 | 3 | likely technical | RNA | blood cells | 100% (1 of 4 seq. BLASTed; 3 cross-study sequences, at most 1 mismatch) | 100% (1 of 4 seq. BLASTed; 3 cross-study sequences, at most 1 mismatch) | PRJNA792450 (Stanford), SRP267167 (Amsterdam UMC) | weights: positive 2, negative 2 | PRJNA792450: 2 models; SRP267167: 1 model |
| Preeclampsia and pregnancy complications | RPPH1 | named by local BLAST | 2 | 2 | 3 | interesting | RNA | named gene | ≥96.5% (6 cross-study sequences, at most 1 mismatch) | ≥93.5% (6 cross-study sequences, at most 1 mismatch) | PRJNA792450 (Stanford), SRP271730 (UCLA) | weights: positive 4, negative 2 | PRJNA792450: 2 models; SRP271730: 1 model |
| Preeclampsia and pregnancy complications | PPBP | named by local BLAST | 2 | 2 | 3 | likely technical | RNA | blood cells | ≥96.5% (3 cross-study sequences, at most 1 mismatch) | ≥93.5% (3 cross-study sequences, at most 1 mismatch) | PRJNA792450 (Stanford), SRP267167 (Amsterdam UMC) | weights: positive 2, negative 1 | PRJNA792450: 1 model; SRP267167: 2 models |
| Preeclampsia and pregnancy complications | ENSG00000225840 | named by local BLAST | 2 | 2 | 3 | not annotated | RNA | unnamed | ≥96.5% (4 cross-study sequences, at most 1 mismatch) | ≥93.5% (4 cross-study sequences, at most 1 mismatch) | SRP267167 (Amsterdam UMC), SRP271730 (UCLA) | weights: positive 2, negative 2 | SRP267167: 2 models; SRP271730: 1 model |
| Preeclampsia and pregnancy complications | RPS23 | named by local BLAST | 2 | 2 | 3 | likely technical | RNA | blood cells | ≥96.5% (3 cross-study sequences, at most 1 mismatch) | ≥93.5% (3 cross-study sequences, at most 1 mismatch) | PRJNA792450 (Stanford), SRP267167 (Amsterdam UMC) | weights: positive 1, negative 2 | PRJNA792450: 1 model; SRP267167: 2 models |
| Preeclampsia and pregnancy complications | FTL | named by local BLAST | 2 | 2 | 3 | likely technical | RNA | blood cells | ≥96.5% (4 cross-study sequences, at most 1 mismatch) | ≥93.5% (4 cross-study sequences, at most 1 mismatch) | SRP267167 (Amsterdam UMC), SRP271730 (UCLA) | weights: positive 3, negative 1 | SRP267167: 1 model; SRP271730: 2 models |

| Disease | Gene | How the gene was named | Studies | Different labs | Models | Interest | DNA or RNA | Reading | BLAST identity | BLAST coverage | Studies (site) | Direction | Models per study |
|---|---|---|---|---|---|---|---|---|---|---|---|---|---|
| Liver cancer | ENSG00000287238 | named by local BLAST | 2 | 2 | 3 | not annotated | DNA | unnamed | ≥96.5% (4 cross-study sequences, at most 1 mismatch) | ≥93.5% (4 cross-study sequences, at most 1 mismatch) | SRP074577 (Stanford), SRP080977 (UChicago/Northwestern) | weights: positive 4, negative 0 | SRP074577: 1 model; SRP080977: 2 models |
| Liver cancer | RPL22 | named by local BLAST | 2 | 2 | 3 | likely technical | DNA and RNA (1 DNA, 1 RNA studies) | blood cells | ≥96.5% (4 cross-study sequences, at most 1 mismatch) | ≥93.5% (4 cross-study sequences, at most 1 mismatch) | SRP123031, SRP239389 (Tsinghua) | weights: positive 4, negative 0 | SRP123031: 1 model; SRP239389: 2 models |
| Liver cancer | LINC00632 | named by local BLAST | 2 | 2 | 3 | likely technical | DNA | sex chromosome | ≥96.5% (3 cross-study sequences, at most 1 mismatch) | ≥93.5% (3 cross-study sequences, at most 1 mismatch) | SRP074577 (Stanford), SRP690785 | weights: positive 2, negative 1 | SRP074577: 2 models; SRP690785: 1 model |
| Liver cancer | ATP7A | named by local BLAST | 2 | 2 | 3 | interesting | DNA and RNA (1 DNA, 1 RNA studies) | named gene | ≥96.5% (5 cross-study sequences, at most 1 mismatch) | ≥93.5% (5 cross-study sequences, at most 1 mismatch) | SRP074577 (Stanford), SRP319399 (Tsinghua) | weights: positive 3, negative 2 | SRP074577: 1 model; SRP319399: 2 models |
| Gastric cancer | LRRK1 | named by local BLAST | 2 | 2 | 3 | most interesting | DNA | named gene | ≥96.5% (5 cross-study sequences, at most 1 mismatch) | ≥93.5% (5 cross-study sequences, at most 1 mismatch) | SRP080977 (UChicago/Northwestern), SRP468146 | weights: positive 0, negative 5 | SRP080977: 2 models; SRP468146: 1 model |
| Lung cancer | BEX3 | named by local BLAST | 2 | 2 | 3 | most interesting | RNA | named gene | 100% (1 of 4 seq. BLASTed; 3 cross-study sequences, at most 1 mismatch) | 100% (1 of 4 seq. BLASTed; 3 cross-study sequences, at most 1 mismatch) | SRP093349 (Amsterdam UMC), SRP319399 (Tsinghua) | weights: positive 0, negative 4 | SRP093349: 1 model; SRP319399: 2 models |
| Lung cancer | RGS18 | named by local BLAST | 2 | 2 | 3 | likely technical | DNA and RNA (1 DNA, 1 RNA studies) | blood cells | 100% (1 of 6 seq. BLASTed; 5 cross-study sequences, at most 1 mismatch) | 100% (1 of 6 seq. BLASTed; 5 cross-study sequences, at most 1 mismatch) | SRP093349 (Amsterdam UMC), SRP375150 (UChicago/Northwestern) | higher in cases 0, higher in controls 1; weights: positive 1, negative 4 | SRP093349: 2 models; SRP375150: 1 model |
| Lung cancer | MTURN | named by local BLAST | 2 | 2 | 3 | interesting | RNA | named gene | ≥96.5% (3 cross-study sequences, at most 1 mismatch) | ≥93.5% (3 cross-study sequences, at most 1 mismatch) | SRP093349 (Amsterdam UMC), SRP404515 (Tsinghua) | weights: positive 2, negative 1 | SRP093349: 2 models; SRP404515: 1 model |
| Lung cancer | PCSK5 | named by local BLAST | 2 | 2 | 3 | likely technical | DNA and RNA (1 DNA, 1 RNA studies) | large gene | ≥96.5% (3 cross-study sequences, at most 1 mismatch) | ≥93.5% (3 cross-study sequences, at most 1 mismatch) | SRP093349 (Amsterdam UMC), SRP432064 | weights: positive 3, negative 0 | SRP093349: 1 model; SRP432064: 2 models |
| Lung cancer | HBB | named by local BLAST | 2 | 2 | 3 | likely technical | RNA | blood cells | ≥96.5% (3 cross-study sequences, at most 1 mismatch) | ≥93.5% (3 cross-study sequences, at most 1 mismatch) | SRP093349 (Amsterdam UMC), SRP404515 (Tsinghua) | weights: positive 3, negative 0 | SRP093349: 2 models; SRP404515: 1 model |
| Lung cancer | ACTB | named by local BLAST | 2 | 2 | 3 | interesting | RNA | see text | ≥96.5% (6 cross-study sequences, at most 1 mismatch) | ≥93.5% (6 cross-study sequences, at most 1 mismatch) | SRP093349 (Amsterdam UMC), SRP404515 (Tsinghua) | weights: positive 2, negative 4 | SRP093349: 2 models; SRP404515: 1 model |

| Disease | Gene | How the gene was named | Studies | Different labs | Models | Interest | DNA or RNA | Reading | BLAST identity | BLAST coverage | Studies (site) | Direction | Models per study |
|---|---|---|---|---|---|---|---|---|---|---|---|---|---|
| Lung cancer | ENSG00000283907 | named by local BLAST | 2 | 2 | 3 | not annotated | RNA | unnamed | ≥96.5% (3 cross-study sequences, at most 1 mismatch) | ≥93.5% (3 cross-study sequences, at most 1 mismatch) | SRP093349 (Amsterdam UMC), SRP319399 (Tsinghua) | weights: positive 0, negative 3 | SRP093349: 2 models; SRP319399: 1 model |
| Several cancers pooled vs controls | EYS | intron | 2 | 2 | 2 | interesting | DNA and RNA (1 DNA, 1 RNA studies) | see text | 100% (1 of 2 seq. BLASTed; 1 placed by aligner, no BLAST) | 48.7% (1 of 2 seq. BLASTed; 1 placed by aligner, no BLAST) | GSE196038 (UCLA), SRP375150 (UChicago/Northwestern) | higher in cases 0, higher in controls 1; weights: positive 0, negative 1 | GSE196038: 1 model; SRP375150: 1 model |
| Several cancers pooled vs controls | RAB10 | intron | 2 | 2 | 2 | most interesting | DNA and RNA (1 DNA, 1 RNA studies) | named gene | 100% (1 of 2 seq. BLASTed; 1 cross-study sequences, at most 1 mismatch) | 100% (1 of 2 seq. BLASTed; 1 cross-study sequences, at most 1 mismatch) | SRP343186 (Tsinghua), SRP375150 (UChicago/Northwestern) | weights: positive 2, negative 0 | SRP343186: 1 model; SRP375150: 1 model |
| Several cancers pooled vs controls | ZFHX3 | intron | 2 | 2 | 2 | most interesting | DNA and RNA (1 DNA, 1 RNA studies) | named gene | 100% (1 of 2 seq. BLASTed; 1 cross-study sequences, at most 1 mismatch) | 100% (1 of 2 seq. BLASTed; 1 cross-study sequences, at most 1 mismatch) | SRP343186 (Tsinghua), SRP375150 (UChicago/Northwestern) | higher in cases 1, higher in controls 0; weights: positive 0, negative 1 | SRP343186: 1 model; SRP375150: 1 model |
| Several cancers pooled vs controls | HBB | named by local BLAST | 2 | 2 | 2 | likely technical | RNA | blood cells | ≥96.5% (2 cross-study sequences, at most 1 mismatch) | ≥93.5% (2 cross-study sequences, at most 1 mismatch) | GSE196038 (UCLA), SRP404515 (Tsinghua) | weights: positive 2, negative 0 | GSE196038: 1 model; SRP404515: 1 model |
| Several cancers pooled vs controls | H3C10 | named by local BLAST | 2 | 2 | 2 | likely technical | DNA and RNA (1 DNA, 1 RNA studies) | blood cells | ≥96.5% (2 cross-study sequences, at most 1 mismatch) | ≥93.5% (2 cross-study sequences, at most 1 mismatch) | SRP319399 (Tsinghua), SRP432064 | weights: positive 2, negative 0 | SRP319399: 1 model; SRP432064: 1 model |
| Several cancers pooled vs controls | HLA-C | named by local BLAST | 2 | 2 | 2 | likely technical | DNA and RNA (1 DNA, 1 RNA studies) | person-to-person | ≥96.5% (3 cross-study sequences, at most 1 mismatch) | ≥93.5% (3 cross-study sequences, at most 1 mismatch) | SRP404515 (Tsinghua), SRP432064 | weights: positive 1, negative 2 | SRP404515: 1 model; SRP432064: 1 model |
| Several cancers pooled vs controls | SEMA4D | named by local BLAST | 2 | 2 | 2 | interesting | DNA and RNA (1 DNA, 1 RNA studies) | named gene | ≥96.5% (2 cross-study sequences, at most 1 mismatch) | ≥93.5% (2 cross-study sequences, at most 1 mismatch) | SRP343186 (Tsinghua), SRP375150 (UChicago/Northwestern) | weights: positive 1, negative 1 | SRP343186: 1 model; SRP375150: 1 model |
| Several cancers pooled vs controls | FIRRE | named by local BLAST | 2 | 2 | 2 | interesting | DNA | named gene | ≥96.5% (2 cross-study sequences, at most 1 mismatch) | ≥93.5% (2 cross-study sequences, at most 1 mismatch) | SRP375150 (UChicago/Northwestern), SRP432064 | weights: positive 1, negative 1 | SRP375150: 1 model; SRP432064: 1 model |
| Several cancers pooled vs controls | ENSG00000293000 | named by local BLAST | 2 | 2 | 2 | not annotated | DNA | unnamed | ≥96.5% (2 cross-study sequences, at most 1 mismatch) | ≥93.5% (2 cross-study sequences, at most 1 mismatch) | SRP080977 (UChicago/Northwestern), SRP432064 | weights: positive 1, negative 1 | SRP080977: 1 model; SRP432064: 1 model |
| Several cancers pooled vs controls | HELLPAR | named by local BLAST | 2 | 2 | 2 | interesting | DNA | named gene | ≥96.5% (2 cross-study sequences, at most 1 mismatch) | ≥93.5% (2 cross-study sequences, at most 1 mismatch) | SRP375150 (UChicago/Northwestern), SRP432064 | weights: positive 1, negative 1 | SRP375150: 1 model; SRP432064: 1 model |

| Disease | Gene | How the gene was named | Studies | Different labs | Models | Interest | DNA or RNA | Reading | BLAST identity | BLAST coverage | Studies (site) | Direction | Models per study |
|---|---|---|---|---|---|---|---|---|---|---|---|---|---|
| Breast cancer | RABGAP1L | intron | 2 | 2 | 2 | interesting | DNA | see text | 97.0% (2 of 2 seq. BLASTed) | 84.6% (2 of 2 seq. BLASTed) | PRJNA1296750 (Ho Chi Minh City), PRJNA494975 | weights: positive 1, negative 1 | PRJNA1296750: 1 model; PRJNA494975: 1 model |
| Breast cancer | HELLPAR | named by local BLAST | 2 | 2 | 2 | interesting | DNA | named gene | $\geq$96.5% (4 cross-study sequences, at most 1 mismatch) | $\geq$93.5% (4 cross-study sequences, at most 1 mismatch) | PRJNA494975, SRP302308 | weights: positive 3, negative 1 | PRJNA494975: 1 model; SRP302308: 1 model |
| Colorectal cancer | DLG1 | named by local BLAST | 2 | 2 | 2 | most interesting | DNA and RNA (1 DNA, 1 RNA studies) | named gene | 100% (1 of 3 seq. BLASTed; 2 cross-study sequences, at most 1 mismatch) | 90.3% (1 of 3 seq. BLASTed; 2 cross-study sequences, at most 1 mismatch) | SRP319399 (Tsinghua), SRP433251 (UChicago/Northwestern) | weights: positive 3, negative 0 | SRP319399: 1 model; SRP433251: 1 model |
| Colorectal cancer | AHNAK | named by local BLAST | 2 | 2 | 2 | most interesting | RNA | named gene | 100% (1 of 4 seq. BLASTed; 3 cross-study sequences, at most 1 mismatch) | 100% (1 of 4 seq. BLASTed; 3 cross-study sequences, at most 1 mismatch) | SRP319399 (Tsinghua), SRP618157 | weights: positive 0, negative 4 | SRP319399: 1 model; SRP618157: 1 model |
| Colorectal cancer | ACOT7 | intron | 2 | 2 | 2 | interesting | DNA | see text | 100% (2 of 2 seq. BLASTed) | 100% (2 of 2 seq. BLASTed) | SRP375150 (UChicago/Northwestern), SRP636578 | higher in cases 0, higher in controls 1; weights: positive 0, negative 1 | SRP375150: 1 model; SRP636578: 1 model |
| Colorectal cancer | GNAS | named by local BLAST | 2 | 2 | 2 | interesting | RNA | see text | 100% (1 of 3 seq. BLASTed; 2 cross-study sequences, at most 1 mismatch) | 69.2% (1 of 3 seq. BLASTed; 2 cross-study sequences, at most 1 mismatch) | SRP404515 (Tsinghua), SRP618157 | weights: positive 0, negative 3 | SRP404515: 1 model; SRP618157: 1 model |
| Colorectal cancer | UBE2J2 | intron | 2 | 2 | 2 | most interesting | DNA and RNA (1 DNA, 1 RNA studies) | named gene | 100% (1 of 2 seq. BLASTed; 1 cross-study sequences, at most 1 mismatch) | 100% (1 of 2 seq. BLASTed; 1 cross-study sequences, at most 1 mismatch) | SRP618157, SRP636578 | higher in cases 0, higher in controls 1; weights: positive 0, negative 1 | SRP618157: 1 model; SRP636578: 1 model |
| Colorectal cancer | RABGAP1L | intron | 2 | 2 | 2 | interesting | DNA and RNA (1 DNA, 1 RNA studies) | see text | 100% (1 of 2 seq. BLASTed; 1 cross-study sequences, at most 1 mismatch) | 100% (1 of 2 seq. BLASTed; 1 cross-study sequences, at most 1 mismatch) | SRP618157, SRP636578 | higher in cases 0, higher in controls 1; weights: positive 1, negative 0 | SRP618157: 1 model; SRP636578: 1 model |
| Colorectal cancer | NPC1 | named by local BLAST | 2 | 2 | 2 | most interesting | DNA | named gene | $\geq$96.5% (2 cross-study sequences, at most 1 mismatch) | $\geq$93.5% (2 cross-study sequences, at most 1 mismatch) | SRP080977 (UChicago/Northwestern), SRP736589 (Ho Chi Minh City) | weights: positive 2, negative 0 | SRP080977: 1 model; SRP736589: 1 model |

| Disease | Gene | How the gene was named | Studies | Different labs | Models | Interest | DNA or RNA | Reading | BLAST identity | BLAST coverage | Studies (site) | Direction | Models per study |
|---|---|---|---|---|---|---|---|---|---|---|---|---|---|
| Colorectal cancer | TPM4 | named by local BLAST | 2 | 2 | 2 | likely technical | RNA | blood cells | ≥96.5% (2 cross-study sequences, at most 1 mismatch) | ≥93.5% (2 cross-study sequences, at most 1 mismatch) | SRP404515 (Tsinghua), SRP618157 | weights: positive 1, negative 1 | SRP404515: 1 model; SRP618157: 1 model |
| Colorectal cancer | TRAK2 | named by local BLAST | 2 | 2 | 2 | most interesting | RNA | named gene | ≥96.5% (2 cross-study sequences, at most 1 mismatch) | ≥93.5% (2 cross-study sequences, at most 1 mismatch) | SRP404515 (Tsinghua), SRP618157 | weights: positive 0, negative 2 | SRP404515: 1 model; SRP618157: 1 model |
| Colorectal cancer | RPL4 | named by local BLAST | 2 | 2 | 2 | likely technical | RNA | blood cells | ≥96.5% (2 cross-study sequences, at most 1 mismatch) | ≥93.5% (2 cross-study sequences, at most 1 mismatch) | SRP404515 (Tsinghua), SRP618157 | weights: positive 1, negative 1 | SRP404515: 1 model; SRP618157: 1 model |
| Colorectal cancer | YY1AP1 | named by local BLAST | 2 | 2 | 2 | interesting | RNA | named gene | ≥96.5% (4 cross-study sequences, at most 1 mismatch) | ≥93.5% (4 cross-study sequences, at most 1 mismatch) | SRP404515 (Tsinghua), SRP618157 | weights: positive 1, negative 3 | SRP404515: 1 model; SRP618157: 1 model |
| Colorectal cancer | CLU | named by local BLAST | 2 | 2 | 2 | interesting | RNA | see text | ≥96.5% (3 cross-study sequences, at most 1 mismatch) | ≥93.5% (3 cross-study sequences, at most 1 mismatch) | SRP319399 (Tsinghua), SRP618157 | weights: positive 0, negative 3 | SRP319399: 1 model; SRP618157: 1 model |
| Colorectal cancer | GRIPAP1 | named by local BLAST | 2 | 2 | 2 | most interesting | DNA and RNA (1 DNA, 1 RNA studies) | named gene | ≥96.5% (2 cross-study sequences, at most 1 mismatch) | ≥93.5% (2 cross-study sequences, at most 1 mismatch) | SRP319399 (Tsinghua), SRP375150 (UChicago/Northwestern) | weights: positive 0, negative 2 | SRP319399: 1 model; SRP375150: 1 model |
| Colorectal cancer | DPY19L2P2 | named by local BLAST | 2 | 2 | 2 | interesting | DNA | named gene | ≥96.5% (2 cross-study sequences, at most 1 mismatch) | ≥93.5% (2 cross-study sequences, at most 1 mismatch) | SRP080977 (UChicago/Northwestern), SRP736589 (Ho Chi Minh City) | weights: positive 1, negative 1 | SRP080977: 1 model; SRP736589: 1 model |
| Colorectal cancer | RPL19 | named by local BLAST | 2 | 2 | 2 | likely technical | RNA | blood cells | ≥96.5% (2 cross-study sequences, at most 1 mismatch) | ≥93.5% (2 cross-study sequences, at most 1 mismatch) | SRP319399 (Tsinghua), SRP618157 | weights: positive 2, negative 0 | SRP319399: 1 model; SRP618157: 1 model |
| Colorectal cancer | MED9 | named by local BLAST | 2 | 2 | 2 | most interesting | DNA | named gene | ≥96.5% (2 cross-study sequences, at most 1 mismatch) | ≥93.5% (2 cross-study sequences, at most 1 mismatch) | SRP566788 (UChicago/Northwestern), SRP736589 (Ho Chi Minh City) | weights: positive 0, negative 2 | SRP566788: 1 model; SRP736589: 1 model |
| Preeclampsia and pregnancy complications | PCBD2 | intron | 2 | 2 | 2 | interesting | DNA and RNA (1 DNA, 1 RNA studies) | see text | 100% (2 of 2 seq. BLASTed) | 100% (2 of 2 seq. BLASTed) | PRJNA792450 (Stanford), SRP271639 (UCLA) | weights: positive 0, negative 2 | PRJNA792450: 1 model; SRP271639: 1 model |
| Preeclampsia and pregnancy complications | RPL4 | exon | 2 | 2 | 2 | likely technical | RNA | blood cells | 100% (1 of 2 seq. BLASTed; 1 cross-study sequences, at most 1 mismatch) | 95.2% (1 of 2 seq. BLASTed; 1 cross-study sequences, at most 1 mismatch) | PRJNA792450 (Stanford), SRP267167 (Amsterdam UMC) | higher in cases 1, higher in controls 0; weights: positive 0, negative 1 | PRJNA792450: 1 model; SRP267167: 1 model |

| Disease | Gene | How the gene was named | Studies | Different labs | Models | Interest | DNA or RNA | Reading | BLAST identity | BLAST coverage | Studies (site) | Direction | Models per study |
|---|---|---|---|---|---|---|---|---|---|---|---|---|---|
| Preeclampsia and pregnancy complications | H2AC6 | named by local BLAST | 2 | 2 | 2 | interesting | RNA | see text | ≥96.5% (2 cross-study sequences, at most 1 mismatch) | ≥93.5% (2 cross-study sequences, at most 1 mismatch) | SRP267167 (Amsterdam UMC), SRP271730 (UCLA) | weights: positive 1, negative 1 | SRP267167: 1 model; SRP271730: 1 model |
| Preeclampsia and pregnancy complications | CSF2RA | named by local BLAST | 2 | 2 | 2 | likely technical | DNA and RNA (1 DNA, 1 RNA studies) | sex chromosome | ≥96.5% (2 cross-study sequences, at most 1 mismatch) | ≥93.5% (2 cross-study sequences, at most 1 mismatch) | SRP267167 (Amsterdam UMC), SRP271639 (UCLA) | weights: positive 0, negative 2 | SRP267167: 1 model; SRP271639: 1 model |
| Preeclampsia and pregnancy complications | HSPA8 | named by local BLAST | 2 | 2 | 2 | interesting | RNA | named gene | ≥96.5% (2 cross-study sequences, at most 1 mismatch) | ≥93.5% (2 cross-study sequences, at most 1 mismatch) | SRP267167 (Amsterdam UMC), SRP271730 (UCLA) | weights: positive 0, negative 2 | SRP267167: 1 model; SRP271730: 1 model |
| Preeclampsia and pregnancy complications | LINC00273 | named by local BLAST | 2 | 2 | 2 | most interesting | RNA | non-coding | ≥96.5% (2 cross-study sequences, at most 1 mismatch) | ≥93.5% (2 cross-study sequences, at most 1 mismatch) | PRJNA792450 (Stanford), SRP271730 (UCLA) | weights: positive 0, negative 2 | PRJNA792450: 1 model; SRP271730: 1 model |
| Preeclampsia and pregnancy complications | RPS18 | named by local BLAST | 2 | 2 | 2 | likely technical | RNA | blood cells | ≥96.5% (2 cross-study sequences, at most 1 mismatch) | ≥93.5% (2 cross-study sequences, at most 1 mismatch) | PRJNA792450 (Stanford), SRP267167 (Amsterdam UMC) | weights: positive 2, negative 0 | PRJNA792450: 1 model; SRP267167: 1 model |
| Preeclampsia and pregnancy complications | ENSG00000288663 | named by local BLAST | 2 | 2 | 2 | not annotated | RNA | unnamed | ≥96.5% (2 cross-study sequences, at most 1 mismatch) | ≥93.5% (2 cross-study sequences, at most 1 mismatch) | PRJNA792450 (Stanford), SRP267167 (Amsterdam UMC) | weights: positive 0, negative 2 | PRJNA792450: 1 model; SRP267167: 1 model |
| Preeclampsia and pregnancy complications | PIP4K2A | named by local BLAST | 2 | 2 | 2 | interesting | RNA | named gene | ≥96.5% (2 cross-study sequences, at most 1 mismatch) | ≥93.5% (2 cross-study sequences, at most 1 mismatch) | SRP267167 (Amsterdam UMC), SRP271730 (UCLA) | weights: positive 0, negative 2 | SRP267167: 1 model; SRP271730: 1 model |
| Preeclampsia and pregnancy complications | SKP1 | named by local BLAST | 2 | 2 | 2 | interesting | RNA | named gene | ≥96.5% (2 cross-study sequences, at most 1 mismatch) | ≥93.5% (2 cross-study sequences, at most 1 mismatch) | PRJNA792450 (Stanford), SRP267167 (Amsterdam UMC) | weights: positive 1, negative 1 | PRJNA792450: 1 model; SRP267167: 1 model |
| Preeclampsia and pregnancy complications | TSC22D1 | named by local BLAST | 2 | 2 | 2 | interesting | RNA | named gene | ≥96.5% (2 cross-study sequences, at most 1 mismatch) | ≥93.5% (2 cross-study sequences, at most 1 mismatch) | PRJNA792450 (Stanford), SRP271730 (UCLA) | weights: positive 0, negative 2 | PRJNA792450: 1 model; SRP271730: 1 model |
| Preeclampsia and pregnancy complications | MYH9 | named by local BLAST | 2 | 2 | 2 | interesting | RNA | see text | ≥96.5% (2 cross-study sequences, at most 1 mismatch) | ≥93.5% (2 cross-study sequences, at most 1 mismatch) | SRP267167 (Amsterdam UMC), SRP271730 (UCLA) | weights: positive 0, negative 2 | SRP267167: 1 model; SRP271730: 1 model |
| Liver cancer | intron of TERT | named by local BLAST | 2 | 2 | 2 | most interesting | DNA and RNA (1 DNA, 1 RNA studies) | named gene | ≥96.5% (6 cross-study sequences, at most 1 mismatch) | ≥93.5% (6 cross-study sequences, at most 1 mismatch) | SRP123031, SRP319399 (Tsinghua) | weights: positive 6, negative 0 | SRP123031: 1 model; SRP319399: 1 model |
| Liver cancer | ROCK1P1 | named by local BLAST | 2 | 2 | 2 | interesting | DNA | named gene | ≥96.5% (2 cross-study sequences, at most 1 mismatch) | ≥93.5% (2 cross-study sequences, at most 1 mismatch) | SRP074577 (Stanford), SRP690785 | weights: positive 1, negative 1 | SRP074577: 1 model; SRP690785: 1 model |

| Disease | Gene | How the gene was named | Studies | Different labs | Models | Interest | DNA or RNA | Reading | BLAST identity | BLAST coverage | Studies (site) | Direction | Models per study |
|---|---|---|---|---|---|---|---|---|---|---|---|---|---|
| Gastric cancer | ENSG00000278996 | named by local BLAST | 2 | 2 | 2 | not annotated | DNA | unnamed | ≥96.5% (2 cross-study sequences, at most 1 mismatch) | ≥93.5% (2 cross-study sequences, at most 1 mismatch) | SRP080977 (UChicago/Northwestern), SRP728981 | weights: positive 1, negative 1 | SRP080977: 1 model; SRP728981: 1 model |
| Gastric cancer | JPX | named by local BLAST | 2 | 2 | 2 | likely technical | DNA | named gene | ≥96.5% (2 cross-study sequences, at most 1 mismatch) | ≥93.5% (2 cross-study sequences, at most 1 mismatch) | SRP080977 (UChicago/Northwestern), SRP468146 | weights: positive 1, negative 1 | SRP080977: 1 model; SRP468146: 1 model |
| Gastric cancer | SOD2 | named by local BLAST | 2 | 2 | 2 | interesting | DNA | named gene | ≥96.5% (3 cross-study sequences, at most 1 mismatch) | ≥93.5% (3 cross-study sequences, at most 1 mismatch) | SRP468146, SRP728981 | weights: positive 1, negative 2 | SRP468146: 1 model; SRP728981: 1 model |
| Thyroid cancer | B3GALT1 | intron | 2 | 2 | 2 | interesting | DNA and RNA (1 DNA, 1 RNA studies) | see text | 94.7% to 100% (2 of 2 seq. BLASTed) | 33.9% to 97.4% (2 of 2 seq. BLASTed) | SRP080977 (UChicago/Northwestern), SRP413311 (Tsinghua) | weights: positive 1, negative 1 | SRP080977: 1 model; SRP413311: 1 model |
| Lung cancer | CCSER1 | intron | 2 | 2 | 2 | interesting | RNA | see text | 100% (2 of 2 seq. BLASTed) | 97.4% to 100% (2 of 2 seq. BLASTed) | SRP093349 (Amsterdam UMC), SRP319399 (Tsinghua) | weights: positive 0, negative 2 | SRP093349: 1 model; SRP319399: 1 model |
| Lung cancer | MYL9 | named by local BLAST | 2 | 2 | 2 | interesting | RNA | see text | 100% (1 of 3 seq. BLASTed; 2 cross-study sequences, at most 1 mismatch) | 100% (1 of 3 seq. BLASTed; 2 cross-study sequences, at most 1 mismatch) | SRP093349 (Amsterdam UMC), SRP404515 (Tsinghua) | weights: positive 3, negative 0 | SRP093349: 1 model; SRP404515: 1 model |
| Lung cancer | TLK1 | named by local BLAST | 2 | 2 | 2 | interesting | RNA | named gene | 100% (1 of 3 seq. BLASTed; 2 cross-study sequences, at most 1 mismatch) | 100% (1 of 3 seq. BLASTed; 2 cross-study sequences, at most 1 mismatch) | SRP093349 (Amsterdam UMC), SRP404515 (Tsinghua) | weights: positive 2, negative 1 | SRP093349: 1 model; SRP404515: 1 model |
| Lung cancer | TAGLN2 | named by local BLAST | 2 | 2 | 2 | likely technical | RNA | blood cells | ≥96.5% (2 cross-study sequences, at most 1 mismatch) | ≥93.5% (2 cross-study sequences, at most 1 mismatch) | SRP093349 (Amsterdam UMC), SRP404515 (Tsinghua) | weights: positive 1, negative 1 | SRP093349: 1 model; SRP404515: 1 model |
| Lung cancer | ITM2B | named by local BLAST | 2 | 2 | 2 | interesting | RNA | named gene | ≥96.5% (2 cross-study sequences, at most 1 mismatch) | ≥93.5% (2 cross-study sequences, at most 1 mismatch) | SRP093349 (Amsterdam UMC), SRP319399 (Tsinghua) | weights: positive 1, negative 1 | SRP093349: 1 model; SRP319399: 1 model |
| Lung cancer | H3C10 | named by local BLAST | 2 | 2 | 2 | likely technical | DNA and RNA (1 DNA, 1 RNA studies) | blood cells | ≥96.5% (2 cross-study sequences, at most 1 mismatch) | ≥93.5% (2 cross-study sequences, at most 1 mismatch) | SRP319399 (Tsinghua), SRP432064 | weights: positive 2, negative 0 | SRP319399: 1 model; SRP432064: 1 model |
| Lung cancer | MALAT1 | named by local BLAST | 2 | 2 | 2 | most interesting | RNA | named gene | ≥96.5% (2 cross-study sequences, at most 1 mismatch) | ≥93.5% (2 cross-study sequences, at most 1 mismatch) | SRP093349 (Amsterdam UMC), SRP319399 (Tsinghua) | weights: positive 0, negative 2 | SRP093349: 1 model; SRP319399: 1 model |
| Lung cancer | ZEB2 | named by local BLAST | 2 | 2 | 2 | interesting | DNA and RNA (1 DNA, 1 RNA studies) | named gene | ≥96.5% (2 cross-study sequences, at most 1 mismatch) | ≥93.5% (2 cross-study sequences, at most 1 mismatch) | SRP319399 (Tsinghua), SRP375150 (UChicago/Northwestern) | weights: positive 1, negative 1 | SRP319399: 1 model; SRP375150: 1 model |

| Disease | Gene | How the gene was named | Studies | Different labs | Models | Interest | DNA or RNA | Reading | BLAST identity | BLAST coverage | Studies (site) | Direction | Models per study |
|---|---|---|---|---|---|---|---|---|---|---|---|---|---|
| Lung cancer | EIF1 | named by local BLAST | 2 | 2 | 2 | interesting | RNA | named gene | ≥96.5% (2 cross-study sequences, at most 1 mismatch) | ≥93.5% (2 cross-study sequences, at most 1 mismatch) | SRP093349 (Amsterdam UMC), SRP319399 (Tsinghua) | weights: positive 0, negative 2 | SRP093349: 1 model; SRP319399: 1 model |
| Lung cancer | RPS18 | named by local BLAST | 2 | 2 | 2 | likely technical | RNA | blood cells | ≥96.5% (2 cross-study sequences, at most 1 mismatch) | ≥93.5% (2 cross-study sequences, at most 1 mismatch) | SRP093349 (Amsterdam UMC), SRP404515 (Tsinghua) | weights: positive 0, negative 2 | SRP093349: 1 model; SRP404515: 1 model |
| Lung cancer | FCN1 | named by local BLAST | 2 | 2 | 2 | interesting | DNA and RNA (1 DNA, 1 RNA studies) | named gene | ≥96.5% (2 cross-study sequences, at most 1 mismatch) | ≥93.5% (2 cross-study sequences, at most 1 mismatch) | SRP375150 (UChicago/Northwestern), SRP404515 (Tsinghua) | weights: positive 1, negative 1 | SRP375150: 1 model; SRP404515: 1 model |
| Lung cancer | ARPC1B | named by local BLAST | 2 | 2 | 2 | interesting | RNA | named gene | ≥96.5% (2 cross-study sequences, at most 1 mismatch) | ≥93.5% (2 cross-study sequences, at most 1 mismatch) | SRP093349 (Amsterdam UMC), SRP404515 (Tsinghua) | weights: positive 2, negative 0 | SRP093349: 1 model; SRP404515: 1 model |
| Lung cancer | FTL | named by local BLAST | 2 | 2 | 2 | likely technical | RNA | blood cells | ≥96.5% (3 cross-study sequences, at most 1 mismatch) | ≥93.5% (3 cross-study sequences, at most 1 mismatch) | SRP093349 (Amsterdam UMC), SRP404515 (Tsinghua) | weights: positive 3, negative 0 | SRP093349: 1 model; SRP404515: 1 model |
| Lung cancer | UBB | named by local BLAST | 2 | 2 | 2 | interesting | RNA | named gene | ≥96.5% (2 cross-study sequences, at most 1 mismatch) | ≥93.5% (2 cross-study sequences, at most 1 mismatch) | SRP093349 (Amsterdam UMC), SRP319399 (Tsinghua) | weights: positive 2, negative 0 | SRP093349: 1 model; SRP319399: 1 model |
| Several cancers pooled vs controls | TUBB1 | named by local BLAST | 2 | 1 | 9 | candidate, same lab only | RNA | see text | 97.4% to 100% (3 of 14 seq. BLASTed; 11 cross-study sequences, at most 1 mismatch) | 100% (3 of 14 seq. BLASTed; 11 cross-study sequences, at most 1 mismatch) | SRP343186 (Tsinghua), SRP404515 (Tsinghua) | weights: positive 10, negative 4 | SRP343186: 6 models; SRP404515: 3 models |
| Several cancers pooled vs controls | RPL13 | named by local BLAST | 2 | 1 | 7 | likely technical | RNA | blood cells | ≥96.5% (11 cross-study sequences, at most 1 mismatch) | ≥93.5% (11 cross-study sequences, at most 1 mismatch) | SRP343186 (Tsinghua), SRP404515 (Tsinghua) | weights: positive 1, negative 10 | SRP343186: 6 models; SRP404515: 1 model |
| Several cancers pooled vs controls | FTH1 | named by local BLAST | 2 | 1 | 7 | likely technical | RNA | blood cells | ≥96.5% (10 cross-study sequences, at most 1 mismatch) | ≥93.5% (10 cross-study sequences, at most 1 mismatch) | SRP343186 (Tsinghua), SRP404515 (Tsinghua) | weights: positive 4, negative 6 | SRP343186: 4 models; SRP404515: 3 models |
| Several cancers pooled vs controls | TAGLN2 | named by local BLAST | 2 | 1 | 6 | likely technical | RNA | blood cells | ≥96.5% (8 cross-study sequences, at most 1 mismatch) | ≥93.5% (8 cross-study sequences, at most 1 mismatch) | SRP343186 (Tsinghua), SRP404515 (Tsinghua) | weights: positive 4, negative 4 | SRP343186: 4 models; SRP404515: 2 models |
| Several cancers pooled vs controls | CAVIN2 | named by local BLAST | 2 | 1 | 5 | candidate, same lab only | RNA | see text | 100% (2 of 9 seq. BLASTed; 7 cross-study sequences, at most 1 mismatch) | 100% (2 of 9 seq. BLASTed; 7 cross-study sequences, at most 1 mismatch) | SRP343186 (Tsinghua), SRP404515 (Tsinghua) | weights: positive 5, negative 4 | SRP343186: 3 models; SRP404515: 2 models |

| Disease | Gene | How the gene was named | Studies | Different labs | Models | Interest | DNA or RNA | Reading | BLAST identity | BLAST coverage | Studies (site) | Direction | Models per study |
|---|---|---|---|---|---|---|---|---|---|---|---|---|---|
| Several cancers pooled vs controls | NRGN | named by local BLAST | 2 | 1 | 5 | likely technical | RNA | blood cells | 100% (6 of 20 seq. BLASTed; 14 cross-study sequences, at most 1 mismatch) | 61.3% to 100% (6 of 20 seq. BLASTed; 14 cross-study sequences, at most 1 mismatch) | SRP343186 (Tsinghua), SRP404515 (Tsinghua) | weights: positive 12, negative 8 | SRP343186: 1 model; SRP404515: 4 models |
| Several cancers pooled vs controls | SERF2 | named by local BLAST | 2 | 1 | 5 | candidate, same lab only | RNA | named gene | 100% (1 of 10 seq. BLASTed; 9 cross-study sequences, at most 1 mismatch) | 100% (1 of 10 seq. BLASTed; 9 cross-study sequences, at most 1 mismatch) | SRP343186 (Tsinghua), SRP404515 (Tsinghua) | weights: positive 7, negative 3 | SRP343186: 3 models; SRP404515: 2 models |
| Several cancers pooled vs controls | FLNA | named by local BLAST | 2 | 1 | 5 | candidate, same lab only | RNA | see text | $\geq$96.5% (6 cross-study sequences, at most 1 mismatch) | $\geq$93.5% (6 cross-study sequences, at most 1 mismatch) | SRP343186 (Tsinghua), SRP404515 (Tsinghua) | weights: positive 3, negative 3 | SRP343186: 3 models; SRP404515: 2 models |
| Several cancers pooled vs controls | ACTB | named by local BLAST | 2 | 1 | 5 | candidate, same lab only | RNA | see text | $\geq$96.5% (11 cross-study sequences, at most 1 mismatch) | $\geq$93.5% (11 cross-study sequences, at most 1 mismatch) | SRP343186 (Tsinghua), SRP404515 (Tsinghua) | weights: positive 9, negative 2 | SRP343186: 2 models; SRP404515: 3 models |
| Several cancers pooled vs controls | F13A1 | named by local BLAST | 2 | 1 | 5 | candidate, same lab only | RNA | see text | $\geq$96.5% (8 cross-study sequences, at most 1 mismatch) | $\geq$93.5% (8 cross-study sequences, at most 1 mismatch) | SRP343186 (Tsinghua), SRP404515 (Tsinghua) | weights: positive 5, negative 3 | SRP343186: 2 models; SRP404515: 3 models |
| Colorectal cancer | ACTB | named by local BLAST | 2 | 1 | 5 | candidate, same lab only | RNA | see text | 100% (1 of 12 seq. BLASTed; 11 cross-study sequences, at most 1 mismatch) | 100% (1 of 12 seq. BLASTed; 11 cross-study sequences, at most 1 mismatch) | SRP319399 (Tsinghua), SRP404515 (Tsinghua) | weights: positive 11, negative 1 | SRP319399: 1 model; SRP404515: 4 models |
| Multiple sclerosis | F13A1 | named by local BLAST | 2 | 1 | 5 | candidate, same lab only | RNA | see text | 97.4% to 100% (3 of 10 seq. BLASTed; 7 cross-study sequences, at most 1 mismatch) | 100% (3 of 10 seq. BLASTed; 7 cross-study sequences, at most 1 mismatch) | SRP093349 (Amsterdam UMC), SRP278818 (Amsterdam UMC) | weights: positive 4, negative 6 | SRP093349: 3 models; SRP278818: 2 models |
| Multiple sclerosis | B2M | named by local BLAST | 2 | 1 | 5 | likely technical | RNA | blood cells | $\geq$96.5% (10 cross-study sequences, at most 1 mismatch) | $\geq$93.5% (10 cross-study sequences, at most 1 mismatch) | SRP093349 (Amsterdam UMC), SRP278818 (Amsterdam UMC) | weights: positive 6, negative 4 | SRP093349: 2 models; SRP278818: 3 models |
| Lung cancer | PF4 | named by local BLAST | 2 | 1 | 5 | likely technical | RNA | blood cells | $\geq$96.5% (5 cross-study sequences, at most 1 mismatch) | $\geq$93.5% (5 cross-study sequences, at most 1 mismatch) | SRP319399 (Tsinghua), SRP404515 (Tsinghua) | weights: positive 3, negative 2 | SRP319399: 4 models; SRP404515: 1 model |
| Several cancers pooled vs controls | MYH9 | named by local BLAST | 2 | 1 | 4 | candidate, same lab only | RNA | see text | 100% (2 of 8 seq. BLASTed; 6 cross-study sequences, at most 1 mismatch) | 56.4% to 100% (2 of 8 seq. BLASTed; 6 cross-study sequences, at most 1 mismatch) | SRP319399 (Tsinghua), SRP404515 (Tsinghua) | weights: positive 8, negative 0 | SRP319399: 3 models; SRP404515: 1 model |
| Several cancers pooled vs controls | NAP1L1 | named by local BLAST | 2 | 1 | 4 | likely technical | RNA | blood cells | 100% (1 of 5 seq. BLASTed; 4 cross-study sequences, at most 1 mismatch) | 100% (1 of 5 seq. BLASTed; 4 cross-study sequences, at most 1 mismatch) | SRP319399 (Tsinghua), SRP343186 (Tsinghua) | weights: positive 4, negative 1 | SRP319399: 2 models; SRP343186: 2 models |

| Disease | Gene | How the gene was named | Studies | Different labs | Models | Interest | DNA or RNA | Reading | BLAST identity | BLAST coverage | Studies (site) | Direction | Models per study |
|---|---|---|---|---|---|---|---|---|---|---|---|---|---|
| Several cancers pooled vs controls | CLU | named by local BLAST | 2 | 1 | 4 | candidate, same lab only | RNA | see text | 100% (2 of 6 seq. BLASTed; 4 cross-study sequences, at most 1 mismatch) | 53.8% to 100% (2 of 6 seq. BLASTed; 4 cross-study sequences, at most 1 mismatch) | SRP343186 (Tsinghua), SRP404515 (Tsinghua) | weights: positive 4, negative 2 | SRP343186: 2 models; SRP404515: 2 models |
| Several cancers pooled vs controls | RPL3 | named by local BLAST | 2 | 1 | 4 | likely technical | RNA | blood cells | 100% (1 of 6 seq. BLASTed; 5 cross-study sequences, at most 1 mismatch) | 100% (1 of 6 seq. BLASTed; 5 cross-study sequences, at most 1 mismatch) | SRP343186 (Tsinghua), SRP404515 (Tsinghua) | weights: positive 1, negative 5 | SRP343186: 2 models; SRP404515: 2 models |
| Several cancers pooled vs controls | H2AC6 | named by local BLAST | 2 | 1 | 4 | candidate, same lab only | RNA | see text | 100% (1 of 5 seq. BLASTed; 4 cross-study sequences, at most 1 mismatch) | 100% (1 of 5 seq. BLASTed; 4 cross-study sequences, at most 1 mismatch) | SRP343186 (Tsinghua), SRP404515 (Tsinghua) | weights: positive 4, negative 1 | SRP343186: 2 models; SRP404515: 2 models |
| Several cancers pooled vs controls | RPLP0 | named by local BLAST | 2 | 1 | 4 | candidate, same lab only | RNA | named gene | ≥96.5% (5 cross-study sequences, at most 1 mismatch) | ≥93.5% (5 cross-study sequences, at most 1 mismatch) | SRP319399 (Tsinghua), SRP343186 (Tsinghua) | weights: positive 2, negative 3 | SRP319399: 1 model; SRP343186: 3 models |
| Several cancers pooled vs controls | ENSG00000236304 | named by local BLAST | 2 | 1 | 4 | not annotated | RNA | unnamed | ≥96.5% (4 cross-study sequences, at most 1 mismatch) | ≥93.5% (4 cross-study sequences, at most 1 mismatch) | SRP343186 (Tsinghua), SRP404515 (Tsinghua) | weights: positive 1, negative 3 | SRP343186: 3 models; SRP404515: 1 model |
| Several cancers pooled vs controls | RPS20 | named by local BLAST | 2 | 1 | 4 | likely technical | RNA | blood cells | ≥96.5% (4 cross-study sequences, at most 1 mismatch) | ≥93.5% (4 cross-study sequences, at most 1 mismatch) | SRP343186 (Tsinghua), SRP404515 (Tsinghua) | weights: positive 1, negative 3 | SRP343186: 2 models; SRP404515: 2 models |
| Several cancers pooled vs controls | SH3BGRL | named by local BLAST | 2 | 1 | 4 | candidate, same lab only | RNA | named gene | ≥96.5% (4 cross-study sequences, at most 1 mismatch) | ≥93.5% (4 cross-study sequences, at most 1 mismatch) | SRP319399 (Tsinghua), SRP404515 (Tsinghua) | weights: positive 2, negative 2 | SRP319399: 2 models; SRP404515: 2 models |
| Several cancers pooled vs controls | RPL26 | named by local BLAST | 2 | 1 | 4 | likely technical | RNA | blood cells | ≥96.5% (5 cross-study sequences, at most 1 mismatch) | ≥93.5% (5 cross-study sequences, at most 1 mismatch) | SRP343186 (Tsinghua), SRP404515 (Tsinghua) | weights: positive 3, negative 2 | SRP343186: 2 models; SRP404515: 2 models |
| Breast cancer | LINC00632 | named by local BLAST | 2 | 1 | 4 | likely technical | DNA | sex chromosome | ≥96.5% (4 cross-study sequences, at most 1 mismatch) | ≥93.5% (4 cross-study sequences, at most 1 mismatch) | PRJNA1296750 (Ho Chi Minh City), SRP420167 (Ho Chi Minh City) | weights: positive 1, negative 3 | PRJNA1296750: 2 models; SRP420167: 2 models |
| Colorectal cancer | FLNA | named by local BLAST | 2 | 1 | 4 | candidate, same lab only | RNA | see text | 100% (2 of 6 seq. BLASTed; 4 cross-study sequences, at most 1 mismatch) | 100% (2 of 6 seq. BLASTed; 4 cross-study sequences, at most 1 mismatch) | SRP319399 (Tsinghua), SRP404515 (Tsinghua) | weights: positive 6, negative 0 | SRP319399: 1 model; SRP404515: 3 models |
| Colorectal cancer | PTMA | named by local BLAST | 2 | 1 | 4 | candidate, same lab only | RNA | see text | 100% (2 of 8 seq. BLASTed; 6 cross-study sequences, at most 1 mismatch) | 88.7% to 100% (2 of 8 seq. BLASTed; 6 cross-study sequences, at most 1 mismatch) | SRP319399 (Tsinghua), SRP404515 (Tsinghua) | weights: positive 1, negative 7 | SRP319399: 3 models; SRP404515: 1 model |

| Disease | Gene | How the gene was named | Studies | Different labs | Models | Interest | DNA or RNA | Reading | BLAST identity | BLAST coverage | Studies (site) | Direction | Models per study |
|---|---|---|---|---|---|---|---|---|---|---|---|---|---|
| Colorectal cancer | NPIPB13 | named by local BLAST | 2 | 1 | 4 | candidate, same lab only | DNA | named gene | $\geq$96.5% (6 cross-study sequences, at most 1 mismatch) | $\geq$93.5% (6 cross-study sequences, at most 1 mismatch) | SRP433251 (UChicago/Northwestern), SRP566788 (UChicago/Northwestern) | weights: positive 5, negative 1 | SRP433251: 2 models; SRP566788: 2 models |
| Multiple sclerosis | ITM2B | named by local BLAST | 2 | 1 | 4 | candidate, same lab only | RNA | named gene | 100% (2 of 6 seq. BLASTed; 4 cross-study sequences, at most 1 mismatch) | 100% (2 of 6 seq. BLASTed; 4 cross-study sequences, at most 1 mismatch) | SRP093349 (Amsterdam UMC), SRP278818 (Amsterdam UMC) | weights: positive 1, negative 5 | SRP093349: 3 models; SRP278818: 1 model |
| Multiple sclerosis | ACTG1 | named by local BLAST | 2 | 1 | 4 | likely technical | RNA | blood cells | 100% (1 of 5 seq. BLASTed; 4 cross-study sequences, at most 1 mismatch) | 100% (1 of 5 seq. BLASTed; 4 cross-study sequences, at most 1 mismatch) | SRP093349 (Amsterdam UMC), SRP278818 (Amsterdam UMC) | weights: positive 2, negative 3 | SRP093349: 1 model; SRP278818: 3 models |
| Multiple sclerosis | ACTB | named by local BLAST | 2 | 1 | 4 | candidate, same lab only | RNA | see text | 97.4% to 100% (3 of 10 seq. BLASTed; 7 cross-study sequences, at most 1 mismatch) | 100% (3 of 10 seq. BLASTed; 7 cross-study sequences, at most 1 mismatch) | SRP093349 (Amsterdam UMC), SRP278818 (Amsterdam UMC) | weights: positive 2, negative 8 | SRP093349: 3 models; SRP278818: 1 model |
| Multiple sclerosis | ARF1 | named by local BLAST | 2 | 1 | 4 | candidate, same lab only | RNA | named gene | 100% (1 of 5 seq. BLASTed; 4 cross-study sequences, at most 1 mismatch) | 100% (1 of 5 seq. BLASTed; 4 cross-study sequences, at most 1 mismatch) | SRP093349 (Amsterdam UMC), SRP278818 (Amsterdam UMC) | weights: positive 2, negative 3 | SRP093349: 2 models; SRP278818: 2 models |
| Multiple sclerosis | FTH1 | named by local BLAST | 2 | 1 | 4 | likely technical | RNA | blood cells | 100% (1 of 4 seq. BLASTed; 3 cross-study sequences, at most 1 mismatch) | 100% (1 of 4 seq. BLASTed; 3 cross-study sequences, at most 1 mismatch) | SRP093349 (Amsterdam UMC), SRP278818 (Amsterdam UMC) | weights: positive 1, negative 3 | SRP093349: 2 models; SRP278818: 2 models |
| Multiple sclerosis | TMSB4X | named by local BLAST | 2 | 1 | 4 | likely technical | RNA | blood cells | $\geq$96.5% (4 cross-study sequences, at most 1 mismatch) | $\geq$93.5% (4 cross-study sequences, at most 1 mismatch) | SRP093349 (Amsterdam UMC), SRP278818 (Amsterdam UMC) | weights: positive 1, negative 3 | SRP093349: 3 models; SRP278818: 1 model |
| Multiple sclerosis | ENSG00000225840 | named by local BLAST | 2 | 1 | 4 | not annotated | RNA | unnamed | $\geq$96.5% (4 cross-study sequences, at most 1 mismatch) | $\geq$93.5% (4 cross-study sequences, at most 1 mismatch) | SRP093349 (Amsterdam UMC), SRP278818 (Amsterdam UMC) | weights: positive 1, negative 3 | SRP093349: 2 models; SRP278818: 2 models |
| Lung cancer | RPL36A | named by local BLAST | 2 | 1 | 4 | likely technical | RNA | blood cells | $\geq$96.5% (5 cross-study sequences, at most 1 mismatch) | $\geq$93.5% (5 cross-study sequences, at most 1 mismatch) | SRP319399 (Tsinghua), SRP404515 (Tsinghua) | weights: positive 4, negative 1 | SRP319399: 1 model; SRP404515: 3 models |
| Several cancers pooled vs controls | GP9 | named by local BLAST | 2 | 1 | 3 | likely technical | RNA | blood cells | 100% (1 of 4 seq. BLASTed; 3 cross-study sequences, at most 1 mismatch) | 100% (1 of 4 seq. BLASTed; 3 cross-study sequences, at most 1 mismatch) | SRP319399 (Tsinghua), SRP343186 (Tsinghua) | weights: positive 2, negative 2 | SRP319399: 1 model; SRP343186: 2 models |

| Disease | Gene | How the gene was named | Studies | Different labs | Models | Interest | DNA or RNA | Reading | BLAST identity | BLAST coverage | Studies (site) | Direction | Models per study |
|---|---|---|---|---|---|---|---|---|---|---|---|---|---|
| Several cancers pooled vs controls | DLGAP4-AS1 | exon | 2 | 1 | 3 | candidate, same lab only | RNA | see text | 100% (3 of 3 seq. BLASTed) | 100% (3 of 3 seq. BLASTed) | SRP319399 (Tsinghua), SRP343186 (Tsinghua) | weights: positive 1, negative 2 | SRP319399: 1 model; SRP343186: 2 models |
| Several cancers pooled vs controls | TRAPPC1 | named by local BLAST | 2 | 1 | 3 | candidate, same lab only | RNA | named gene | 100% (1 of 4 seq. BLASTed; 3 cross-study sequences, at most 1 mismatch) | 100% (1 of 4 seq. BLASTed; 3 cross-study sequences, at most 1 mismatch) | SRP343186 (Tsinghua), SRP404515 (Tsinghua) | weights: positive 4, negative 0 | SRP343186: 2 models; SRP404515: 1 model |
| Several cancers pooled vs controls | SH3BGRL2 | named by local BLAST | 2 | 1 | 3 | candidate, same lab only | RNA | see text | 100% (2 of 5 seq. BLASTed; 3 cross-study sequences, at most 1 mismatch) | 69.2% to 100% (2 of 5 seq. BLASTed; 3 cross-study sequences, at most 1 mismatch) | SRP343186 (Tsinghua), SRP404515 (Tsinghua) | weights: positive 2, negative 3 | SRP343186: 2 models; SRP404515: 1 model |
| Several cancers pooled vs controls | RPS18 | named by local BLAST | 2 | 1 | 3 | likely technical | RNA | blood cells | ≥96.5% (7 cross-study sequences, at most 1 mismatch) | ≥93.5% (7 cross-study sequences, at most 1 mismatch) | SRP319399 (Tsinghua), SRP404515 (Tsinghua) | weights: positive 0, negative 7 | SRP319399: 1 model; SRP404515: 2 models |
| Several cancers pooled vs controls | RMRP | named by local BLAST | 2 | 1 | 3 | candidate, same lab only | RNA | named gene | ≥96.5% (3 cross-study sequences, at most 1 mismatch) | ≥93.5% (3 cross-study sequences, at most 1 mismatch) | SRP319399 (Tsinghua), SRP343186 (Tsinghua) | weights: positive 2, negative 1 | SRP319399: 2 models; SRP343186: 1 model |
| Several cancers pooled vs controls | TSC22D1 | named by local BLAST | 2 | 1 | 3 | candidate, same lab only | RNA | named gene | ≥96.5% (4 cross-study sequences, at most 1 mismatch) | ≥93.5% (4 cross-study sequences, at most 1 mismatch) | SRP343186 (Tsinghua), SRP404515 (Tsinghua) | weights: positive 4, negative 0 | SRP343186: 2 models; SRP404515: 1 model |
| Several cancers pooled vs controls | RPL37A | named by local BLAST | 2 | 1 | 3 | likely technical | RNA | blood cells | ≥96.5% (4 cross-study sequences, at most 1 mismatch) | ≥93.5% (4 cross-study sequences, at most 1 mismatch) | SRP343186 (Tsinghua), SRP404515 (Tsinghua) | weights: positive 1, negative 3 | SRP343186: 1 model; SRP404515: 2 models |
| Several cancers pooled vs controls | ACTG1 | named by local BLAST | 2 | 1 | 3 | likely technical | RNA | blood cells | ≥96.5% (4 cross-study sequences, at most 1 mismatch) | ≥93.5% (4 cross-study sequences, at most 1 mismatch) | SRP343186 (Tsinghua), SRP404515 (Tsinghua) | weights: positive 1, negative 3 | SRP343186: 1 model; SRP404515: 2 models |
| Several cancers pooled vs controls | ITM2B | named by local BLAST | 2 | 1 | 3 | candidate, same lab only | RNA | named gene | ≥96.5% (5 cross-study sequences, at most 1 mismatch) | ≥93.5% (5 cross-study sequences, at most 1 mismatch) | SRP343186 (Tsinghua), SRP404515 (Tsinghua) | weights: positive 4, negative 1 | SRP343186: 2 models; SRP404515: 1 model |
| Several cancers pooled vs controls | OAZ1 | named by local BLAST | 2 | 1 | 3 | likely technical | RNA | blood cells | ≥96.5% (3 cross-study sequences, at most 1 mismatch) | ≥93.5% (3 cross-study sequences, at most 1 mismatch) | SRP343186 (Tsinghua), SRP404515 (Tsinghua) | weights: positive 2, negative 1 | SRP343186: 2 models; SRP404515: 1 model |
| Several cancers pooled vs controls | HLA-E | named by local BLAST | 2 | 1 | 3 | likely technical | RNA | person-to-person | ≥96.5% (4 cross-study sequences, at most 1 mismatch) | ≥93.5% (4 cross-study sequences, at most 1 mismatch) | SRP319399 (Tsinghua), SRP404515 (Tsinghua) | weights: positive 3, negative 1 | SRP319399: 1 model; SRP404515: 2 models |
| Several cancers pooled vs controls | MYL12A | named by local BLAST | 2 | 1 | 3 | candidate, same lab only | RNA | named gene | ≥96.5% (3 cross-study sequences, at most 1 mismatch) | ≥93.5% (3 cross-study sequences, at most 1 mismatch) | SRP343186 (Tsinghua), SRP404515 (Tsinghua) | weights: positive 2, negative 1 | SRP343186: 2 models; SRP404515: 1 model |

| Disease | Gene | How the gene was named | Studies | Different labs | Models | Interest | DNA or RNA | Reading | BLAST identity | BLAST coverage | Studies (site) | Direction | Models per study |
|---|---|---|---|---|---|---|---|---|---|---|---|---|---|
| Several cancers pooled vs controls | ITGB1 | named by local BLAST | 2 | 1 | 3 | candidate, same lab only | RNA | named gene | ≥96.5% (3 cross-study sequences, at most 1 mismatch) | ≥93.5% (3 cross-study sequences, at most 1 mismatch) | SRP343186 (Tsinghua), SRP404515 (Tsinghua) | weights: positive 2, negative 1 | SRP343186: 1 model; SRP404515: 2 models |
| Breast cancer | LRP1B | intron | 2 | 1 | 3 | candidate, same lab only | DNA | see text | 92.7% to 97.4% (3 of 3 seq. BLASTed) | 88.7% to 100% (3 of 3 seq. BLASTed) | PRJNA1296750 (Ho Chi Minh City), SRP420167 (Ho Chi Minh City) | weights: positive 3, negative 0 | PRJNA1296750: 2 models; SRP420167: 1 model |
| Colorectal cancer | NPIPB12 | named by local BLAST | 2 | 1 | 3 | candidate, same lab only | DNA | named gene | ≥96.5% (4 cross-study sequences, at most 1 mismatch) | ≥93.5% (4 cross-study sequences, at most 1 mismatch) | SRP080977 (UChicago/Northwestern), SRP433251 (UChicago/Northwestern) | weights: positive 1, negative 3 | SRP080977: 1 model; SRP433251: 2 models |
| Colorectal cancer | DHRSX | named by local BLAST | 2 | 1 | 3 | likely technical | DNA | sex chromosome | ≥96.5% (3 cross-study sequences, at most 1 mismatch) | ≥93.5% (3 cross-study sequences, at most 1 mismatch) | SRP433251 (UChicago/Northwestern), SRP566788 (UChicago/Northwestern) | weights: positive 2, negative 1 | SRP433251: 1 model; SRP566788: 2 models |
| Preeclampsia and pregnancy complications | RPL18A | named by local BLAST | 2 | 1 | 3 | likely technical | DNA and RNA (1 DNA, 1 RNA studies) | blood cells | ≥96.5% (3 cross-study sequences, at most 1 mismatch) | ≥93.5% (3 cross-study sequences, at most 1 mismatch) | SRP271639 (UCLA), SRP271730 (UCLA) | weights: positive 1, negative 2 | SRP271639: 1 model; SRP271730: 2 models |
| Liver cancer | CLU | named by local BLAST | 2 | 1 | 3 | candidate, same lab only | RNA | see text | ≥96.5% (3 cross-study sequences, at most 1 mismatch) | ≥93.5% (3 cross-study sequences, at most 1 mismatch) | SRP239389 (Tsinghua), SRP319399 (Tsinghua) | weights: positive 1, negative 2 | SRP239389: 1 model; SRP319399: 2 models |
| Multiple sclerosis | RSU1 | named by local BLAST | 2 | 1 | 3 | candidate, same lab only | RNA | see text | 100% (2 of 7 seq. BLASTed; 5 cross-study sequences, at most 1 mismatch) | 100% (2 of 7 seq. BLASTed; 5 cross-study sequences, at most 1 mismatch) | SRP093349 (Amsterdam UMC), SRP278818 (Amsterdam UMC) | weights: positive 4, negative 3 | SRP093349: 1 model; SRP278818: 2 models |
| Multiple sclerosis | RPL13A | named by local BLAST | 2 | 1 | 3 | likely technical | RNA | blood cells | 100% (1 of 3 seq. BLASTed; 2 cross-study sequences, at most 1 mismatch) | 100% (1 of 3 seq. BLASTed; 2 cross-study sequences, at most 1 mismatch) | SRP093349 (Amsterdam UMC), SRP278818 (Amsterdam UMC) | weights: positive 0, negative 3 | SRP093349: 1 model; SRP278818: 2 models |
| Multiple sclerosis | MYH9 | named by local BLAST | 2 | 1 | 3 | candidate, same lab only | RNA | see text | 100% (1 of 4 seq. BLASTed; 3 cross-study sequences, at most 1 mismatch) | 100% (1 of 4 seq. BLASTed; 3 cross-study sequences, at most 1 mismatch) | SRP093349 (Amsterdam UMC), SRP278818 (Amsterdam UMC) | weights: positive 2, negative 2 | SRP093349: 2 models; SRP278818: 1 model |
| Multiple sclerosis | OST4 | named by local BLAST | 2 | 1 | 3 | likely technical | RNA | blood cells | ≥96.5% (3 cross-study sequences, at most 1 mismatch) | ≥93.5% (3 cross-study sequences, at most 1 mismatch) | SRP093349 (Amsterdam UMC), SRP278818 (Amsterdam UMC) | weights: positive 3, negative 0 | SRP093349: 1 model; SRP278818: 2 models |
| Multiple sclerosis | CALM1 | named by local BLAST | 2 | 1 | 3 | candidate, same lab only | RNA | named gene | ≥96.5% (5 cross-study sequences, at most 1 mismatch) | ≥93.5% (5 cross-study sequences, at most 1 mismatch) | SRP093349 (Amsterdam UMC), SRP278818 (Amsterdam UMC) | weights: positive 2, negative 3 | SRP093349: 2 models; SRP278818: 1 model |

| Disease | Gene | How the gene was named | Studies | Different labs | Models | Interest | DNA or RNA | Reading | BLAST identity | BLAST coverage | Studies (site) | Direction | Models per study |
|---|---|---|---|---|---|---|---|---|---|---|---|---|---|
| Multiple sclerosis | MMD | named by local BLAST | 2 | 1 | 3 | candidate, same lab only | RNA | named gene | ≥96.5% (3 cross-study sequences, at most 1 mismatch) | ≥93.5% (3 cross-study sequences, at most 1 mismatch) | SRP093349 (Amsterdam UMC), SRP278818 (Amsterdam UMC) | weights: positive 1, negative 2 | SRP093349: 2 models; SRP278818: 1 model |
| Multiple sclerosis | GNAS | named by local BLAST | 2 | 1 | 3 | candidate, same lab only | RNA | see text | ≥96.5% (3 cross-study sequences, at most 1 mismatch) | ≥93.5% (3 cross-study sequences, at most 1 mismatch) | SRP093349 (Amsterdam UMC), SRP278818 (Amsterdam UMC) | weights: positive 1, negative 2 | SRP093349: 2 models; SRP278818: 1 model |
| Multiple sclerosis | PPBP | named by local BLAST | 2 | 1 | 3 | likely technical | RNA | blood cells | ≥96.5% (3 cross-study sequences, at most 1 mismatch) | ≥93.5% (3 cross-study sequences, at most 1 mismatch) | SRP093349 (Amsterdam UMC), SRP278818 (Amsterdam UMC) | weights: positive 0, negative 3 | SRP093349: 2 models; SRP278818: 1 model |
| Multiple sclerosis | H4C3 | named by local BLAST | 2 | 1 | 3 | likely technical | RNA | blood cells | ≥96.5% (3 cross-study sequences, at most 1 mismatch) | ≥93.5% (3 cross-study sequences, at most 1 mismatch) | SRP093349 (Amsterdam UMC), SRP278818 (Amsterdam UMC) | weights: positive 0, negative 3 | SRP093349: 1 model; SRP278818: 2 models |
| Lung cancer | OST4 | exon | 2 | 1 | 3 | likely technical | RNA | blood cells | 100% (2 of 3 seq. BLASTed; 1 cross-study sequences, at most 1 mismatch) | 100% (2 of 3 seq. BLASTed; 1 cross-study sequences, at most 1 mismatch) | SRP319399 (Tsinghua), SRP404515 (Tsinghua) | weights: positive 2, negative 1 | SRP319399: 2 models; SRP404515: 1 model |
| Lung cancer | NRGN | named by local BLAST | 2 | 1 | 3 | likely technical | RNA | blood cells | 100% (2 of 6 seq. BLASTed; 4 cross-study sequences, at most 1 mismatch) | 87.2% to 100% (2 of 6 seq. BLASTed; 4 cross-study sequences, at most 1 mismatch) | SRP319399 (Tsinghua), SRP404515 (Tsinghua) | weights: positive 3, negative 3 | SRP319399: 1 model; SRP404515: 2 models |
| Lung cancer | RAP1B | named by local BLAST | 2 | 1 | 3 | candidate, same lab only | RNA | named gene | ≥96.5% (3 cross-study sequences, at most 1 mismatch) | ≥93.5% (3 cross-study sequences, at most 1 mismatch) | SRP319399 (Tsinghua), SRP404515 (Tsinghua) | weights: positive 1, negative 2 | SRP319399: 2 models; SRP404515: 1 model |
| Lung cancer | RPL28 | named by local BLAST | 2 | 1 | 3 | likely technical | RNA | blood cells | ≥96.5% (4 cross-study sequences, at most 1 mismatch) | ≥93.5% (4 cross-study sequences, at most 1 mismatch) | SRP319399 (Tsinghua), SRP404515 (Tsinghua) | weights: positive 1, negative 3 | SRP319399: 2 models; SRP404515: 1 model |
| Lung cancer | TPT1 | named by local BLAST | 2 | 1 | 3 | likely technical | RNA | blood cells | ≥96.5% (3 cross-study sequences, at most 1 mismatch) | ≥93.5% (3 cross-study sequences, at most 1 mismatch) | SRP319399 (Tsinghua), SRP404515 (Tsinghua) | weights: positive 2, negative 1 | SRP319399: 2 models; SRP404515: 1 model |
| Several cancers pooled vs controls | GSE1 | exon | 2 | 1 | 2 | candidate, same lab only | RNA | named gene | 100% (1 of 2 seq. BLASTed; 1 cross-study sequences, at most 1 mismatch) | 90.3% (1 of 2 seq. BLASTed; 1 cross-study sequences, at most 1 mismatch) | SRP343186 (Tsinghua), SRP404515 (Tsinghua) | weights: positive 1, negative 1 | SRP343186: 1 model; SRP404515: 1 model |
| Several cancers pooled vs controls | GP1BB | named by local BLAST | 2 | 1 | 2 | likely technical | RNA | blood cells | 98.4% (2 of 5 seq. BLASTed; 3 cross-study sequences, at most 1 mismatch) | 100% (2 of 5 seq. BLASTed; 3 cross-study sequences, at most 1 mismatch) | SRP343186 (Tsinghua), SRP404515 (Tsinghua) | weights: positive 1, negative 4 | SRP343186: 1 model; SRP404515: 1 model |

| Disease | Gene | How the gene was named | Studies | Different labs | Models | Interest | DNA or RNA | Reading | BLAST identity | BLAST coverage | Studies (site) | Direction | Models per study |
|---|---|---|---|---|---|---|---|---|---|---|---|---|---|
| Several cancers pooled vs controls | RGS18 | named by local BLAST | 2 | 1 | 2 | likely technical | RNA | blood cells | 100% (1 of 3 seq. BLASTed; 2 cross-study sequences, at most 1 mismatch) | 100% (1 of 3 seq. BLASTed; 2 cross-study sequences, at most 1 mismatch) | SRP319399 (Tsinghua), SRP343186 (Tsinghua) | weights: positive 1, negative 2 | SRP319399: 1 model; SRP343186: 1 model |
| Several cancers pooled vs controls | RNY3 | exon | 2 | 1 | 2 | likely technical | RNA | small RNA | 100% (1 of 2 seq. BLASTed; 1 cross-study sequences, at most 1 mismatch) | 69.4% (1 of 2 seq. BLASTed; 1 cross-study sequences, at most 1 mismatch) | SRP319399 (Tsinghua), SRP343186 (Tsinghua) | weights: positive 0, negative 2 | SRP319399: 1 model; SRP343186: 1 model |
| Several cancers pooled vs controls | LIMS1 | exon | 2 | 1 | 2 | likely technical | RNA | blood cells | 100% (2 of 3 seq. BLASTed; 1 cross-study sequences, at most 1 mismatch) | 100% (2 of 3 seq. BLASTed; 1 cross-study sequences, at most 1 mismatch) | SRP343186 (Tsinghua), SRP404515 (Tsinghua) | weights: positive 2, negative 1 | SRP343186: 1 model; SRP404515: 1 model |
| Several cancers pooled vs controls | YWHAZ | exon | 2 | 1 | 2 | candidate, same lab only | RNA | named gene | 100% (1 of 2 seq. BLASTed; 1 cross-study sequences, at most 1 mismatch) | 100% (1 of 2 seq. BLASTed; 1 cross-study sequences, at most 1 mismatch) | SRP319399 (Tsinghua), SRP404515 (Tsinghua) | weights: positive 0, negative 2 | SRP319399: 1 model; SRP404515: 1 model |
| Several cancers pooled vs controls | MCU | named by local BLAST | 2 | 1 | 2 | candidate, same lab only | RNA | named gene | ≥96.5% (3 cross-study sequences, at most 1 mismatch) | ≥93.5% (3 cross-study sequences, at most 1 mismatch) | SRP319399 (Tsinghua), SRP343186 (Tsinghua) | weights: positive 0, negative 3 | SRP319399: 1 model; SRP343186: 1 model |
| Several cancers pooled vs controls | DDX11L16 | named by local BLAST | 2 | 1 | 2 | candidate, same lab only | RNA | named gene | ≥96.5% (3 cross-study sequences, at most 1 mismatch) | ≥93.5% (3 cross-study sequences, at most 1 mismatch) | SRP343186 (Tsinghua), SRP404515 (Tsinghua) | weights: positive 1, negative 2 | SRP343186: 1 model; SRP404515: 1 model |
| Several cancers pooled vs controls | EEF1A1 | named by local BLAST | 2 | 1 | 2 | likely technical | RNA | blood cells | ≥96.5% (2 cross-study sequences, at most 1 mismatch) | ≥93.5% (2 cross-study sequences, at most 1 mismatch) | SRP343186 (Tsinghua), SRP404515 (Tsinghua) | weights: positive 2, negative 0 | SRP343186: 1 model; SRP404515: 1 model |
| Several cancers pooled vs controls | VCL | named by local BLAST | 2 | 1 | 2 | candidate, same lab only | RNA | named gene | ≥96.5% (3 cross-study sequences, at most 1 mismatch) | ≥93.5% (3 cross-study sequences, at most 1 mismatch) | SRP343186 (Tsinghua), SRP404515 (Tsinghua) | weights: positive 3, negative 0 | SRP343186: 1 model; SRP404515: 1 model |
| Several cancers pooled vs controls | CD226 | named by local BLAST | 2 | 1 | 2 | candidate, same lab only | RNA | named gene | ≥96.5% (2 cross-study sequences, at most 1 mismatch) | ≥93.5% (2 cross-study sequences, at most 1 mismatch) | SRP343186 (Tsinghua), SRP404515 (Tsinghua) | weights: positive 1, negative 1 | SRP343186: 1 model; SRP404515: 1 model |
| Several cancers pooled vs controls | RPL28 | named by local BLAST | 2 | 1 | 2 | likely technical | RNA | blood cells | ≥96.5% (4 cross-study sequences, at most 1 mismatch) | ≥93.5% (4 cross-study sequences, at most 1 mismatch) | SRP343186 (Tsinghua), SRP404515 (Tsinghua) | weights: positive 1, negative 3 | SRP343186: 1 model; SRP404515: 1 model |
| Several cancers pooled vs controls | OST4 | named by local BLAST | 2 | 1 | 2 | likely technical | RNA | blood cells | ≥96.5% (2 cross-study sequences, at most 1 mismatch) | ≥93.5% (2 cross-study sequences, at most 1 mismatch) | SRP343186 (Tsinghua), SRP404515 (Tsinghua) | weights: positive 1, negative 1 | SRP343186: 1 model; SRP404515: 1 model |

| Disease | Gene | How the gene was named | Studies | Different labs | Models | Interest | DNA or RNA | Reading | BLAST identity | BLAST coverage | Studies (site) | Direction | Models per study |
|---|---|---|---|---|---|---|---|---|---|---|---|---|---|
| Several cancers pooled vs controls | RPS16 | named by local BLAST | 2 | 1 | 2 | likely technical | RNA | blood cells | ≥96.5% (3 cross-study sequences, at most 1 mismatch) | ≥93.5% (3 cross-study sequences, at most 1 mismatch) | SRP343186 (Tsinghua), SRP404515 (Tsinghua) | weights: positive 0, negative 3 | SRP343186: 1 model; SRP404515: 1 model |
| Colorectal cancer | VRK2 | intron | 2 | 1 | 2 | candidate, same lab only | DNA | see text | 100% (2 of 2 seq. BLASTed) | 100% (2 of 2 seq. BLASTed) | SRP080977 (UChicago/Northwestern), SRP433251 (UChicago/Northwestern) | weights: positive 1, negative 1 | SRP080977: 1 model; SRP433251: 1 model |
| Colorectal cancer | RNU1-1 | exon | 2 | 1 | 2 | candidate, same lab only | RNA | see text | 100% (2 of 2 seq. BLASTed) | 92.3% to 100% (2 of 2 seq. BLASTed) | SRP319399 (Tsinghua), SRP404515 (Tsinghua) | weights: positive 1, negative 1 | SRP319399: 1 model; SRP404515: 1 model |
| Colorectal cancer | RNU1-2 | exon | 2 | 1 | 2 | candidate, same lab only | RNA | see text | 100% (2 of 2 seq. BLASTed) | 92.3% to 100% (2 of 2 seq. BLASTed) | SRP319399 (Tsinghua), SRP404515 (Tsinghua) | weights: positive 1, negative 1 | SRP319399: 1 model; SRP404515: 1 model |
| Colorectal cancer | RNU1-3 | exon | 2 | 1 | 2 | candidate, same lab only | RNA | see text | 100% (2 of 2 seq. BLASTed) | 92.3% to 100% (2 of 2 seq. BLASTed) | SRP319399 (Tsinghua), SRP404515 (Tsinghua) | weights: positive 1, negative 1 | SRP319399: 1 model; SRP404515: 1 model |
| Colorectal cancer | RPL3 | named by local BLAST | 2 | 1 | 2 | likely technical | RNA | blood cells | 100% (1 of 6 seq. BLASTed; 5 cross-study sequences, at most 1 mismatch) | 100% (1 of 6 seq. BLASTed; 5 cross-study sequences, at most 1 mismatch) | SRP319399 (Tsinghua), SRP404515 (Tsinghua) | weights: positive 0, negative 6 | SRP319399: 1 model; SRP404515: 1 model |
| Colorectal cancer | CCL5 | exon | 2 | 1 | 2 | likely technical | RNA | blood cells | 100% (1 of 2 seq. BLASTed; 1 cross-study sequences, at most 1 mismatch) | 90.3% (1 of 2 seq. BLASTed; 1 cross-study sequences, at most 1 mismatch) | SRP319399 (Tsinghua), SRP404515 (Tsinghua) | weights: positive 1, negative 1 | SRP319399: 1 model; SRP404515: 1 model |
| Colorectal cancer | ATP5F1E | named by local BLAST | 2 | 1 | 2 | candidate, same lab only | RNA | named gene | ≥96.5% (2 cross-study sequences, at most 1 mismatch) | ≥93.5% (2 cross-study sequences, at most 1 mismatch) | SRP319399 (Tsinghua), SRP404515 (Tsinghua) | weights: positive 1, negative 1 | SRP319399: 1 model; SRP404515: 1 model |
| Colorectal cancer | LINC01002 | named by local BLAST | 2 | 1 | 2 | candidate, same lab only | DNA | non-coding | ≥96.5% (2 cross-study sequences, at most 1 mismatch) | ≥93.5% (2 cross-study sequences, at most 1 mismatch) | SRP433251 (UChicago/Northwestern), SRP566788 (UChicago/Northwestern) | weights: positive 2, negative 0 | SRP433251: 1 model; SRP566788: 1 model |
| Liver cancer | TAGLN2 | named by local BLAST | 2 | 1 | 2 | likely technical | RNA | blood cells | ≥96.5% (2 cross-study sequences, at most 1 mismatch) | ≥93.5% (2 cross-study sequences, at most 1 mismatch) | SRP239389 (Tsinghua), SRP319399 (Tsinghua) | weights: positive 2, negative 0 | SRP239389: 1 model; SRP319399: 1 model |
| Liver cancer | NCOA4 | named by local BLAST | 2 | 1 | 2 | likely technical | RNA | blood cells | ≥96.5% (2 cross-study sequences, at most 1 mismatch) | ≥93.5% (2 cross-study sequences, at most 1 mismatch) | SRP239389 (Tsinghua), SRP319399 (Tsinghua) | weights: positive 1, negative 1 | SRP239389: 1 model; SRP319399: 1 model |
| Liver cancer | PRKAR2B | named by local BLAST | 2 | 1 | 2 | candidate, same lab only | RNA | named gene | ≥96.5% (2 cross-study sequences, at most 1 mismatch) | ≥93.5% (2 cross-study sequences, at most 1 mismatch) | SRP239389 (Tsinghua), SRP319399 (Tsinghua) | weights: positive 0, negative 2 | SRP239389: 1 model; SRP319399: 1 model |

| Disease | Gene | How the gene was named | Studies | Different labs | Models | Interest | DNA or RNA | Reading | BLAST identity | BLAST coverage | Studies (site) | Direction | Models per study |
|---|---|---|---|---|---|---|---|---|---|---|---|---|---|
| Multiple sclerosis | HLA-E | named by local BLAST | 2 | 1 | 2 | likely technical | RNA | person-to-person | 100% (1 of 3 seq. BLASTed; 2 cross-study sequences, at most 1 mismatch) | 100% (1 of 3 seq. BLASTed; 2 cross-study sequences, at most 1 mismatch) | SRP093349 (Amsterdam UMC), SRP278818 (Amsterdam UMC) | weights: positive 0, negative 3 | SRP093349: 1 model; SRP278818: 1 model |
| Multiple sclerosis | CCDC30 | intron | 2 | 1 | 2 | candidate, same lab only | RNA | see text | 100% (2 of 2 seq. BLASTed) | 100% (2 of 2 seq. BLASTed) | SRP093349 (Amsterdam UMC), SRP278818 (Amsterdam UMC) | weights: positive 0, negative 2 | SRP093349: 1 model; SRP278818: 1 model |
| Multiple sclerosis | HBB | named by local BLAST | 2 | 1 | 2 | likely technical | RNA | blood cells | 100% (1 of 4 seq. BLASTed; 3 cross-study sequences, at most 1 mismatch) | 100% (1 of 4 seq. BLASTed; 3 cross-study sequences, at most 1 mismatch) | SRP093349 (Amsterdam UMC), SRP278818 (Amsterdam UMC) | weights: positive 3, negative 1 | SRP093349: 1 model; SRP278818: 1 model |
| Multiple sclerosis | EEF1A1 | named by local BLAST | 2 | 1 | 2 | likely technical | RNA | blood cells | $\geq$96.5% (2 cross-study sequences, at most 1 mismatch) | $\geq$93.5% (2 cross-study sequences, at most 1 mismatch) | SRP093349 (Amsterdam UMC), SRP278818 (Amsterdam UMC) | weights: positive 2, negative 0 | SRP093349: 1 model; SRP278818: 1 model |
| Multiple sclerosis | FOS | named by local BLAST | 2 | 1 | 2 | candidate, same lab only | RNA | named gene | $\geq$96.5% (2 cross-study sequences, at most 1 mismatch) | $\geq$93.5% (2 cross-study sequences, at most 1 mismatch) | SRP093349 (Amsterdam UMC), SRP278818 (Amsterdam UMC) | weights: positive 1, negative 1 | SRP093349: 1 model; SRP278818: 1 model |
| Multiple sclerosis | MYL12A | named by local BLAST | 2 | 1 | 2 | candidate, same lab only | RNA | named gene | $\geq$96.5% (2 cross-study sequences, at most 1 mismatch) | $\geq$93.5% (2 cross-study sequences, at most 1 mismatch) | SRP093349 (Amsterdam UMC), SRP278818 (Amsterdam UMC) | weights: positive 1, negative 1 | SRP093349: 1 model; SRP278818: 1 model |
| Multiple sclerosis | ARPC1B | named by local BLAST | 2 | 1 | 2 | candidate, same lab only | RNA | named gene | $\geq$96.5% (2 cross-study sequences, at most 1 mismatch) | $\geq$93.5% (2 cross-study sequences, at most 1 mismatch) | SRP093349 (Amsterdam UMC), SRP278818 (Amsterdam UMC) | weights: positive 0, negative 2 | SRP093349: 1 model; SRP278818: 1 model |
| Multiple sclerosis | NCOA4 | named by local BLAST | 2 | 1 | 2 | likely technical | RNA | blood cells | $\geq$96.5% (2 cross-study sequences, at most 1 mismatch) | $\geq$93.5% (2 cross-study sequences, at most 1 mismatch) | SRP093349 (Amsterdam UMC), SRP278818 (Amsterdam UMC) | weights: positive 2, negative 0 | SRP093349: 1 model; SRP278818: 1 model |
| Lung cancer | AGBL5 | named by local BLAST | 2 | 1 | 2 | candidate, same lab only | RNA | named gene | 100% (1 of 3 seq. BLASTed; 2 cross-study sequences, at most 1 mismatch) | 100% (1 of 3 seq. BLASTed; 2 cross-study sequences, at most 1 mismatch) | SRP319399 (Tsinghua), SRP404515 (Tsinghua) | weights: positive 3, negative 0 | SRP319399: 1 model; SRP404515: 1 model |
| Lung cancer | GNG11 | named by local BLAST | 2 | 1 | 2 | likely technical | RNA | blood cells | 100% (1 of 3 seq. BLASTed; 2 cross-study sequences, at most 1 mismatch) | 100% (1 of 3 seq. BLASTed; 2 cross-study sequences, at most 1 mismatch) | SRP319399 (Tsinghua), SRP404515 (Tsinghua) | weights: positive 3, negative 0 | SRP319399: 1 model; SRP404515: 1 model |
| Lung cancer | PGRMC1 | exon | 2 | 1 | 2 | candidate, same lab only | RNA | named gene | $\geq$96.5% (1 cross-study sequences, at most 1 mismatch; 1 placed by aligner, no BLAST) | $\geq$93.5% (1 cross-study sequences, at most 1 mismatch; 1 placed by aligner, no BLAST) | SRP404515 (Tsinghua), SRP536390 (Tsinghua) | higher in cases 0, higher in controls 1; weights: positive 1, negative 0 | SRP404515: 1 model; SRP536390: 1 model |

| Disease | Gene | How the gene was named | Studies | Different labs | Models | Interest | DNA or RNA | Reading | BLAST identity | BLAST coverage | Studies (site) | Direction | Models per study |
|---|---|---|---|---|---|---|---|---|---|---|---|---|---|
| Lung cancer | RPL37A | named by local BLAST | 2 | 1 | 2 | likely technical | RNA | blood cells | $\geq$96.5% (5 cross-study sequences, at most 1 mismatch) | $\geq$93.5% (5 cross-study sequences, at most 1 mismatch) | SRP319399 (Tsinghua), SRP404515 (Tsinghua) | weights: positive 0, negative 5 | SRP319399: 1 model; SRP404515: 1 model |
| Lung cancer | CALM3 | named by local BLAST | 2 | 1 | 2 | candidate, same lab only | RNA | named gene | $\geq$96.5% (2 cross-study sequences, at most 1 mismatch) | $\geq$93.5% (2 cross-study sequences, at most 1 mismatch) | SRP319399 (Tsinghua), SRP404515 (Tsinghua) | weights: positive 1, negative 1 | SRP319399: 1 model; SRP404515: 1 model |
| Lung cancer | RMRP | named by local BLAST | 2 | 1 | 2 | candidate, same lab only | RNA | named gene | $\geq$96.5% (2 cross-study sequences, at most 1 mismatch) | $\geq$93.5% (2 cross-study sequences, at most 1 mismatch) | SRP319399 (Tsinghua), SRP404515 (Tsinghua) | weights: positive 0, negative 2 | SRP319399: 1 model; SRP404515: 1 model |
